# Capabilities and limitations of methods for clonal and phylogenetic inference from single-cell DNA sequencing data

**DOI:** 10.64898/2026.11.30.770329

**Authors:** Weiman Yuan, Keyi Tang, Liting Zhang, Xian Mallory, Xin Maizie Zhou

## Abstract

Single-cell DNA sequencing (scDNA-seq) enables the identification of tumor subclones and reconstruction of their evolutionary relationships. However, sequencing protocols differ in their ability to capture single-nucleotide variants (SNVs) and copy-number alterations (CNAs), while amplification errors, allelic dropout, and incomplete coverage complicate clonal and phylogenetic inference. Computational methods address these challenges using different genomic signals, error models, and evolutionary assumptions. Here, we benchmark nine scDNA-seq methods across three analytical tasks: cell clustering, genotype recovery, and phylogenetic reconstruction. We simulate clonal histories containing SNVs and CNAs under two data settings reflecting sequencing conditions suited to SNV calling and CNA inference, varying dataset size, genotype error rates, missingness, copy-number noise, and clonal complexity. BnpC and SBMClone achieved high clustering accuracy across many SNV-focused conditions, whereas COMPASS showed a relative advantage in cell clustering under extreme SNV missingness in the CNA-focused setting. High genotype accuracy did not necessarily coincide with accurate clustering, and sensitivity and specificity revealed distinct patterns of genotype recovery errors. Similarly, accurate recovery of ancestral mutation relationships did not guarantee accurate reconstruction of direct parent–child relationships. Computational requirements and run completion also varied substantially among methods. We further evaluated the methods using single-cell SNV profiles from two metastatic colorectal cancer patients and six childhood acute lymphoblastic leukemia patients. The reconstructed trees recovered several previously reported evolutionary relationships but differed in mutation ordering and branching structure. Together, these comparisons characterize the capabilities and limitations of individual methods and provide practical guidance for method selection based on data characteristics, analytical objectives, and computational requirements.

## Introduction

Identifying tumor subclones and reconstructing their ancestral relationships help explain how tumors develop and progress [1, 2]. Clustering groups genetically similar cells, while phylogenetic inference reconstructs their relationships through shared ancestry [3]. These analyses can identify early alterations for further investigation and distinguish subclones associated with different treatment responses, informing research on early detection and treatment resistance [4, 5, 6]. Bulk sequencing measures DNA pooled from many cells, so the genotypes of individual subclones and the co-occurrence of mutations within cells must be inferred indirectly [3]. Single-cell DNA sequencing (scDNA-seq) instead profiles individual cells for studying this heterogeneity [7, 8]. Subclones can differ in single-nucleotide variants (SNVs), copy-number alterations (CNAs), or both [9, 10]. Copy-number changes can also affect SNV observations by altering the fraction of reads supporting a variant or removing the mutated allele from descendant lineages [11, 12].

The choice of sequencing protocol determines which signals can be recovered reliably and which errors downstream methods need to handle. Calling SNVs requires sufficient read depth at individual loci, whereas inferring CNAs from read depth requires sufficiently uniform coverage across genomic intervals to distinguish copy-number changes from amplification bias. A dataset can have adequate depth at selected SNV sites while having uneven coverage across the genome. Conversely, shallow whole-genome sequencing can support CNA inference by pooling reads across genomic intervals, even when individual loci have too few reads for reliable SNV calling [13, 14]. Whole-genome amplification methods meet these requirements to different extents. Multiple displacement amplification (MDA) achieves broad genomic coverage with low error rates and is therefore favorable for SNV detection, but its uneven amplification across the genome limits its use for copy-number inference. In contrast, degenerate oligonucleotide-primed PCR (DOP-PCR) yields more uniform coverage at low sequencing depth and is better suited to copy-number inference [7, 15]. Targeted single-cell sequencing offers an alternative by amplifying selected loci, which allows SNVs and copy-number changes to be measured in the same cells, although the analysis is restricted to the regions covered by the panel [16, 11].

Observed genotypes can contain incorrect calls and missing entries. Allelic dropout can prevent one allele at a heterozygous site from being amplified or detected, potentially producing a false-negative mutation call when the mutated allele drops out. Amplification and sequencing errors can produce false-positive calls, while insufficient coverage can leave genotypes uncalled. Doublets combine signals from two cells in a single observation [7, 17, 18]. Computational methods need to account for these errors and missing values when inferring cell assignments, genotypes, and evolutionary relationships. Technical dropout must also be distinguished from biological mutation loss caused by deletion of the mutated allele [19, 11].

These technical constraints shape how methods infer subclones and their evolutionary relationships. When only SNV genotypes are available, BnpC, SCClone, and SCG use probabilistic models to infer cell assignments and clonal genotypes from noisy or incomplete mutation profiles [20, 17, 21]. They use mutation patterns shared across cells to estimate clonal structure while accounting for errors in individual observations. BnpC uses a nonparametric prior to infer an unknown number of clones, whereas SCClone selects among candidate clone numbers using an inter-cluster variance criterion [20, 17]. SBMClone addresses extremely sparse mutation data by representing observed mutations as links between cells and mutation sites and inferring groups through stochastic block modeling [22]. These approaches therefore use different assumptions about clonal structure and the information available in each cell’s mutation profile.

Phylogenetic methods additionally model how mutations are inherited along a tree. A common simplification is the infinite-sites assumption (ISA), under which each site mutates at most once and mutations are never lost. SCITE adopts this assumption and infers mutation trees from SNV profiles while accounting for errors in the observed data [23]. However, single-cell data have revealed violations of this assumption in several tumors, most often through the loss of previously acquired mutations [12]. SiFit and SiCloneFit therefore use finite-sites models that allow recurrent mutations and reversals of genotype states while also accounting for errors in the observed data [19, 18]. SiCloneFit additionally infers cell assignments and clonal genotypes jointly with the phylogeny and includes a model for doublets [18]. These models represent changes at individual sites without explicitly reconstructing the copy-number events that may underlie them. When copy-number information is available, SCsnvcna uses a tree inferred from CNA-profiled cells as a backbone and places SNVs and separately profiled SNV cells on that tree while estimating their underlying genotypes [14]. COMPASS is designed for targeted single-cell amplicon sequencing and jointly infers SNVs and CNAs from allelic read counts and regional read depth, with explicit models for sequencing errors, allelic dropout, and doublets [11]. Both methods assume that each SNV is acquired only once but allow it to be lost in descendant lineages through copy-number loss or, in COMPASS, copy-neutral loss of heterozygosity [14, 11]. Mutation loss is therefore tied to copy-number events supported by the data, whereas finite-sites models permit loss without requiring such evidence.

The outputs of these methods include cell assignments, inferred genotypes, and phylogenetic relationships, requiring separate measures of clustering, genotype recovery, and evolutionary inference. Khan et al. compared SNV-based methods on cell clustering and genotype inference across varying error rates, missingness, and clonal complexity [24]. Their benchmark included SCITE but did not assess the accuracy of its reconstructed tree or include methods that use CNA information. Studies introducing COMPASS and SCsnvcna have also compared methods using SNV and CNA data [11, 14]. We extend these evaluations across the three tasks and across data settings that differ in the genomic signals available to each method. This comparison is relevant in tumors with CNAs, where copy-number changes can distinguish subclones and affect the SNV observations used to recover them [25, 26, 11].

Here, we benchmark scDNA-seq methods on genotype imputation, cell clustering, and phylogenetic reconstruction. We generate simulated clonal histories containing SNVs and CNAs along tree branches, providing known genotypes, cell assignments, and evolutionary relationships for evaluation [27]. We construct two simulation settings reflecting data suited to SNV calling and data suited to CNA inference. Within these settings, we vary false-positive rates, false-negative rates, missingness, copy-number noise, and the numbers of cells, clones, SNVs, and CNAs to assess performance as observation quality and clonal complexity change.

We further evaluate the methods on eight real tumor datasets, including two metastatic colorectal cancer cases (CRC1 and CRC2) [28] and six childhood acute lymphoblastic leukemia (ALL) cases (Pat1–Pat6) [16]. Together, the simulated and real-data analyses characterize the capabilities and limitations of individual methods across sequencing conditions and analytical tasks, providing practical guidance for method selection.

## Results

### Overview of benchmark results

We evaluated scDNA-seq methods across cell clustering, genotype recovery, and phylogenetic reconstruction in SNV-focused and CNA-focused simulations (Fig. 1). These three tasks provide progressively more detailed information about tumor evolution: cell clustering identifies distinct cell populations, genotype imputation characterizes their mutational profiles, and phylogenetic reconstruction places these mutations in an evolutionary context. Although these tasks address different biological questions, they are often closely connected within individual methods. For example, SCG and SCITE jointly infer cell assignments and genotypes, while others further incorporate phylogenetic relationships into the inference process. Evaluating these tasks separately allows us to examine whether performance in one task is accompanied by comparable performance in another. We therefore present the results in this order, examining how synthetic sequencing conditions affect each level of inference. We then consider task-specific accuracy alongside computational requirements to guide method selection, followed by comparisons of inferred clonal populations and evolutionary relationships in eight real tumor datasets.

**Figure 1:**
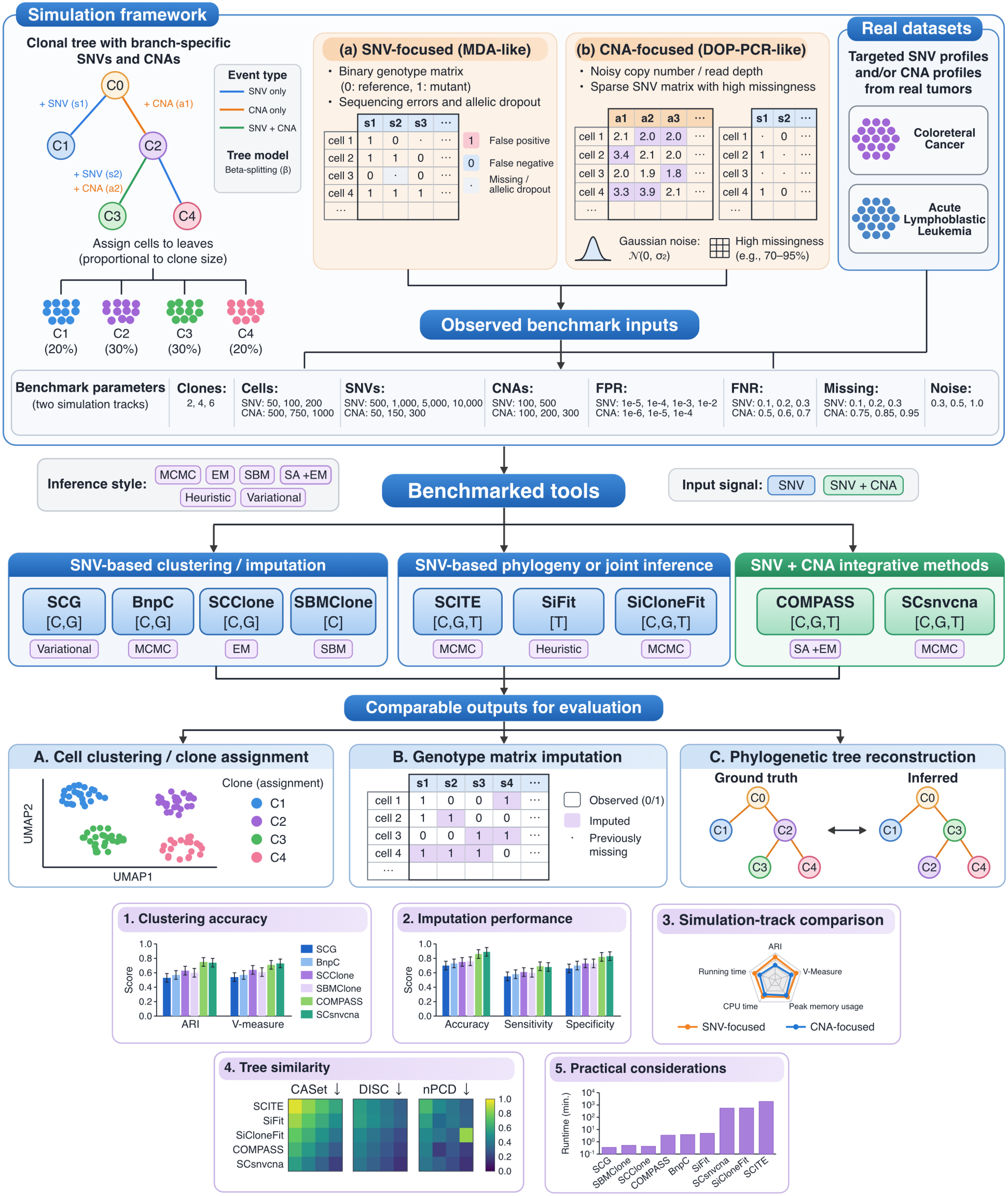
Overview of the benchmarking framework. Simulated clonal histories containing SNVs and CNAs were used to generate two data settings: SNV-focused and CNA-focused. Simulation parameters were varied across dataset size, clonal complexity, genotype error rates, missingness, and copy-number noise. Single-cell SNV profiles from eight real tumor datasets were additionally analyzed. Nine methods were evaluated according to their supported inference tasks. C, G, and T denote cell clustering, genotype recovery, and phylogenetic reconstruction, respectively. MCMC, Markov chain Monte Carlo; EM, expectation–maximization; SBM, stochastic block model; SA, simulated annealing. The schematic evaluation panels are illustrative and do not represent experimental results.

#### Cell clustering performance depends on sequencing conditions

Several methods recovered cell clusters accurately in the SNV-focused simulations (Fig. 2). BnpC and SBMClone achieved ARI values close to one across many of the tested conditions, while SCClone and SCsnvcna also performed well in most settings where results were available. The differences between these methods became more apparent as the number of SNVs increased. SBMClone maintained ARI values close to one at 1,000, 5,000, and 10,000 SNVs, whereas BnpC and SCClone showed lower scores in some of the larger-SNV settings (Fig. 2b). SCG and COMPASS showed greater variation across the tested parameters. SCITE and SiCloneFit generally had lower ARI values, although, as discussed below, their clustering results differed when evaluated using other metrics.

**Figure 2:**
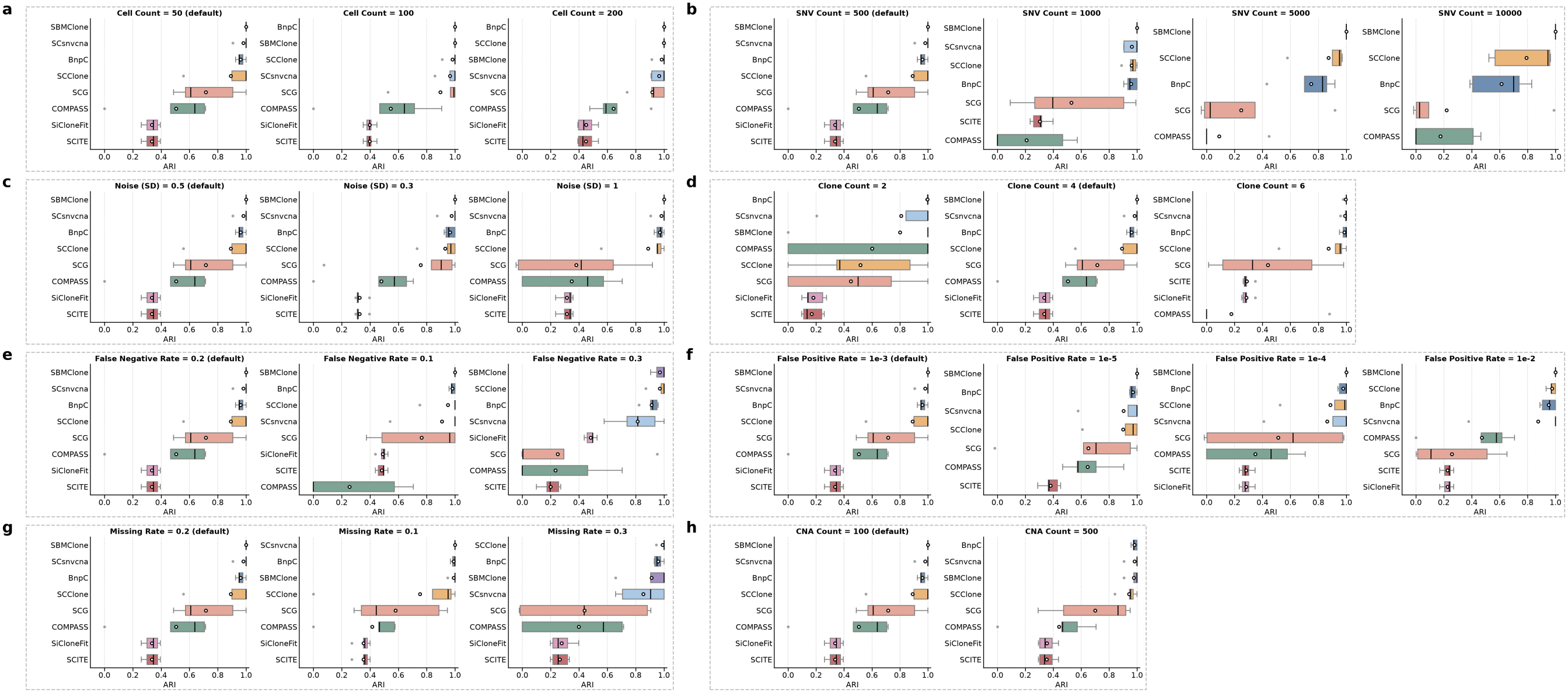
SNV-focused simulation benchmark: ARI. Panels a–h show cell count, SNV count, noise standard deviation, clone count, false-negative rate, false-positive rate, missing rate and CNA count, with settings indicated above each subplot. Boxes summarize 5 replicates per condition (IQR box, median line, mean as white dot, whiskers to 1.5×IQR, outliers as grey points); methods are ranked top-to-bottom by mean, best to worst.

V-measure broadly followed the trends observed with ARI, particularly for BnpC, SBMClone, and SCClone (Supplementary Fig. S2). However, the two metrics gave different assessments of some methods. SiCloneFit, for example, achieved V-measure values close to one in several conditions despite relatively low ARI scores. Since ARI measures agreement in pairwise cell assignments, whereas V-measure combines homogeneity and completeness, differences between the two scores motivated a closer examination of how cells were grouped.

Separating homogeneity and completeness revealed two contrasting patterns in the SNV-focused parameter sweeps (Supplementary Fig. S4). SCITE generally achieved high homogeneity but lower completeness, indicating a tendency to split ground truth populations into multiple inferred clusters. COMPASS often exhibited the opposite pattern, with high completeness but lower homogeneity, suggesting that cells from the same ground truth population tended to remain together, while cells from different populations were sometimes grouped into the same cluster. SCG showed greater variability in both metrics across parameter settings. In comparison, BnpC and SBMClone maintained values close to one for both metrics across many settings, indicating that they largely avoided both population fragmentation and mixing.

The methods that performed well in the SNV-focused simulations did not always retain their advantage in the CNA-focused setting (Supplementary Figs. S1 and S3). COMPASS achieved comparatively high ARI and V-measure values across several parameter sweeps, particularly in settings with more CNAs. SiCloneFit and SCClone also recovered cell clusters relatively well in some conditions, whereas BnpC and SCsnvcna had ARI values close to zero in many of the displayed comparisons. Across methods, ARI and V-measure values were generally lower in the CNA-focused simulations than in the SNV-focused simulations, suggesting that accurate cluster recovery was more challenging under the CNA-focused simulation conditions.

Increasing the number of SNVs from 50 to 300 was accompanied by higher ARI and V-measure for SCClone, SBMClone, and SCG (Supplementary Figs. S1b and S3b). At 300 SNVs, SCClone and SBMClone achieved ARI values comparable to or higher than those of COMPASS. COMPASS, in turn, showed higher clustering scores at 200 and 300 CNAs than at 100 CNAs (Supplementary Figs. S1h and S3h). The response to clonal complexity also differed between methods. SCClone recovered cell clusters relatively well in the two-clone setting, but its scores were lower in the four- and six-clone settings. COMPASS maintained comparatively higher scores in the latter two conditions.

Missingness produced one of the clearest changes in relative clustering performance. At missing rates of 0.75 and 0.85, BnpC, SBMClone, and SCClone achieved relatively high ARI and V-measure values. Their scores declined at a missing rate of 0.95, at which COMPASS had the highest displayed clustering scores (Supplementary Figs. S1g and S3g). These results suggest that methods relying on SNV observations alone become less effective under extreme missingness, while methods incorporating additional genomic information, such as COMPASS, may retain a relative advantage. The decomposition of V-measure further revealed changes in clustering error profiles in the CNA-focused simulations (Supplementary Fig. S5). SCITE generally exhibited higher homogeneity than completeness, whereas SCsnvcna showed low values in both metrics across most conditions. Unlike in the SNV-focused simulations, COMPASS generally achieved higher homogeneity than completeness. Increasing missingness from 0.75 to 0.95 was accompanied by reductions in both homogeneity and completeness for BnpC, SBMClone, and SCClone.

Overall, clustering performance and error profiles varied across methods and sequencing conditions. BnpC, SBMClone, and SCClone recovered clonal populations accurately across many SNV-focused conditions, but their performance declined under extreme missingness in the CNA-focused simulations. SCITE tended to split ground truth populations in the SNV-focused setting, whereas COMPASS more frequently grouped cells from different populations together. These error profiles changed in the CNA-focused simulations, where both homogeneity and completeness were generally lower. SCG exhibited considerable variation across parameter settings, while SCsnvcna showed substantially lower clustering scores in the CNA-focused setting. COMPASS maintained a relative advantage across many CNA-focused conditions, particularly in settings with more CNAs or extreme missingness.

#### Genotype recovery accuracy and error profiles vary across sequencing conditions

The clustering results raise a related question: do methods that accurately recover cell populations also recover their mutation profiles? In the SNV-focused simulations, BnpC and SCClone generally achieved high genotype accuracy, consistent with their relatively good clustering performance (Figs. 2 and 3). SCITE and SiCloneFit, however, achieved genotype accuracy close to one in several conditions despite their relatively low ARI values. SCsnvcna also achieved high genotype accuracy across many settings, whereas SCG and COMPASS generally showed lower accuracy. Thus, differences in clustering performance were not always accompanied by differences of the same magnitude in genotype recovery.

**Figure 3:**
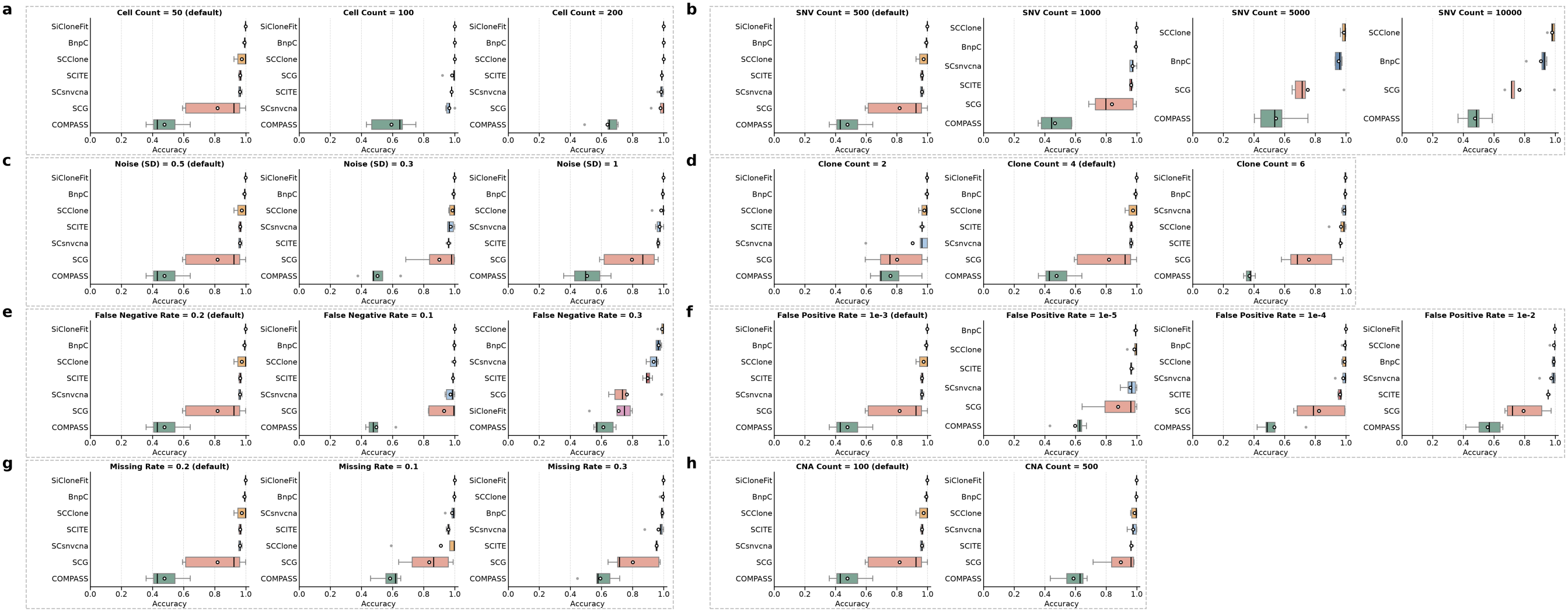
SNV-focused simulation benchmark: Accuracy. Panels a–h show cell count, SNV count, noise standard deviation, clone count, false-negative rate, false-positive rate, missing rate, and CNA count, with settings indicated above each subplot.

Sensitivity and specificity revealed different patterns of genotype recovery errors among methods in the SNV-focused simulations (Supplementary Figs. S7 and S9). BnpC, SCClone, and SiCloneFit generally achieved high values in both metrics across many conditions. SCITE maintained specificity close to one but showed comparatively lower sensitivity. In contrast, COMPASS consistently achieved sensitivity close to one but showed considerably lower specificity across the parameter sweeps, indicating that its lower genotype accuracy was largely associated with false-positive calls rather than missed mutations. SCG exhibited a similar but less pronounced imbalance between sensitivity and specificity.

Genotype accuracy responded differently to changes in dataset size, clonal complexity, and sequencing errors across methods. Increasing the number of cells from 50 to 200 improved genotype accuracy for SCG, accompanied by a substantial increase in specificity (Fig. 3a and Supplementary Fig. S9a). COMPASS showed lower genotype accuracy as the number of clones increased from two to six, despite maintaining sensitivity close to one, while SCsnvcna exhibited greater variability in specificity in the two-clone setting (Fig. 3d and Supplementary Figs. S7d and S9d). Increasing the false-negative rate from 0.1 to 0.3 reduced genotype accuracy and sensitivity for both SCITE and SiCloneFit, with SiCloneFit also showing a reduction in specificity (Fig. 3e and Supplementary Figs. S7e and S9e). At 5,000 and 10,000 SNVs, SCClone maintained high values across all three metrics, whereas BnpC showed reduced and more variable sensitivity at 10,000 SNVs. COMPASS maintained high sensitivity but exhibited specificity close to zero at both SNV counts, while SCG showed lower accuracy and specificity than SCClone and BnpC (Fig. 3b and Supplementary Figs. S7b and S9b).

Most methods achieved lower genotype accuracy in the CNA-focused simulations than in the SNV-focused simulations, whereas COMPASS showed higher accuracy across many of the tested conditions. SiCloneFit achieved comparatively high accuracy and sensitivity in many settings where results were available, while SCG, SCITE, and SCClone showed greater variation in their relative performance. BnpC and SCsnvcna frequently ranked among the methods with lower genotype accuracy, accompanied by low sensitivity despite relatively high specificity. COMPASS exhibited a different error profile from that observed in the SNV-focused simulations, with generally higher specificity but lower sensitivity (Supplementary Figs. S6, S8, and S10).

The effects of individual simulation parameters on genotype recovery also differed among methods in the CNA-focused setting. As the false-negative rate increased from 0.5 to 0.7, SCsnvcna showed reductions in genotype accuracy and sensitivity while maintaining relatively high specificity. SiCloneFit, despite its comparatively high accuracy across many conditions, showed considerably lower accuracy and specificity at false-positive rates of 10^−6^ and 10^−5^ (Supplementary Figs. S6, S8, and S10, panels e and f). Clonal complexity was also associated with different patterns of genotype recovery. SCITE showed higher accuracy and sensitivity as the number of clones increased from two to six, whereas SCClone showed a non-monotonic response. SCG achieved sensitivity close to one but specificity close to zero in the two-clone setting, with higher specificity in the four- and six-clone settings (Supplementary Figs. S6d, S8d, and S10d).

Missingness was associated with changes in both genotype recovery and cell clustering. In the CNA-focused simulations, SCClone and BnpC achieved high clustering scores and genotype accuracy at missing rates of 0.75 and 0.85. At a missing rate of 0.95, both methods showed reductions in clustering scores, genotype accuracy, and sensitivity while maintaining relatively high specificity. COMPASS showed a smaller reduction in sensitivity and achieved the highest clustering scores at the highest missing rate. SCsnvcna, however, showed low sensitivity even at lower missing rates, in contrast to the improved recovery observed for BnpC and SCClone (Supplementary Figs. S1g, S3g, S6g, S8g, and S10g).

Overall, genotype recovery accuracy, error profiles, and robustness to parameter changes differed among methods and between the two simulation tracks. BnpC and SCClone achieved consistently high accuracy across many SNV-focused conditions but showed greater variation in accuracy and sensitivity in the CNA-focused simulations, particularly under extreme missingness. SCITE generally maintained high specificity across both tracks, whereas SCsnvcna showed substantially lower accuracy and sensitivity in the CNA-focused setting. SiCloneFit achieved relatively high accuracy across many conditions in both tracks but exhibited reduced performance under particular false-negative and false-positive rate settings. SCG showed considerable variation in accuracy and specificity with dataset size and clonal complexity. COMPASS exhibited contrasting performance between the two tracks, with generally higher accuracy and specificity but lower sensitivity in the CNA-focused simulations. Together, these results characterize the conditions under which individual methods recover mutation profiles accurately and the types of errors associated with reduced accuracy. We next examined whether the methods could accurately reconstruct the evolutionary relationships among mutations.

#### Phylogenetic reconstruction reveals differences between local and global evolutionary relationships

Having examined the recovery of cell clusters and genotype profiles, we next evaluated the reconstruction of evolutionary relationships among mutations. In the SNV-focused simulations, SCsnvcna generally achieved moderate CASet distances, while SCITE also performed well across several conditions. Both methods achieved relatively low DISC distances in many settings. SiCloneFit and SiFit showed greater variation across parameter settings and replicates, whereas COMPASS generally exhibited higher distances under both metrics (Fig. 4 and Supplementary Figs. S11, S13, and S18).

**Figure 4:**
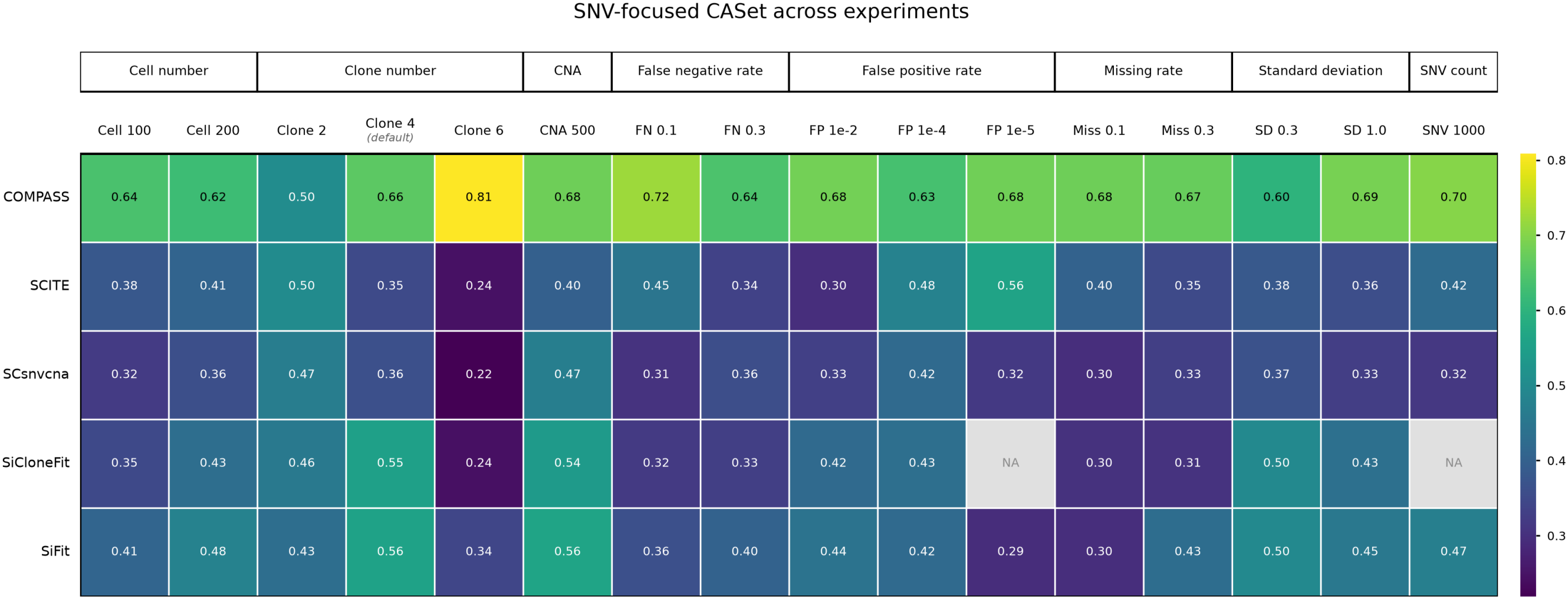
SNV-focused tree-comparison summary (CASet). Each cell shows the mean CASet value over replicates for one method and simulation setting, grouped by the parameter. Grey cells indicate no reported value; The 5,000- and 10,000-SNV settings are omitted because CASet values were unavailable for these conditions.

The recovery of ancestral mutation relationships responded differently to changes in simulation parameters. As the number of clones increased from two to six, the mean CASet and DISC distance of COMPASS increased. In contrast, the CASet distances of SCITE and SCsnvcna decreased. Their DISC distances also decreased, although to a lesser extent. Increasing the missing rate from 0.1 to 0.3 was accompanied by higher CASet and DISC distances for SiFit, whereas SiCloneFit maintained relatively low distances under both conditions. SCITE showed lower CASet and DISC distances at a false-positive rate of 10^−2^ than at 10^−5^ (Fig. 4 and Supplementary Fig. S18).

CASet describes how well shared ancestral mutations are recovered, whereas DISC examines mutations inherited by one lineage but not another. The distinction between these metrics was noticeable in the SNV-focused simulations. For example, in the two-clone setting, SCsnvcna had a lower mean CASet distance than COMPASS (0.47 versus 0.50), whereas COMPASS had a lower mean DISC distance (0.38 versus 0.46; Fig. 4 and Supplementary Fig. S18). Thus, methods that recover shared ancestry more accurately may not perform equally well in recovering distinct ancestral mutation sets. Considering both metrics provides a more complete assessment of ancestral mutation relationships.

We then examined local topology using nPCD, which compares direct parent–child mutation relationships rather than complete ancestral histories. The results showed a different separation among methods (Supplementary Fig. S15). SiCloneFit had low nPCD distances across several SNV-focused conditions, indicating relatively close agreement in the directly connected mutation pairs under these settings. SCsnvcna also had comparatively low values in multiple conditions, although its distributions varied with the simulation parameters. SiFit generally had higher nPCD distances, while COMPASS showed greater variation.

SCITE provided a particularly clear example of the differences between local and global tree metrics. Although it achieved relatively low CASet distances in several conditions, its nPCD values were close to one across the displayed SNV-focused settings (Fig. 4 and Supplementary Fig. S15). One possible explanation lies in the representation of its mutation tree. SCITE assigns each mutation to a separate node, whereas the ground truth trees can contain multiple mutations at the same node. Mutations represented by a single node in the ground truth may therefore form a chain of individually ordered nodes in the SCITE tree, changing the direct parent–child mutation pairs even when much of the ancestral history is preserved. We retained the original mutation-node resolution of SCITE rather than imposing additional mutation grouping. This example illustrates how local mutation relationships and broader ancestral histories can receive different assessments under different tree metrics. The CNA-focused simulations provided another setting in which the methods differed in their recovery of evolutionary relationships (Supplementary Figs. S12, S14, S17, and S19). SCsnvcna showed comparatively stable CASet and DISC values across several of the tested conditions, whereas SCITE and COMPASS exhibited larger changes in some parameter sweeps. For example, when the false-negative rate increased from 0.5 to 0.7, SCITE’s CASet distance increased from 0.40 to 0.78 and its DISC distance from 0.59 to 0.83. Over the same conditions, SCsnvcna’s CASet values changed from 0.54 to 0.44 and its DISC values from 0.58 to 0.54. In the SNV-count comparison, COMPASS also showed higher CASet and DISC distances at 300 SNVs than at 50 SNVs. These results indicate that the effects of changing observation conditions extend to phylogenetic reconstruction, but are not uniform across methods or evolutionary relationships. We further evaluated the recovery of direct parent–child mutation relationships in the CNA-focused simulations using nPCD (Supplementary Fig. S16).

Across these analyses, the choice of metric affected how reconstructed trees were assessed. CASet and DISC describe complementary aspects of ancestral inheritance, while nPCD focuses on direct mutation connections. A method with relatively low global tree distances did not necessarily recover local relationships equally well. Across methods, differences in the recovery of shared ancestry, lineage-specific mutation sets, and direct mutation relationships indicate that individual methods capture different aspects of tumor evolutionary history with varying accuracy.

#### Practical considerations for method selection

We jointly examined reconstruction accuracy and computational requirements for each of the three inference tasks in both simulation tracks. Detailed measurements of running time, CPU time, and peak memory usage are reported in Supplementary Tables S2–S6. For cell clustering, the radar plots summarize ARI and V-measure alongside running time, CPU time, and peak memory usage (Fig. 5 and Supplementary Fig. S22). The corresponding profiles for genotype recovery include accuracy, sensitivity, and specificity (Supplementary Figs. S20 and S23), whereas those for phylogenetic reconstruction include CASet, DISC, and nPCD (Supplementary Figs. S21 and S24). Each metric was normalized independently within each simulation condition, with values farther from the center indicating better relative performance (Supplementary Methods Section 1.4).

**Figure 5:**
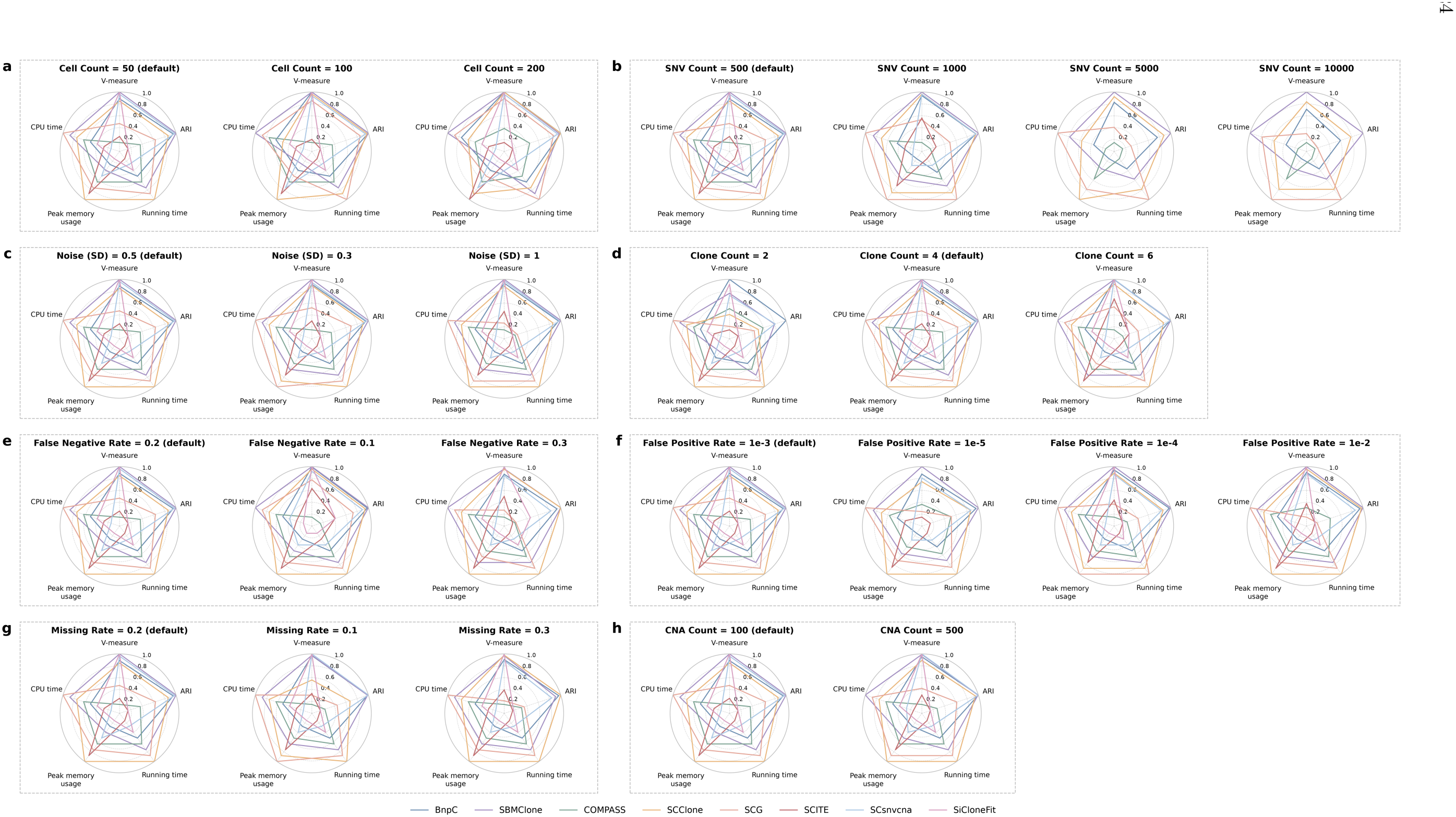
Clustering and computational resource profiles in SNV-focused simulations. Each radar panel shows ARI, V-measure, running time, peak memory usage, and CPU time across methods, with panels a-h varying cell count, SNV count, noise SD, clone count, false-negative rate, false-positive rate, missing rate, and CNA count. Each axis is normalized per panel so that farther from the center indicates better relative performance (Supplementary Methods Section 1.4).

For cell clustering, SBMClone and SCClone combined relatively high clustering scores with low computational requirements across many SNV-focused conditions. BnpC also achieved high clustering accuracy but required more memory as the number of SNVs increased. In the CNA-focused simulations, COMPASS achieved comparatively high clustering scores across several conditions, whereas SBMClone and SCG generally required less running time but achieved lower clustering scores in many settings.

For genotype recovery, SCClone maintained high accuracy, sensitivity, and specificity with relatively low computational requirements across many SNV-focused conditions, including those with larger SNV counts. BnpC also achieved high genotype accuracy but required more memory as the number of SNVs increased. In the CNA-focused simulations, the relative performance of the methods varied more substantially across parameter settings, with no single method consistently achieving high scores across all genotype recovery and computational metrics.

For phylogenetic reconstruction, individual methods exhibited different combinations of reconstruction accuracy and computational requirements. In the SNV-focused simulations, SCITE and SCsnvcna recovered ancestral mutation relationships relatively well across several conditions but required considerable running time. SCITE generally exhibited low peak memory usage despite its long running and CPU times. SiCloneFit achieved competitive CASet and DISC distances in several settings but also incurred substantial computational costs. SiFit and COMPASS generally required shorter running times, although their reconstruction accuracy varied across simulation conditions. These profiles indicate that higher computational costs did not consistently translate into more accurate recovery of shared ancestry or lineage-specific mutation inheritance.

Based on these comparisons, together with the evaluation of clustering errors, genotype recovery errors, and local mutation relationships, we summarized candidate methods according to data characteristics, analytical objectives, and computational priorities (Table 1). Computational feasibility also differed among methods (Supplementary Table S7). In the SNV-focused simulations, SCITE and SCsnvcna each completed 80 of the 90 planned runs, whereas SiCloneFit completed 70. In the CNA-focused simulations, SiCloneFit completed 96 of the 115 planned runs, while the other methods completed all or nearly all planned runs. Method selection should therefore consider the availability of valid outputs in addition to reconstruction accuracy and computational requirements.

**Table 1:** A guide for method selection in clonal and phylogenetic inference from single-cell DNA sequencing data. Candidate methods are summarized according to their relative reconstruction accuracy, data characteristics, analytical objectives, and computational requirements across the evaluated simulation settings. Recommendations are subject to method-specific input requirements and the availability of evaluable results, and do not imply uniformly high accuracy across all conditions.

| **Analysis task** | **Data characteristics or analytical priority** | **Candidate methods** |
|---|---|---|
| **Cell clustering** | SNV-focused | BnpC, SBMClone, SCClone |
|  | Large SNV count | SBMClone |
|  | CNA-focused, missing rate of 0.75–0.85 | BnpC, SBMClone, SCClone |
|  | CNA-focused, missing rate of 0.95 | COMPASS |
|  | Short running time | SBMClone, SCG |
| **Genotype recovery** | SNV-focused | BnpC, SCClone |
|  | Large SNV count | SCClone |
|  | CNA-focused | SiCloneFit, SCClone, SCG |
|  | CNA-focused, missing rate of 0.75–0.85 | BnpC, SCClone |
|  | Accuracy and computational efficiency in SNV-focused settings | SCClone |
| **Phylogenetic reconstruction** | SNV-focused, shared ancestral mutations (CASet) | SCsnvcna, SCITE |
|  | SNV-focused, distinctly inherited mutations (DISC) | SCITE, SCsnvcna, SiCloneFit |
|  | SNV-focused, direct mutation relationships (nPCD) | SiCloneFit, SCsnvcna |
|  | CNA-focused, ancestral mutation relationships | SiFit, SCsnvcna |
|  | CNA-focused, missing rate of 0.75–0.85 | SCITE, COMPASS |
|  | CNA-focused, missing rate of 0.95 | COMPASS |
|  | Low peak memory usage (SNV-focused) | SCITE |
|  | Short running time | SiFit, COMPASS |
|  | Large SNV count (computational feasibility) | SiFit, COMPASS |

#### Clonal and phylogenetic inference in real tumor datasets

We further examined clonal and phylogenetic inference in eight tumor datasets, including two metastatic colorectal cancer patients (CRC1 and CRC2) from Leung et al. [28] and six childhood acute lymphoblastic leukemia (ALL) patients (Pat1–Pat6) from Gawad et al. [16]. We restricted our real-data analyses to single-cell SNV profiles. We compared inferred cell assignments with the original-study clusterings for the CRC datasets and with model-based reference clusterings for the ALL datasets. We further examined whether the mutation acquisition relationships obtained from SCITE, SiCloneFit, and SiFit were consistent with previously reported evolutionary histories.

The CRC1 dataset represents a case of metastatic colorectal cancer for which the original study reported monoclonal seeding from the primary colon tumor to the liver [28]. Among the clustering methods, SBMClone and SCClone achieved the highest ARIs of approximately 0.61 and 0.60, respectively, while SBMClone and SCG had the highest V-measures (Fig. 6a–b). Most methods identified the two major cell populations, although their partitioning of the remaining cells differed. The mutation trees provided further information about the genetic relationships underlying these populations (Fig. 6c).

**Figure 6:**
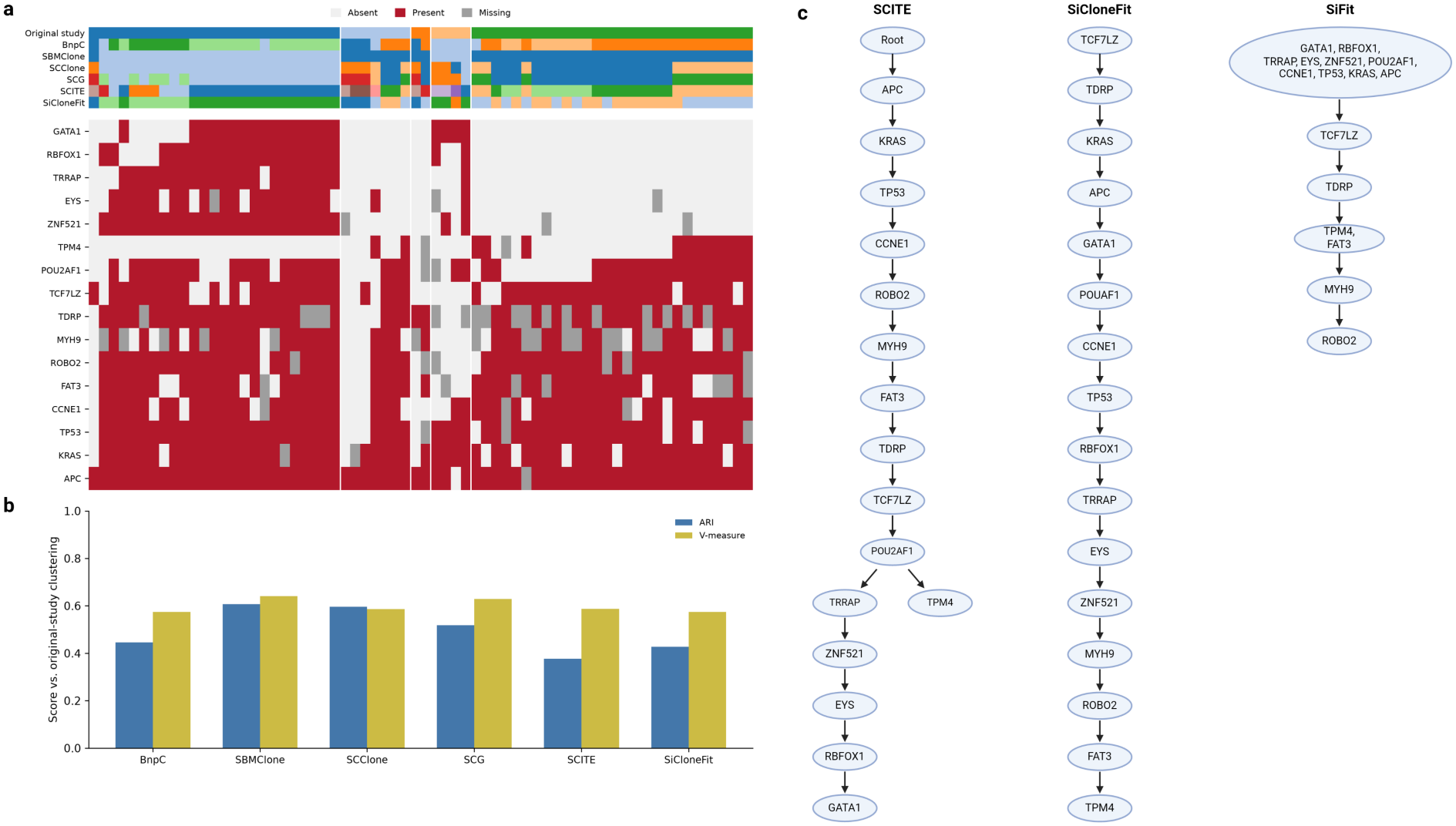
CRC1 genotype matrix, inferred clustering, and mutation-acquisition trees. (a) Binarized mutation status (absent/present/missing) for the 16 profiled SNVs (rows) across 66 cells (columns, grouped by the original-study clustering [28]), with color tracks above the matrix showing each method’s inferred clustering; track colors are assigned independently and are not matched across tracks. (b) Adjusted Rand Index (ARI) and V-measure of each method’s clustering against the original-study clustering. (c) Mutation trees inferred by SCITE, SiCloneFit, and SiFit. SCITE infers a mutation tree directly; SiCloneFit and SiFit instead infer a tree over cells, from which each mutation’s acquisition point is placed at the most recent common ancestor of the cells carrying it, with mutations placed at the same node chained in the order given. Where two or more mutations map to the same node, the tree provides no evidence to order them, and they are shown grouped together in a single box rather than as an arbitrary chain.

SCITE placed mutations in *APC, KRAS*, and *TP53* at the beginning of the CRC1 mutation tree. The early acquisition of *APC* is consistent with both the classical model of colorectal tumorigenesis and the identification of an early *APC*-mutated progenitor population in this patient [29, 28]. More notably, SCITE recovered a branching event following the acquisition of *POU2AF1*, separating a lineage carrying *TPM4* from another carrying mutations in *TRRAP, ZNF521, EYS, RBFOX1*, and *GATA1*. These mutations correspond to the primary- and metastasis-specific mutations reported by Leung et al. The same separation was subsequently recovered by SCsnvcna using both SNV and CNA information [14]. In contrast, the mutation tree derived from SiCloneFit placed these mutations along a single lineage, while SiFit grouped 10 mutations, including the three driver mutations and several metastasis-specific mutations, at the first mutation-bearing node.

The Pat1 dataset contained 111 leukemic cells profiled at 20 SNV loci. Gawad et al. [16] investigated clonal diversification in these leukemia samples. Using only the SNV profiles, BnpC achieved the highest ARI of approximately 0.79 against our model-based reference clustering, whereas SBMClone achieved the highest V-measure of approximately 0.84 (Fig. 7a–b). Although several methods achieved relatively high agreement with the reference clustering, the three phylogenetic methods reconstructed substantially different mutation histories (Fig. 7c). Both SCITE and SiCloneFit placed the mutation in *PPIG* (`chr2_170493981`) first. However, SCITE produced a linear mutation tree, whereas SiCloneFit grouped the mutations into four successive mutation-bearing nodes. For SiFit, all 20 mutations were mapped to a single ancestral node through LCA placement, leaving their relative acquisition order unresolved.

**Figure 7:**
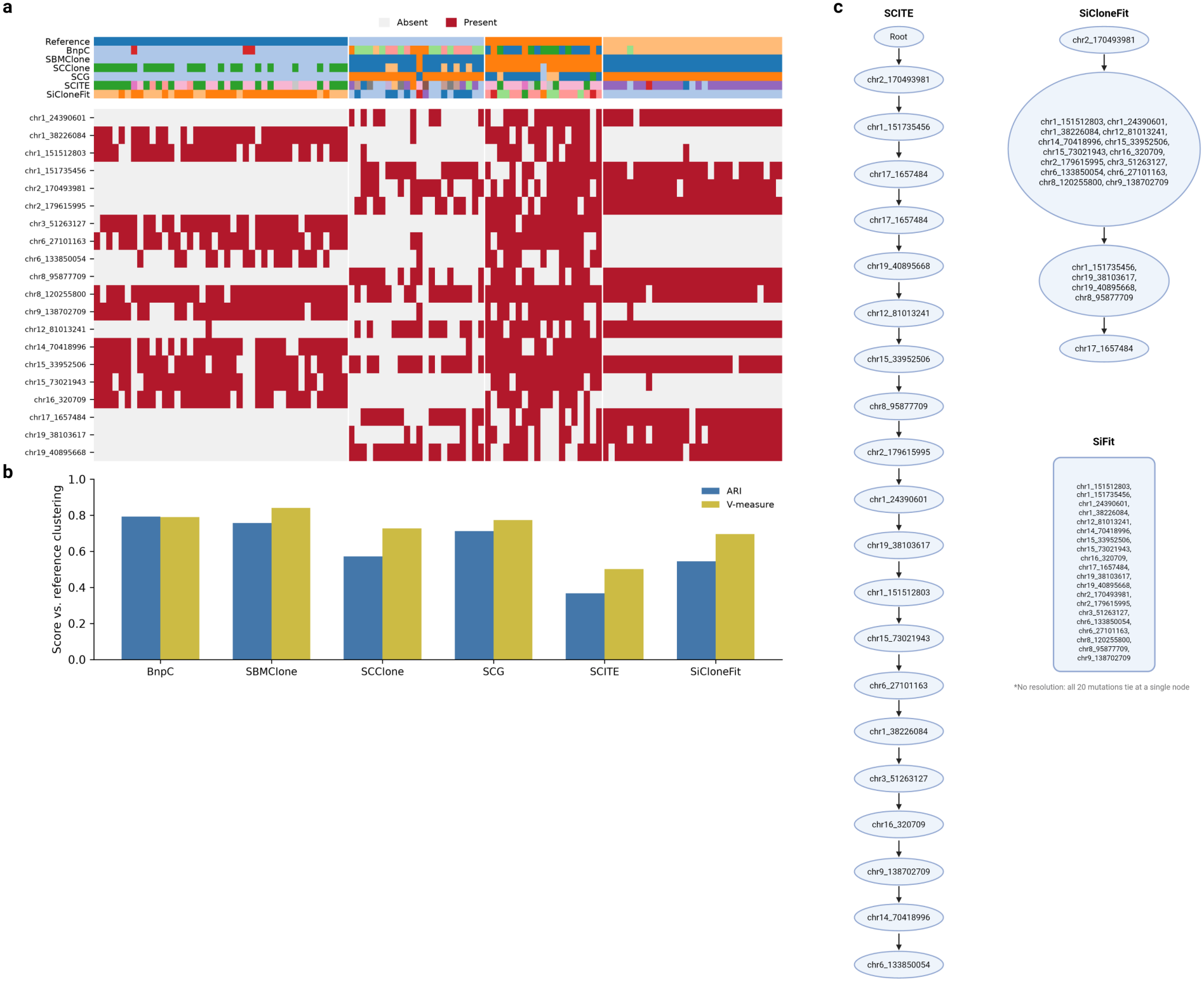
Pat1 genotype matrix, inferred clustering, and mutation-acquisition trees. (a) Binarized mutation status (absent/present) for 20 SNVs (rows, identified by genomic locus [16]) across 111 cells (columns). Color tracks show each method’s inferred clustering, with colors assigned independently per track. No published clustering exists for this patient, so “Reference” is a binary finite-mixture model (flexmix, EM; *k* = 4 by BIC/AIC) fit on this matrix, not an independent ground truth. (b) ARI and V-measure of each method’s clustering against this reference. (c) Mutation trees inferred by SCITE, SiCloneFit, and SiFit (loci identified by genomic locus). SCITE infers a mutation tree directly; SiCloneFit and SiFit infer a cell tree, from which each mutation is placed at the most recent common ancestor of its carrier cells, with mutations tied to the same node shown grouped in a single box rather than arbitrarily ordered. For SiFit, all 20 mutations tie at one node, i.e., the cell tree gives no resolving power.

The reconstructed Pat1 trees also differed from evolutionary histories reported in previous studies of the same patient. Malikic et al. [30] identified an early branching event using both SCITE and B-SCITE and showed that incorporating bulk sequencing information changed the inferred mutation ordering. Kuipers et al. [12] further identified evidence supporting the acquisition and subsequent loss of a mutation in *MAL2* (`chr8_120255800`). In our reconstructions derived from SiCloneFit and SiFit, this mutation was grouped with other mutations rather than resolved as a separate early acquisition. These differences illustrate the difficulty of reconstructing mutation ordering from SNV observations alone, particularly when mutation losses or other genomic alterations may contribute to the observed genotype patterns.

The remaining six datasets showed substantial variation in clustering agreement and reconstructed evolutionary relationships (Supplementary Figs. S25– S36). In CRC2, agreement with the original-study clustering was lower than in CRC1, although the three phylogenetic reconstructions consistently placed mutations in *TP53* and *TOX* early in the tree and retained several common descendant mutation groups. Among the remaining ALL datasets, SCG showed strong agreement with the model-based reference in Pat2, SiCloneFit performed comparatively well in Pat3, and SBMClone achieved the highest ARI in Pat5. Agreement was considerably lower across methods in Pat6, which contained only 10 profiled SNVs. Differences in mutation-order resolution were also observed across these datasets, with SCITE producing individually ordered mutation nodes and the trees derived from SiFit and SiCloneFit frequently containing large groups of mutations whose relative order remained unresolved.

Overall, SNV-based methods recovered several previously reported evolutionary relationships, particularly in CRC1, but differed in mutation ordering and branching structure even when their clustering results were similar.

## Discussion

Our benchmark shows that method performance in clonal and phylogenetic inference depends on both the characteristics of single-cell DNA sequencing data and the information being reconstructed. Methods that recovered cell populations accurately in the SNV-focused simulations did not always retain their advantage in the CNA-focused setting. Moreover, high genotype accuracy did not necessarily coincide with accurate clustering, and the recovery of shared ancestral mutations did not always indicate accurate reconstruction of direct mutation relationships. These differences suggest that method selection requires consideration of both the available genomic information and the biological questions being addressed.

Previous benchmarking studies have examined different parts of this inference process. Khan and Mallory evaluated cell clustering and genotype inference using simulated and real single-cell DNA sequencing datasets [24]. The evaluation accompanying CellPhy compared phylogenetic reconstruction methods under different sequencing errors and evolutionary scenarios [31], while Zhang et al. investigated methods that integrate SNVs and CNAs for tumor phylogeny inference [14]. Other studies have considered broader aspects of tumor heterogeneity inference, including subclonal reconstruction from bulk sequencing data, phylogenetic inference across different study designs, and evolutionary analyses based on single-cell copy-number profiles [32, 33, 34]. Building on these studies, our benchmark examines cell clustering, genotype recovery, and phylogenetic reconstruction within a common evaluation framework, allowing us to investigate how performance across these tasks changes with sequencing conditions.

The relative performance of SNV-based and SNV–CNA integrative methods is particularly relevant when choosing an analysis strategy for a given sequencing protocol. BnpC, SBMClone, and SCClone recovered cell populations accurately across many SNV-focused conditions and remained competitive under moderate missingness in the CNA-focused simulations. Under extreme missingness, however, COMPASS showed a clear relative advantage in clustering.

Increasing the number of SNVs also improved clustering for several SNV-based methods in the CNA-focused simulations. These observations suggest that the usefulness of additional genomic information depends in part on how much informative variation can be recovered from SNV observations. Nevertheless, incorporating CNA information does not guarantee better performance, as illustrated by the differences between COMPASS and SCsnvcna across the three inference tasks. These methods use copy-number information in different forms and at different stages of inference, which is an important consideration when determining their applicability to experimental datasets.

Evaluating clustering and genotype recovery separately also revealed differences that would be overlooked by considering either task alone. SCITE achieved high genotype accuracy in several SNV-focused conditions but tended to divide ground truth cell populations into multiple inferred groups, whereas COMPASS more frequently grouped cells from different populations together under these conditions. These two types of clustering errors can lead to different interpretations of clonal diversity. Similarly, the contrasting sensitivity and specificity of SCITE and COMPASS indicate that genotype recovery errors are not distributed uniformly between mutated and nonmutated entries. An inferred clone may therefore contain largely correct genotype calls while its defining mutations are incorrectly recovered or its cellular composition is inaccurately estimated. This distinction matters when inferred clonal populations are subsequently used to study mutation co-occurrence or reconstruct tumor evolutionary histories.

Our real-data analyses illustrate how differences in evolutionary inference can affect biological interpretation. In CRC1, SCITE recovered previously reported relationships among early driver mutations and the separation of primary- and metastasis-associated mutations using SNV profiles alone. However, the reconstructions derived from SiFit and SiCloneFit represented these relationships differently. In Pat1, the inferred mutation-acquisition trees also differed from previously reported evolutionary histories, including the placement of a mutation in *MAL2* for which earlier studies identified evidence of mutation loss [12, 30]. Distinguishing biological mutation loss from technical allelic dropout is difficult when only SNV observations are available. While finite-sites models allow recurrent mutations and mutation losses, methods such as SCsnvcna and SCARLET use copy-number information to constrain where mutation losses can occur [14, 35]. The biological relevance of these constraints has been demonstrated in metastatic colorectal cancer, where accounting for CNA-supported mutation losses led to a different interpretation of metastatic seeding [35]. Thus, copy-number information can contribute not only to identifying distinct cell populations but also to interpreting the evolutionary events underlying their mutation profiles.

The assessment of reconstructed evolutionary histories further depends on which relationships are evaluated. In our simulations, CASet and DISC occasionally favored different methods, despite both being based on ancestral mutation sets. Comparisons with nPCD revealed more pronounced differences between the recovery of broader ancestral relationships and direct mutation connections. SCITE provides a particularly clear example, with relatively low CASet distances in several conditions but high nPCD distances. Its single-mutation node representation differs from the simulated clonal trees, in which multiple mutations can be assigned to the same node. Collapsing consecutive mutation nodes could alter direct parent–child relationships without changing the genotype profiles of attached cells in some cases. We therefore retained SCITE’s original mutation-node resolution rather than introducing additional assumptions about mutation grouping. Conversely, expanding colocated mutations during tree conversion introduces an ordering that was not explicitly resolved by the original reconstruction. Differences among tree metrics should consequently be interpreted in the context of both the relationships they measure and the tree representations used for evaluation.

Computational feasibility introduces another dimension to method selection. SBMClone maintained high clustering accuracy at larger SNV counts, while SCClone recovered genotype profiles accurately with relatively low computational requirements. Several phylogenetic methods, in contrast, did not provide evaluable results at 5,000 and 10,000 SNVs. Reconstructing evolutionary relationships requires searching a rapidly expanding space of possible tree topologies, and many formulations of this inference problem are NP-hard [36]. The computational demands of different methods also depend on their search strategies and implementations. In our benchmark, greater resource use did not consistently translate into more accurate reconstruction, highlighting the importance of considering computational requirements alongside the specific inference outputs required.

Software dependencies and execution constraints also affected the scope of our evaluation. We explored optimization-based approaches such as SCARLET and ConDoR, whose evolutionary constraints require specialized optimization procedures [35, 37]. In our computational environment, the available Gurobi academic license configuration supported only two concurrent solver sessions, limiting the parallel execution of repeated experiments. BiTSC2 did not complete a run within the available runtime budget and was therefore excluded from the systematic evaluation [38]. Even among the evaluated methods, run completion varied, particularly for SCITE, SCsnvcna, and SiCloneFit. These practical constraints become especially important when inference must be repeated across multiple datasets or parameter combinations. Several aspects of our evaluation define the scope of these findings. The two simulation tracks differ in multiple data characteristics and therefore represent distinct sequencing conditions rather than a controlled comparison of the contribution of CNA information alone. Our real-data analyses were restricted to SNV profiles, although additional genomic information was available in the original studies. Furthermore, agreement with published or model-based reference clusterings does not establish the accuracy of the underlying clonal reconstruction. Extending the real-data comparisons to jointly measured or independently profiled SNVs and CNAs would provide further insight into the contribution of different genomic signals to evolutionary inference.

Overall, the capabilities and limitations of individual methods become more apparent when cell clustering, genotype recovery, and phylogenetic reconstruction are considered together. Our benchmark provides practical guidance for selecting methods according to data characteristics, analytical objectives, and computational requirements, while highlighting the importance of understanding which aspects of tumor evolution can be reliably recovered from the available sequencing data.

## Methods

### Overview of the benchmarking framework

Clonal analysis of scDNA-seq data involves identifying genetically distinct cell groups and reconstructing their evolutionary relationships. These tasks depend on the SNV and CNA information available from the sequencing protocol and on how methods handle incorrect calls and missing observations [23, 14]. We therefore organized our benchmark around three outputs—cell assignments, inferred genotypes, and reconstructed phylogenies—and evaluated methods according to the outputs they provide (Fig. 1 and Supplementary Table S1).

The methods connect these outputs in different ways. SCITE reconstructs mutation trees from noisy SNV profiles [23], whereas SiCloneFit jointly infers cell assignments, clonal genotypes, and the relationships among clones [18]. These methods link genotypes through mutation inheritance along a tree while accounting for errors in the observed data. COMPASS and SCsnvcna also use CNA information in phylogenetic inference, although their inputs differ. COMPASS uses SNV and CNA observations from the same cells [11], whereas SCsnvcna places SNVs and separately profiled SNV cells on a tree inferred from CNA data [14]. In contrast, BnpC, SCClone, and SCG infer cell groups and genotypes using probabilistic clustering models without explicitly reconstructing a tree [20, 17, 21]. SBMClone identifies groups through stochastic block modeling of a cell–mutation graph [22]. The comparison therefore includes methods that focus on identifying clonal groups and methods that also infer their evolutionary relationships.

To evaluate these outputs against known ground truth, we simulated clonal histories containing both SNVs and CNAs and generated observed profiles under two data settings. The SNV-focused setting contained more SNV loci with lower false-negative and missing rates, whereas the CNA-focused setting contained fewer SNV loci with higher false-negative and missing rates. Within each setting, we varied the numbers of cells, clones, SNVs, and CNAs, together with genotype error rates, missingness, and copy-number noise (Table 2). Each parameter setting included five independent replicates. We analyzed the two settings separately because they differed in several properties, rather than treating them as a controlled comparison of SNV-only and combined SNV–CNA inputs.

**Table 2:** Default parameters and experimental variables for SNV-focused and CNA-focused simulation tracks.

|  | **SNV-focused (MDA-like)** |  | **CNA-focused (DOP-PCR-like)** |  |
| **Parameter** | **Default** | **Varied values** | **Default** | **Varied values** |
|---|---|---|---|---|
| Clones | 4 | 2, 4, 6 | 4 | 2, 4, 6 |
| Cells | 50 | 100, 200 | 1000 | 500, 750, 1000 |
| SNVs | 500 | 1000, 5000, 10000 | 150 | 50, 150, 300 |
| CNAs | 100 | 500 | 200 | 100, 200, 300 |
| *p*<sub>fp</sub> | 10<sup>−3</sup> | 10<sup>−5</sup>, 10<sup>−4</sup>, 10<sup>−2</sup> | 10<sup>−4</sup> | 10<sup>−6</sup>, 10<sup>−5</sup>, 10<sup>−4</sup> |
| *p*<sub>fn</sub> | 0.2 | 0.1, 0.3 | 0.6 | 0.5, 0.6, 0.7 |
| *p*<sub>miss</sub> | 0.2 | 0.1, 0.3 | 0.95 | 0.75, 0.85, 0.95 |
| *σ* (noise SD) | 0.5 | 0.3, 1.0 | 0.5 | 0.3, 1.0 |

We used cell clustering as the starting point for evaluation. Where cell assignments were reported or could be derived from a method’s output, we compared them with the ground truth using the adjusted Rand index (ARI) [39] and V-measure [40]. For methods that provided genotype estimates, we used accuracy, sensitivity, and specificity to measure overall recovery and distinguish missed mutations from false-positive calls. Method-specific procedures for obtaining standardized cell-by-mutation genotype matrices are described in Supplementary Methods Section 1.2. For methods that reconstructed trees, we used CASet and DISC to evaluate broader ancestral mutation relationships[41], and normalized Parent–Child Distance (nPCD) to evaluate direct mutation relationships. These metrics capture different aspects of phylogenetic reconstruction. Evaluating these outputs separately allowed us to examine whether accurate recovery of cell groups was accompanied by accurate genotypes and evolutionary relationships, rather than using clustering performance alone to judge methods that support additional tasks.

We also measured running time, CPU time, and peak memory usage. We considered these measurements alongside task-specific accuracy to compare computational requirements for clonal identification, genotype recovery, and lineage reconstruction.

### SNV-based clustering and genotype inferencing methods

#### BnpC

[20] is a Bayesian nonparametric clustering method for clonal clustering and genotype imputation from single-cell SNV profiles. It places a Chinese Restaurant Process (CRP) prior over clonal assignments, allowing the number of clones to be inferred directly from the data rather than specified in advance. This makes it particularly advantageous when the true clonal complexity is unknown, a common challenge in tumor single-cell sequencing.

#### SBMClone

[22] identifies clonal clusters by modeling the cell-by-mutation binary matrix as a bipartite graph and applying stochastic block model (SBM) inference to detect community structure. Because SBM inference operates directly on the presence-absence pattern of reads across cells, SBMClone is particularly suited to ultra-low coverage whole-genome sequencing data (0.03–0.5×), where sparse and noisy read counts make SNV-based approaches unreliable.

#### SCClone

[17] performs clonal clustering and genotype imputation from single-cell SNV profiles using a Bayesian probabilistic mixture model solved via expectation-maximization (EM). Rather than requiring the number of clones to be specified in advance, SCClone evaluates models across a range of clone numbers and selects the optimal *K* based on intercluster variance, offering a computationally efficient alternative to sampling-based inference.

#### SCG

[21] models clonal structure and infers genotypes from single-cell SNV profiles using a hierarchical Bayesian framework, where mean-field variational inference is employed to approximate the posterior distribution. As one of the earliest tools developed for this task, SCG laid the groundwork for subsequent Bayesian approaches to clonal inference from scDNA-seq data.

### SNV-based phylogenetic tree reconstruction methods

#### SCITE

[23] is designed to reconstruct mutation histories from noisy single-cell SNV profiles, representing the inferred clonal evolution as a mutation tree in which each node corresponds to a mutation and each cell is attached to the node reflecting its most recently acquired mutation. SCITE explicitly models false positives and allelic dropout, the two dominant sources of single-cell sequencing noise, and jointly infers these error rates together with the tree topology and cell attachments through a stochastic MCMC search. The tree model follows the Infinite Sites Assumption, under which each mutation is assumed to occur exactly once and is never subsequently lost.

#### SiFit

[19] reconstructs cell lineage trees from single-cell SNV profiles, where each leaf represents an individual cell and the tree topology reflects evolutionary relationships between cells. Operating under the Finite Sites Model (FSM), SiFit employs a heuristic search strategy motivated by Metropolis-Hastings moves, efficiently navigating the large tree space without exhaustively exploring all possible topologies.

#### SiCloneFit

[18] extends the phylogenetic framework of SiFit by simultaneously inferring clonal population structure, clonal genotypes, and the clonal phylogeny from single-cell SNV profiles. It places a tree-structured Chinese Restaurant Process (CRP) prior over clonal assignments, enabling the number of clones to be inferred nonparametrically. Operating under the Finite Sites Model (FSM), SiCloneFit further accounts for mutation recurrence, deletion, and loss of heterozygosity (LOH) along the branches of the clonal phylogeny. Inference is performed via a Gibbs sampling algorithm comprising partial reversible-jump and partial Metropolis-Hastings updates to jointly explore the posterior over all parameters, making it the first fully Bayesian framework to jointly reconstruct tumor clones and their evolutionary history from single-cell sequencing data.

### Joint SNV and CNA phylogenetic tree reconstruction methods

#### COMPASS

[11] is designed for high-throughput targeted amplicon sequencing platforms such as the MissionBio Tapestri^®^, which uses targeted PCR amplification that avoids the strong amplification biases introduced by MDA, enabling joint inference of SNVs and CNAs from the same cells. Building on this, COMPASS explicitly models amplicon-specific coverage fluctuations that are independent of copy number changes, making it robust to the non-uniform coverage inherent to amplicon-based sequencing, while scaling efficiently to datasets with thousands of cells.

#### SCsnvcna

[14] jointly models SNVs and CNAs to place SNVs onto a pre-inferred CNA tree, enabling simultaneous clustering and phylogenetic reconstruction. Rather than treating SNVs and CNAs independently, SCsnvcna leverages cellular prevalence (CP) to determine the most probable placement of each SNV on the CNA tree, capturing the evolutionary interactions between the two mutation types. This makes it particularly suited for aneuploid tumors where SNV patterns are shaped by underlying copy number variation.

### Evaluation metrics

We evaluated tool performance across three analytical tasks: cell clustering, genotype imputation, and phylogenetic tree reconstruction. Each task was assessed using complementary metrics that capture distinct aspects of reconstruction accuracy.

#### Cell Clustering

We evaluate clustering performance by comparing the inferred cluster labels against the ground truth cluster assignments using two complementary metrics: V-measure [40] and Adjusted Rand Index (ARI) [39], where cells sharing identical genotype profiles are assigned to the same cluster. For tools that do not explicitly output cluster assignments, cluster labels were derived through tool-specific post-processing of their outputs. Details of these procedures are provided in Supplementary Methods.

#### V-measure

V-measure evaluates clustering quality based on homogeneity and completeness, both defined using conditional entropy [40]. Let *C* and *K* denote the ground truth and inferred cluster assignments, respectively. Conditional entropy measures the uncertainty in one cluster assignment given knowledge of the other. Specifically, *H*(*C* | *K*) quantifies the remaining uncertainty about the ground truth cluster of a cell when its inferred cluster is known, whereas *H*(*K* | *C*) quantifies the uncertainty about its inferred cluster when its ground truth cluster is known.

Homogeneity (*h*) measures whether each inferred cluster contains only cells from the same ground truth cluster. It is defined as

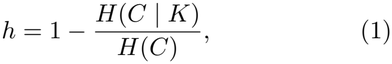

where *H*(*C*) is the entropy of the ground truth cluster assignments. Completeness (*c*) measures whether all cells belonging to the same ground truth cluster are assigned to a single inferred cluster. It is defined as

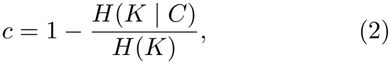

where *H*(*K*) is the entropy of the inferred cluster assignments. V-measure is calculated as the harmonic mean of homogeneity and completeness:

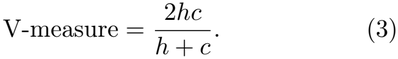

V-measure ranges from 0 to 1, with higher values indicating better agreement between inferred and ground truth cluster assignments.

#### Adjusted Rand Index (ARI)

ARI measures the similarity between inferred and ground truth cluster assignments based on whether pairs of cells are consistently grouped together or separated, while adjusting for agreement expected by chance [39].

Let *a* denote the number of cell pairs assigned to the same cluster in both assignments, and *b* the number assigned to different clusters in both. The Rand Index (RI) is defined as

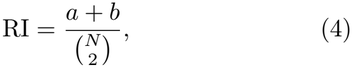

where *N* is the total number of cells. ARI adjusts RI for chance agreement as

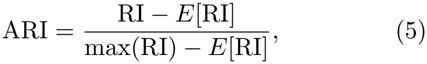

where *E*[RI] is the expected Rand Index under the random clustering model. An ARI of 1 indicates perfect agreement with the ground truth, 0 indicates agreement expected by chance, and negative values indicate agreement below the chance expectation.

### Genotype imputation

#### Accuracy

Accuracy measures the overall proportion of correctly imputed entries in the genotype matrix, considering both mutated and nonmutated loci.

It is defined as

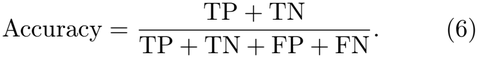

#### Sensitivity

Sensitivity measures the proportion of true mutation entries correctly recovered by the tool, reflecting its ability to identify mutations present in the ground truth matrix:

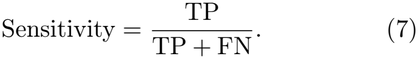

#### Specificity

Specificity measures the proportion of true nonmutation entries correctly identified by the tool, reflecting its ability to avoid false-positive mutation calls:

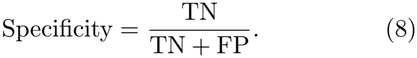

#### Phylogenetic tree reconstruction

Phylogenetic tree reconstruction aims to recover the evolutionary history of tumor cells by inferring the order of mutation acquisition and the ancestral relationships among mutations and cell lineages. Evaluating reconstructed trees is challenging because different aspects of evolutionary history cannot be fully captured by a single metric. We therefore used three complementary metrics to assess phylogenetic reconstruction at two levels: global ancestral relationships and local mutation relationships.

CASet and DISC evaluate global evolutionary relationships by comparing shared and distinctly inherited ancestral mutation sets, respectively. Normalized Parent–Child Distance (nPCD) evaluates local mutation relationships by comparing direct parent–child mutation relationships. CASet, DISC, and nPCD require a reference tree and were used to evaluate topological reconstruction accuracy in simulated datasets. Because the evaluated methods differ in how they represent evolutionary relationships, we converted their outputs into mutation-labeled trees using method-specific procedures. For SiFit and SiCloneFit, which reconstruct cell lineage trees, each mutation was assigned to the lowest common ancestor (LCA) of cells carrying that mutation. For COMPASS and SCsnvcna, mutation placements were derived from the inferred clone genotypes and SNV assignments, respectively, while SCITE retained its original mutation-tree structure. The detailed conversion procedures for individual methods and evaluation metrics are described in Supplementary Section 1.3.

#### CASet and DISC

The CASet and DISC compare ancestral mutation relationships between the inferred and ground truth trees [41]. For a mutation *i* in tree *T*, let *A*_*T*_ (*i*) denote its ancestral set, containing the mutations along the path from the root to mutation *i*, including *i* and any other mutations at *v*_*i*_.

CASet compares the common ancestors of each pair of mutations between the inferred and ground truth trees. For each unordered pair (*i, j*), the common ancestor set is defined as *C*_*T*_ (*i, j*) = *A*_*T*_ (*i*) ∩ *A*_*T*_ (*j*), representing mutations inherited by both lineages. CASet is calculated as the average Jaccard distance between the corresponding common ancestor sets in the inferred tree 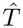 and ground truth tree *T* ^*\**^:

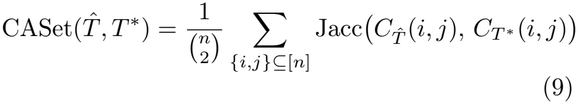

Here, *n* is the total number of mutations, and Jacc denotes the Jaccard distance between two sets.

DISC instead compares the ancestral mutations that distinguish one lineage from another. For each ordered pair (*i, j*), the distinctly inherited set is defined as *D*_*T*_ (*i, j*) = *A*_*T*_ (*i*) \ *A*_*T*_ (*j*), containing mutations that are ancestors of *i* but not of *j*. DISC is calculated as the average Jaccard distance between these sets across all ordered mutation pairs:

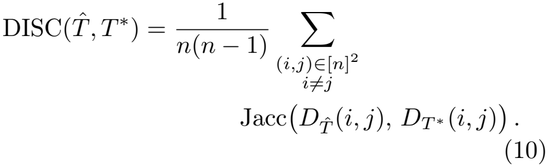

Both metrics range from 0 to 1, with lower values indicating greater similarity to the ground truth tree. CASet is more sensitive to errors near the root, whereas DISC places greater emphasis on differences closer to the leaves. Both metrics were computed using the reference implementation available at https://bitbucket.org/oesperlab/stereodist.

#### Normalized Parent–Child Distance (nPCD)

Motivated by the parent–child distance introduced by Govek et al. [42], we defined a normalized distance to evaluate direct mutation relationships between inferred and ground truth trees. Unlike the original formulation, our definition excludes relationships between mutations assigned to the same node. Let *M* denote the common set of *n* mutation labels in the inferred and ground truth trees. For each mutation *i ∈ M*, let *v*_*T*_ (*i*) denote the node containing mutation *i*, and let pa_*T*_ (*v*) denote the direct parent node of node *v*. We define the set of parent–child mutation relationships as

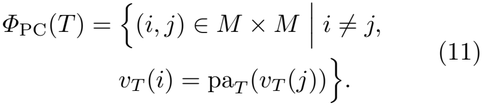

Only mutations assigned to directly connected parent and child nodes are considered parent–child relationships. Mutations assigned to the same node are not treated as having a parent–child relationship, as their evolutionary order is unresolved. Indirect ancestor–descendant relationships between different nodes are also excluded. An unlabeled virtual root is not included in the mutation relationship set.

The number of differing parent–child relationships is calculated as the size of the symmetric difference between the two relationship sets:

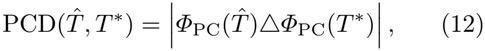

where 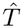 and *T* ^*\**^ denote the inferred and ground truth trees, respectively, and Δ denotes the symmetric difference. Thus, PCD counts mutation relationships present in one tree but absent from the other.

To account for differences in mutation numbers across datasets, we normalized PCD using the Jaccard distance between the two relationship sets:

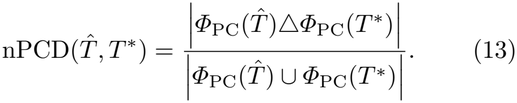

When both relationship sets are empty, nPCD is defined as zero. The resulting score ranges from 0 to 1, with lower values indicating greater agreement in local mutation relationships. Unlike the original PCD, which counts the absolute number of differing relationships, nPCD measures the proportion of differing relationships among those present in at least one tree.

### Simulation Data

Synthetic datasets were generated using SimSCSnTree [27] and under two simulation tracks reflecting distinct sequencing protocols: an SNV-focused track mimicking MDA-based sequencing and a CNA-focused track mimicking DOP-PCR-based sequencing. For each track, a clonal phylogeny was first constructed using a Beta splitting model implemented in `gen_tree.py`:

~~~
python gen_tree.py -F 16 -B 0.3 -o tree.tsv
~~~

where `-F` specifies the number of leaves (clones) and `-B` controls the Beta splitting parameter *β*. The SNV-focused track uses *β* = 0.3, producing imbalanced clonal structures that reflect the typical dominance of one or a few major clones in tumor evolution. The CNA-focused track uses *β* = 0.6, producing more balanced clonal structures consistent with the broader clonal diversity captured by whole-genome coverage approaches.

At each internal node with interval [*a, b*], a splitting proportion *B*_*j*_ was drawn from a Beta distribution to partition the node into two children with intervals:

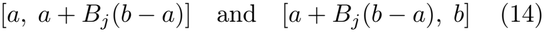

where the interval width reflects clone size.

Given the tree, SNV and CNA profiles were simulated along the branches. Cells were assigned to leaves proportionally to clone size. Tree edges were partitioned into SNV-only, CNA-only, and joint SNV+CNA edges, with the number of mutations allocated to each edge proportionally to branch length. CNAs were simulated as random amplifications or deletions over contiguous genomic regions and propagated to descendant clones, while SNVs were placed at randomly sampled genomic positions. For each cell, CNA read counts were simulated by scaling true copy numbers with Gaussian noise.

A ground truth genotype matrix was then constructed by propagating mutations from the tree to each cell according to their clone assignment. Sequencing noise was further introduced through false positive rate *p*_fp_, false negative rate *p*_fn_, and missing rate *p*_miss_ to construct the observed genotype matrix:

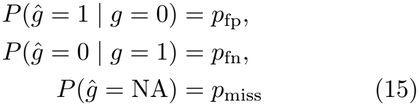

For both SNV-focused and CNA-focused tracks, datasets were simulated with various parameters systematically varied to assess tool robustness across different experimental conditions (Table 2). Each parameter setting was repeated across 5 independent replicates.

### Real Datasets

#### Metastatic colorectal cancer

Leung et al. [28] profiled primary colon tumors and matched liver metastases from two patients with metastatic colorectal cancer (CRC). Single nuclei were isolated by fluorescence-activated cell sorting (FACS). SNV profiles were obtained through multiple displacement amplification (MDA) followed by targeted sequencing of a 1,000-gene cancer panel (T1000), whereas copy-number profiles were obtained from separate sets of nuclei using degenerate oligonucleotide-primed PCR (DOP-PCR)-based single-nucleus sequencing. The SNV genotype matrices used in our benchmark were digitized from the hierarchically clustered heatmaps reported in the original study, comprising 66 cells and 16 SNVs for CRC1 and 67 cells and 30 SNVs for CRC2. The corresponding cell groupings reported in the original study were used as reference clusterings.

#### Childhood acute lymphoblastic leukemia

Gawad et al. [16] investigated the clonal origins of childhood acute lymphoblastic leukemia (ALL) using targeted sequencing of 1,479 single cells from bone marrow samples of six patients. Genomic variants were first identified through paired tumor–normal bulk exome sequencing. Individual cells were then isolated and amplified using a microfluidic system, followed by targeted resequencing of SNVs, deletions, and immunoglobulin heavy-chain sequences. We analyzed SNV genotype matrices from all six patients (Pat1–Pat6), containing 111, 115, 150, 143, 96, and 146 cells and 20, 16, 49, 78, 105, and 10 SNVs, respectively. These datasets have also been examined in previous phylogenetic studies [12, 30].

Following the statistical modeling approach of Gawad et al., we fitted binary finite-mixture models to the SNV genotype matrices using the R package `flexmix` [43], with model parameters estimated by expectation–maximization. Model selection was guided by the Akaike and Bayesian information criteria (AIC and BIC), resulting in 4, 4, 5, 4, 4, and 2 clusters for Pat1–Pat6, respectively. The resulting cell assignments were used as model-based reference clusterings rather than directly adopting the assignments from the original study.

For all eight tumor datasets, ARI and V-measure were used to quantify agreement between inferred and reference cell assignments.

## Authors’ contributions

W.Y., K.T., and X.M.Z. designed the benchmarking framework. W.Y. and K.T. implemented the framework, performed the analyses, and wrote the manuscript. L.Z. provided guidance on data preparation and benchmarking procedures. All authors reviewed and approved the manuscript.

## Data and code availability

Software versions, code repositories, and data sources used in this benchmark are listed in Table 3. The benchmarking workflow is available at https://github.com/maiziezhoulab/BenchmarkClustering_Tree_scDNAseq.

**Table 3:** Software versions and data availability. Software versions or commit identifiers, public code repositories, simulation frameworks, and sequencing data sources used in this benchmark.

| **Resource** | **Version** | **URL** |
|---|---|---|
| **Benchmarked methods** |  |  |
| SCG | 0.3.1 | https://github.com/Roth-Lab/scg |
| BnpC | v1.0 | https://github.com/cbg-ethz/BnpC |
| SCClone | v1.0 | https://github.com/qasimyu/scclone |
| SBMClone | commit 6e962f1 | https://github.com/raphael-group/SBMClone |
| SCITE | commit 2016b31 | https://github.com/cbg-ethz/SCITE |
| SiFit | commit 9dc3774 | https://github.com/KChen-lab/SiFit |
| SiCloneFit | commit 7492d9c | https://bitbucket.org/hamimzafar/siclonefit |
| COMPASS | v1.1.1 | https://github.com/cbg-ethz/COMPASS |
| SCsnvcna | commit 3824bf4 | https://github.com/compbio-mallory/SCsnvcna |
| **Simulation frameworks** |  |  |
| SimSCSnTree | commit 08747dc | https://github.com/compbiofan/SimSCSnTree |
| **Real datasets** |  |  |
| CRC1 and CRC2 | – | https://www.ncbi.nlm.nih.gov/sra/?term=SRP074289 |
| Pat1 – Pat6 | – | https://www.ncbi.nlm.nih.gov/sra/?term=SRP044380https://github.com/lianchye/Clonal_Analysis |
| **Benchmarking and evaluation resources** |  |  |
| clusteringBenchmark | – | https://github.com/compbiofan/clusteringBenchmark |
| CASet and DISC | commit 01714b9 | https://bitbucket.org/oesperlab/stereodist |
| This benchmark | – | https://github.com/maiziezhoulab/BenchmarkClustering_Tree_scDNAseq |

## Acknowledgements

Phylogenetic tree illustrations were created with BioRender.com. ChatGPT (OpenAI) was used to assist with language editing and the preparation of a schematic illustrating the analysis pipeline. The schematic is intended solely to describe the workflow and does not present experimental results. All computational experiments, data analyses, and scientific interpretations were conducted by the authors.

## Additional Files

**Additional file 1: Supplementary Information**.

Supplementary methods, figures, and tables supporting the benchmarking analyses.

## References

[1] Peter C. Nowell. “The clonal evolution of tumor cell populations”. In: Science 194.4260 (1976), pp. 23–28. doi: 10.1126/science.959840.

[2] Mel Greaves and Carlo C. Maley. “Clonal evolution in cancer”. In: Nature 481.7381 (2012), pp. 306–313. doi: 10.1038/nature10762.

[3] Russell Schwartz and Alejandro A. Schäffer. “The evolution of tumour phylogenetics: principles and practice”. In: Nature Reviews Genetics 18.4 (2017), pp. 213–229. doi: 10.1038/nrg.2016.170.

[4] Andrew Erickson et al. “Spatially resolved clonal copy number alterations in benign and malignant tissue”. In: Nature 608.7922 (2022), pp. 360–367. doi: 10.1038/s41586-022-05023-2.

[5] Rebecca A. Burrell et al. “The causes and consequences of genetic heterogeneity in cancer evolution”. In: Nature 501.7467 (2013), pp. 338–345. doi: 10.1038/nature12625.

[6] Dan A. Landau et al. “Evolution and impact of subclonal mutations in chronic lymphocytic leukemia”. In: Cell 152.4 (2013), pp. 714–726. doi: 10.1016/j.cell.2013.01.019.

[7] Charles Gawad, Winston Koh, and Stephen R. Quake. “Single-cell genome sequencing: current state of the science”. In: Nature Reviews Genetics 17.3 (2016), pp. 175–188. doi: 10.1038/nrg.2015.16.

[8] Nicholas Navin et al. “Tumour evolution inferred by single-cell sequencing”. In: Nature 472.7341 (2011), pp. 90–94. doi: 10.1038/nature09807.

[9] Nicholas McGranahan and Charles Swanton. “Clonal heterogeneity and tumor evolution: past, present, and the future”. In: Cell 168.4 (2017), pp. 613–628. doi: 10.1016/j.cell.2017.01.018.

[10] Yong Wang et al. “Clonal evolution in breast cancer revealed by single nucleus genome sequencing”. In: Nature 512.7513 (2014), pp. 155–160. doi: 10.1038/nature13600.

[11] Etienne Sollier et al. “COMPASS: joint copy number and mutation phylogeny reconstruction from amplicon single-cell sequencing data”. In: Nature Communications 14 (2023), p. 4921. doi: 10.1038/s41467-023-40378-8.

[12] Jack Kuipers et al. “Single-cell sequencing data reveal widespread recurrence and loss of mutational hits in the life histories of tumors”. In: Genome Research 27.11 (2017), pp. 1885–1894. doi: 10.1101/gr.220707.117.

[13] Xian F. Mallory et al. “Methods for copy number aberration detection from single-cell DNA-sequencing data”. In: Genome Biology 21.1 (2020), p. 208. doi: 10.1186/s13059-020-02119-8.

[14] Liting Zhang et al. “Integrating SNVs and CNAs on a phylogenetic tree from single-cell DNA sequencing data”. In: Genome Research 33.11 (2023), pp. 2002–2017. doi: 10.1101/gr.277249.122.

[15] Lei Huang et al. “Single-cell whole-genome amplification and sequencing: methodology and applications”. In: Annual Review of Genomics and Human Genetics 16.1 (2015), pp. 79–102. doi: 10.1146/annurev-genom-090413-025352.

[16] Charles Gawad, Winston Koh, and Stephen R. Quake. “Dissecting the clonal origins of childhood acute lymphoblastic leukemia by single-cell genomics”. In: Proceedings of the National Academy of Sciences 111.50 (2014), pp. 17947–17952. doi: 10.1073/pnas.1420822111.

[17] Zhenhua Yu, Fang Du, and Lijuan Song. “SCClone: accurate clustering of tumor single-cell DNA sequencing data”. In: Frontiers in Genetics 13 (2022), p. 823941. doi: 10.3389/fgene.2022.823941.

[18] Hamim Zafar et al. “SiCloneFit: Bayesian inference of population structure, genotype, and phylogeny of tumor clones from single-cell genome sequencing data”. In: Genome Research 29.11 (2019), pp. 1847–1859. doi: 10.1101/gr.243121.118.

[19] Hamim Zafar et al. “SiFit: inferring tumor trees from single-cell sequencing data under finitesites models”. In: Genome Biology 18.1 (2017), p. 178. doi: 10.1186/s13059-017-1311-2.

[20] Nico Borgsmüller et al. “BnpC: Bayesian non-parametric clustering of single-cell mutation profiles”. In: Bioinformatics 36.19 (2020), pp. 4854–4859. doi: 10.1093/bioinformatics/btaa599.

[21] Andrew Roth et al. “Clonal genotype and population structure inference from single-cell tumor sequencing”. In: Nature Methods 13.7 (2016), pp. 573–576. doi: 10.1038/nmeth.3867.

[22] Matthew A. Myers, Simone Zaccaria, and Benjamin J. Raphael. “Identifying tumor clones in sparse single-cell mutation data”. In: Bioinformatics 36.Supplement_1 (2020), pp. i186–i193. doi: 10.1093/bioinformatics/btaa449.

[23] Katharina Jahn, Jack Kuipers, and Niko Beerenwinkel. “Tree inference for single-cell data”. In: Genome Biology 17 (2016), p. 86. doi: 10.1186/s13059-016-0936-x.

[24] Rituparna Khan and Xian Mallory. “Assessing the performance of methods for cell clustering from single-cell DNA sequencing data”. In: PLOS Computational Biology 19.10 (2023), e1010480. doi: 10.1371/journal.pcbi.1010480.

[25] Christopher D. Steele et al. “Signatures of copy number alterations in human cancer”. In: Nature 606.7916 (2022), pp. 984–991. doi: 10.1038/s41586-022-04738-6.

[26] Ruli Gao et al. “Punctuated copy number evolution and clonal stasis in triple-negative breast cancer”. In: Nature Genetics 48.10 (2016), pp. 1119–1130. doi: 10.1038/ng.3641.

[27] Xian Fan Mallory and Luay Nakhleh. “Sim-SCSnTree: a simulator of single-cell DNA sequencing data”. In: Bioinformatics 38.10 (2022), pp. 2912–2914. doi: 10.1093/bioinformatics/btac169.

[28] Marco L Leung et al. “Single-cell DNA sequencing reveals a late-dissemination model in metastatic colorectal cancer”. In: Genome Research 27.8 (2017), pp. 1287–1299. doi: 10.1101/gr.209973.116.

[29] Eric R Fearon and Bert Vogelstein. “A genetic model for colorectal tumorigenesis”. In: Cell 61.5 (1990), pp. 759–767. doi: 10.1016/0092-8674(90)90186-I.

[30] Salem Malikic et al. “Integrative inference of subclonal tumour evolution from single-cell and bulk sequencing data”. In: Nature Communications 10.1 (2019), p. 2750. doi: 10.1038/s41467-019-10737-5.

[31] Alexey Kozlov et al. “CellPhy: accurate and fast probabilistic inference of single-cell phylogenies from scDNA-seq data”. In: Genome Biology 23 (2022), p. 37. doi: 10.1186/s13059-021-02583-w.

[32] Adriana Salcedo, Maxime Tarabichi, Andrew Buchanan, et al. “Crowd-sourced benchmarking of single-sample tumor subclonal reconstruction”. In: Nature Biotechnology 43 (2025), pp. 581–592. doi: 10.1038/s41587-024-02250-y.

[33] Chenghan Jiang et al. “Computational strategies in tumor phylogenetics: evaluating multimodal integration and methodological trade-offs across study designs”. In: Bioinformatics Advances 5.1 (2025), vbaf242. doi: 10.1093/bioadv/vbaf242.

[34] Xikang Feng et al. “Benchmarking of haplotype- and clone-specific detection callers of complex copy number alterations in single-cell DNA sequencing with HCDSIM and HCBench”. In: Genome Biology (2026). Published online November 23, 2026. doi: 10.1186/s13059-026-04358-7.

[35] Gryte Satas et al. “SCARLET: Single-cell tumor phylogeny inference with copy-number constrained mutation losses”. In: Cell Systems 10.4 (2020), 323–332.e8. doi: 10.1016/j.cels.2020.04.001.

[36] David Lähnemann et al. “Eleven grand challenges in single-cell data science”. In: Genome Biology 21 (2020), p. 31. doi: 10.1186/s13059-020-1926-6.

[37] Palash Sashittal et al. “ConDoR: tumor phylogeny inference with a copy-number constrained mutation loss model”. In: Genome Biology 24 (2023), p. 272. doi: 10.1186/s13059-023-03106-5.

[38] Ziwei Chen et al. “BiTSC2: Bayesian inference of tumor clonal tree by joint analysis of single-cell SNV and CNA data”. In: Briefings in Bioinformatics 23.3 (2022), bbac092. doi: 10.1093/bib/bbac092.

[39] Lawrence Hubert and Phipps Arabie. “Comparing partitions”. In: Journal of Classification 2.1 (1985), pp. 193–218. doi: 10.1007/BF01908075.

[40] Andrew Rosenberg and Julia Hirschberg. “V-measure: a conditional entropy-based external cluster evaluation measure”. In: Proceedings of the 2007 Joint Conference on Empirical Methods in Natural Language Processing and Computational Natural Language Learning (EMNLP-CoNLL). 2007, pp. 410–420.

[41] Zach DiNardo et al. “Distance measures for tumor evolutionary trees”. In: Bioinformatics 36.7 (2020), pp. 2090–2097. doi: 10.1093/bioinformatics/btz869.

[42] Kiya Govek et al. “GraPhyC: Using Consensus to Infer Tumor Evolution”. In: IEEE/ACM Transactions on Computational Biology and Bioinformatics 19.1 (2022), pp. 465–478. doi: 10.1109/TCBB.2020.3029689.

[43] Friedrich Leisch. “FlexMix: A general framework for finite mixture models and latent class regression in R”. In: Journal of Statistical Software 11.8 (2004), pp. 1–18. doi: 10.18637/jss.v011.i08.

