## Supplementary Information for "Capabilities and limitations of methods for clonal and phylogenetic inference from single-cell DNA sequencing data"

#### 1 Supplementary Methods

##### 1.1 Method-specific inputs

Let $D$ denote the simulated cell-by-mutation genotype matrix, with entries of 0, 1, and 3 representing mutation absence, presence, and missingness, respectively.

***SNV-based methods.*** For BnpC, SCITE, SiFit, and SiCloneFit, $D$ was transposed into a mutation-by-cell matrix. Cell and mutation identifiers were additionally generated for SiFit and SiCloneFit. SCClone used the original cell-by-mutation orientation. For SCG, cell identifiers and mutation headers were added, and the resulting matrix was compressed in gzip format. For SBMClone, each nonzero mutation observation ($D_{ij} = 1$) was converted into a zero-based cell–mutation index pair. Consequently, entries of 0 and 3 were not distinguished in the SBMClone input.

***COMPASS.*** Allelic read counts were simulated using a beta-binomial model. Let $k_{ij}$ and $l_{ij}$ denote the reference and alternative allele copy numbers, respectively, for mutation locus $j$ in cell $i$. The expected alternative allele frequency was calculated as

$$f_{ij} = \frac{l_{ij}}{k_{ij} + l_{ij}}(1 - \epsilon_2) + \frac{k_{ij}}{k_{ij} + l_{ij}}\epsilon_1, \tag{1}$$

where $\epsilon_1$ and $\epsilon_2$ denote the reference-to-alternative and alternative-to-reference sequencing error probabilities, respectively.

Given the total read depth $N_{ij}$, the alternative read count $a_{ij}$ was sampled from

$$a_{ij} \sim \text{BetaBinomial}\left(N_{ij}, \omega f_{ij}, \omega(1 - f_{ij})\right), \tag{2}$$

where $\omega$ controls allelic read count dispersion. The reference read count was obtained as $r_{ij} = N_{ij} - a_{ij}$.

The allelic read counts and corresponding region identifiers were recorded in the `variants.csv` file, while regional read counts were recorded in the `regions.csv` file.

***SCsnvcna.*** The observed genotype matrix was provided in its cell-by-mutation orientation. The CNA tree input specifies child and parent node identifiers, edge identifiers, branch lengths, cellular prevalence, and leaf status. Potential mutation losses are represented as edge–SNV pairs indicating where an SNV may be lost based on overlapping copy-number deletions.

The input formats are summarized in Supplementary Table S1.

#### 1.2 Post-processing procedures for genotype matrices

All genotype matrices were standardized to a common cell-by-mutation orientation. For BnpC, SCG, SCClone, and SCITE, we adapted the post-processing procedures of Khan and Mallory [1].

***BnpC.*** The inferred genotype matrix was obtained by removing the row identifiers from `genotypes_posterior_mean.tsv` and transposing the matrix.

***SCG.*** Cell assignments were obtained from `cluster_posteriors.tsv.gz` by selecting the cluster with the highest posterior probability for each cell. Cluster genotypes were obtained from `genotype_posteriors.tsv.gz` by selecting the genotype state with the highest posterior probability at each locus. Ties were resolved, when possible, by voting across the input genotypes of cells assigned to the corresponding cluster. The inferred cluster genotypes were then mapped to individual cells.

***SCClone.*** Each cell in `data.cell_assignment` was assigned the genotype profile of its corresponding clone in `data.clone_genotypes`.

***SCITE.*** Cell attachment edges were extracted from the Graphviz output. Cells attached to the same mutation node were grouped together, and a consensus genotype was obtained at each mutation locus by voting across the input genotypes of cells within the group. The consensus profile was assigned to all cells in that group.

***SiFit.*** Cell-level genotype profiles were obtained using the genotype reconstruction procedure of SiFit based on its inferred cell lineage tree.

***SiCloneFit.*** Cell-level genotype profiles were obtained by assigning each cell the inferred genotype of its corresponding clone.

***SBMClone.*** Cell block assignments were extracted from `cluster-assignments.txt` for clustering evaluation. Genotype recovery was not evaluated for SBMClone.

***COMPASS.*** Cell-to-node assignments from `cellAssignments.tsv` were mapped to the corresponding node genotype profiles in `nodes_genotypes.tsv`.

***SCsnvcna.*** The inferred binary genotype matrix was extracted directly from the `.G` output file.

#### 1.3 Post-processing procedures for phylogenetic trees

***Mutation placement.*** For SCITE, cell attachment edges were removed from the Graphviz output. For SiFit and SiCloneFit, each mutation was assigned to the lowest common ancestor (LCA) of its carrier cells in the inferred cell tree. Mutations without identified carrier cells were skipped. For COMPASS, mutation acquisitions at node $v$ were identified as

$$L(v) = G(v) \setminus G(\mathrm{pa}(v)),$$

where $G(v)$ denotes the set of mutations present in clone $v$. For SCsnvcna, mutation placements were extracted from the `.snv` file and mapped to the corresponding nodes in the annotated Newick tree.

***CASet and DISC.*** For SiFit and SiCloneFit, LCA placements were determined using the input genotype matrix. Mutations assigned to the same node in SiFit, SiCloneFit, and SCsnvcna were arranged sequentially in ascending order of mutation indices, with descendant branches attached to the last mutation in the sequence. Mutation groups in the ground truth and COMPASS trees were retained. Nodes without SNV labels were contracted, and mutation identifiers were standardized across trees. The same converted Newick trees were supplied to the reference implementations of CASet and DISC.

***nPCD.*** For SiFit and SiCloneFit, mutations assigned to the same LCA node were retained as a group, and each mutation-bearing node was connected to its nearest mutation-bearing ancestor. For multi-labeled trees, mutation groups and parent–child connections were extracted directly from the tree structure. SCITE retained its original single-mutation nodes.

#### 1.4 Radar plot normalization

Each radar plot panel corresponds to one simulation condition and displays several metrics as axes on a shared radial scale, even though the underlying metrics differ in units and range (e.g., seconds, gigabytes, bounded accuracy-type scores, and tree-distance scores). To make the axes comparable within a panel, each axis was normalized independently using only the tools with a reported value for that condition, so that a vertex farther from the centre always indicates better relative performance on that axis, regardless of whether the underlying metric is better when higher (e.g., Accuracy) or lower (e.g., running time).

Two normalization rules were applied, depending on the metric. Let $x_1, \ldots, x_n$ denote the raw values of the $n$ tools with a reported value for the metric in a given panel, and let $r_{\text{floor}} = 0.15$.

***Min–max normalization.*** Accuracy, Sensitivity, and Specificity (genotype imputation radars) and V-measure and ARI (clustering radar plots) were min–max normalized against the actual spread of values among the tools present in the panel:

$$r_i = \begin{cases} r_{\text{floor}} + (1 - r_{\text{floor}}) \dfrac{x_i - \min_j x_j}{\max_j x_j - \min_j x_j}, & \max_j x_j - \min_j x_j > 0, \\ 1, & \max_j x_j = \min_j x_j. \end{cases}$$

Larger raw values received larger $r_i$ (outer edge).

***Rank normalization.*** Running time, CPU time, and Peak memory usage, and additionally CASet, DISC and nPCD (tree-comparison radars), were rank-normalized rather than min–max normalized. Raw values for these metrics were often tightly clustered across tools, so a min–max scale would place most tools on top of one another; ranking instead guarantees every tool a distinct, evenly spaced position regardless of how close the underlying raw magnitudes are. Within each panel, tools were ranked by raw value (ties received the average of the tied ranks), with the smallest raw value – the fastest running/CPU time, the least peak memory, or the smallest CASet/DISC distance – assigned the highest rank $n$:

$$r_i = r_{\text{floor}} + (1 - r_{\text{floor}}) \, \frac{\text{rank}_i - 1}{n - 1}, \qquad n > 1,$$

with $r_i = r_{\text{floor}}$ when only one tool had a reported value for that metric in the panel ($n = 1$).

For both rules, the floor $r_{\text{floor}} = 0.15$ keeps the worst-ranked tool at a visible, distinct point on each axis rather than at the centre of the radar.

### 2 Supplementary Figures

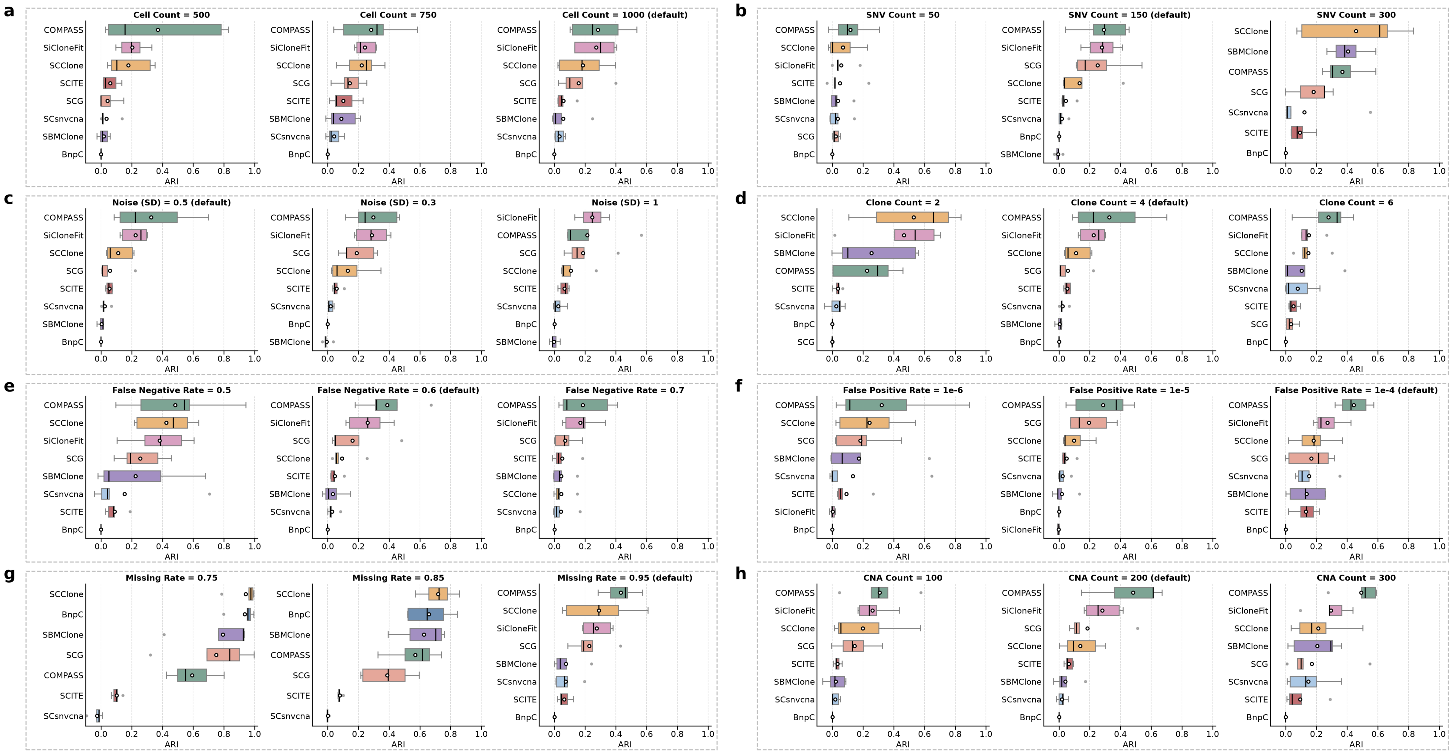


Figure S1: **CNA-focused simulation benchmark: ARI.** Panels a–h show cell count, SNV count, noise standard deviation, clone count, false-negative rate, false-positive rate, missing rate, and CNA count, respectively. Settings are indicated above each subplot.

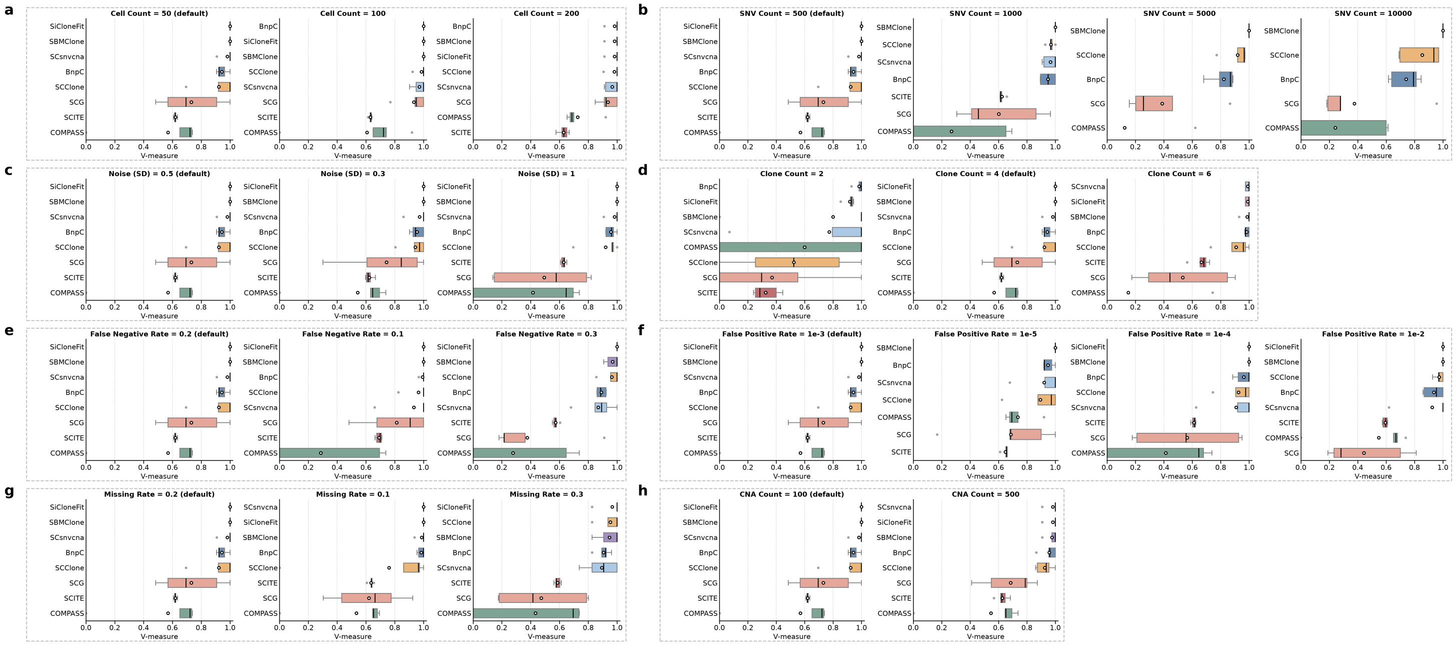



Figure S2: **SNV-focused simulation benchmark: V-measure.** Panels a–h show cell count, SNV count, noise standard deviation, clone count, false-negative rate, false-positive rate, missing rate, and CNA count, respectively. Settings are indicated above each subplot.

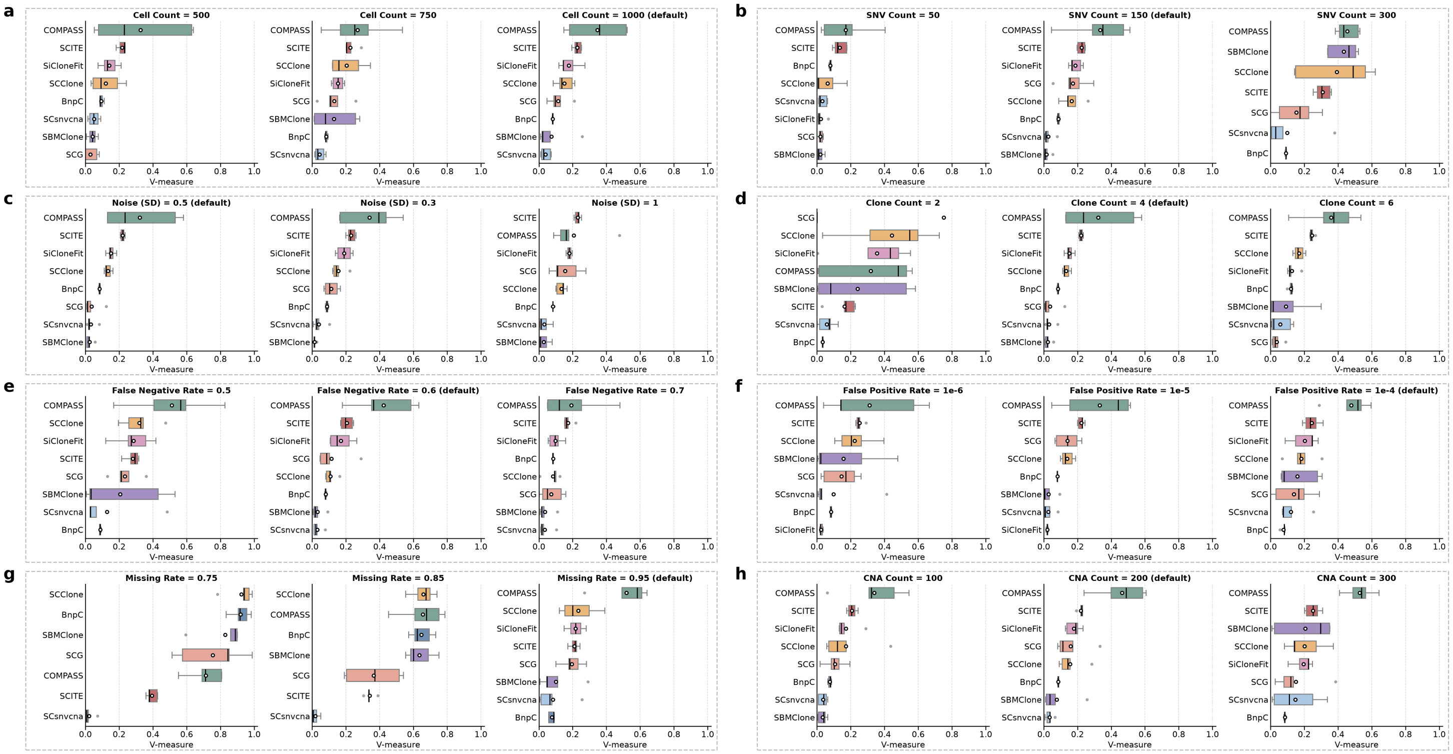


Figure S3: **CNA-focused simulation benchmark: V-measure.** Panels a–h show cell count, SNV count, noise standard deviation, clone count, false-negative rate, false-positive rate, missing rate, and CNA count, respectively. Settings are indicated above each subplot.

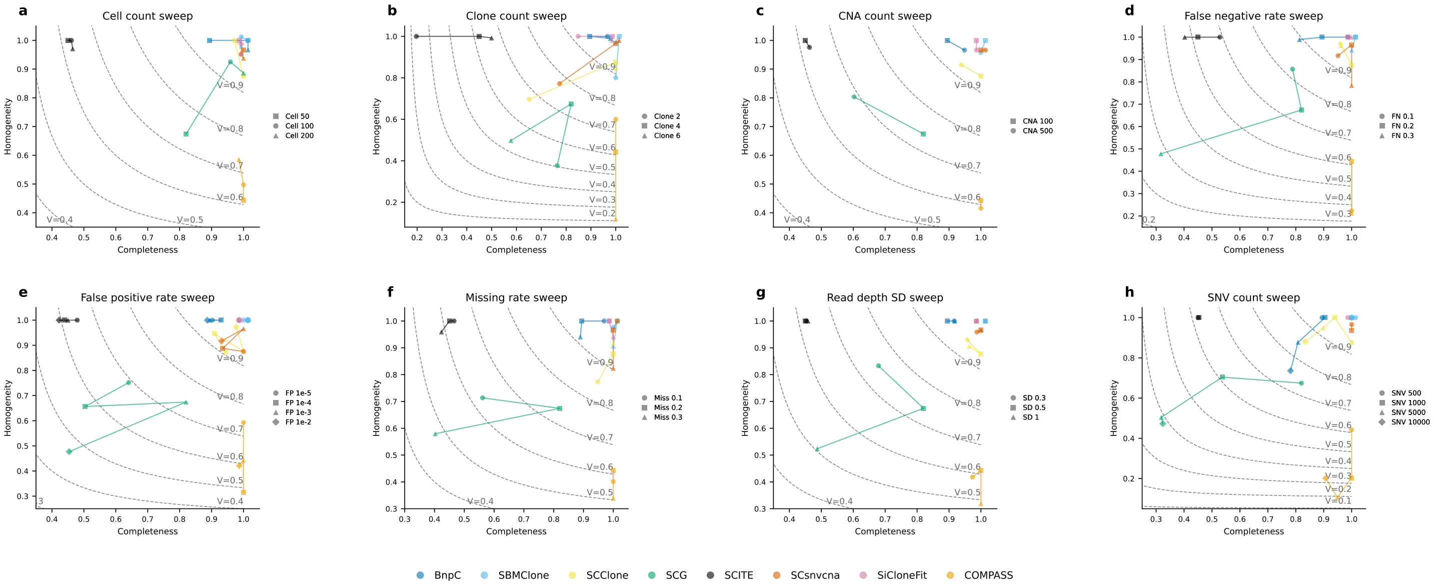


Figure S4: **Homogeneity and completeness in the SNV-focused parameter sweeps.** Panels a–h show cell count, clone count, CNA count, false-negative rate, false-positive rate, missing rate, read-depth standard deviation, and SNV count, respectively. Colors identify methods, and marker shapes identify parameter values. Dashed curves indicate the labelled V-measure levels.

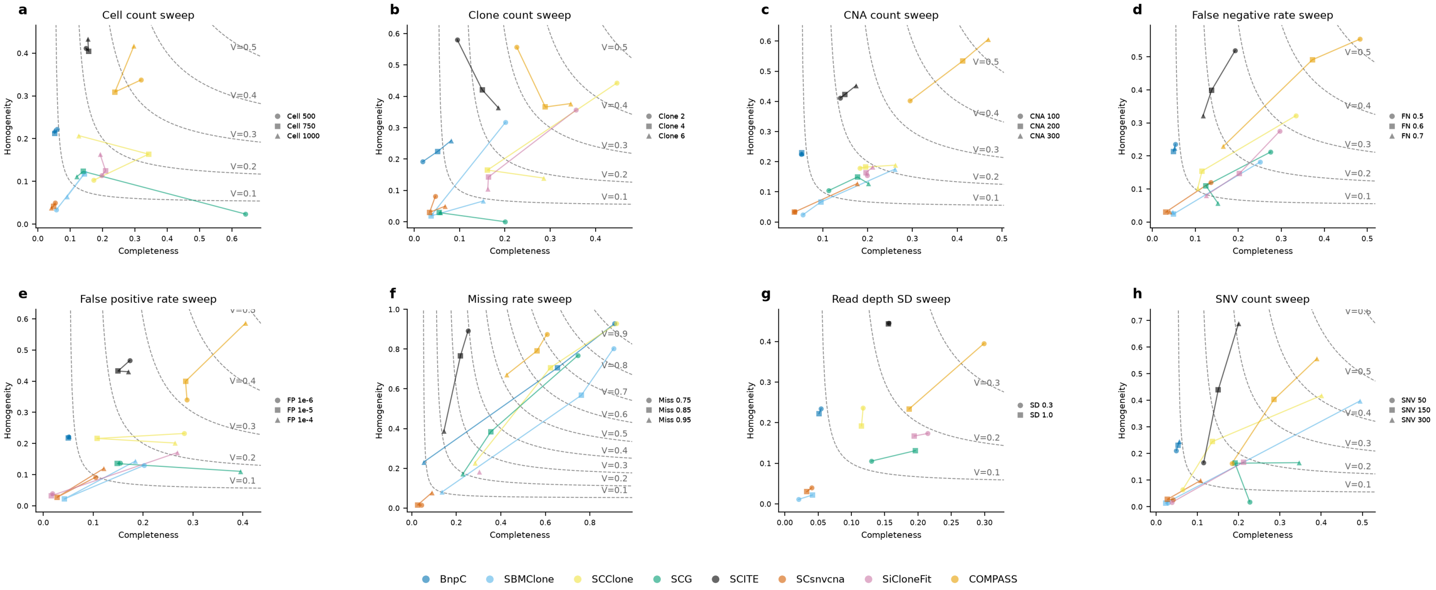


Figure S5: **Homogeneity and completeness in the CNA-focused parameter sweeps.** Panels a–h show cell count, clone count, CNA count, false-negative rate, false-positive rate, missing rate, read-depth standard deviation, and SNV count, respectively. Colors identify methods, and marker shapes identify parameter values. Dashed curves indicate the labelled V-measure levels.

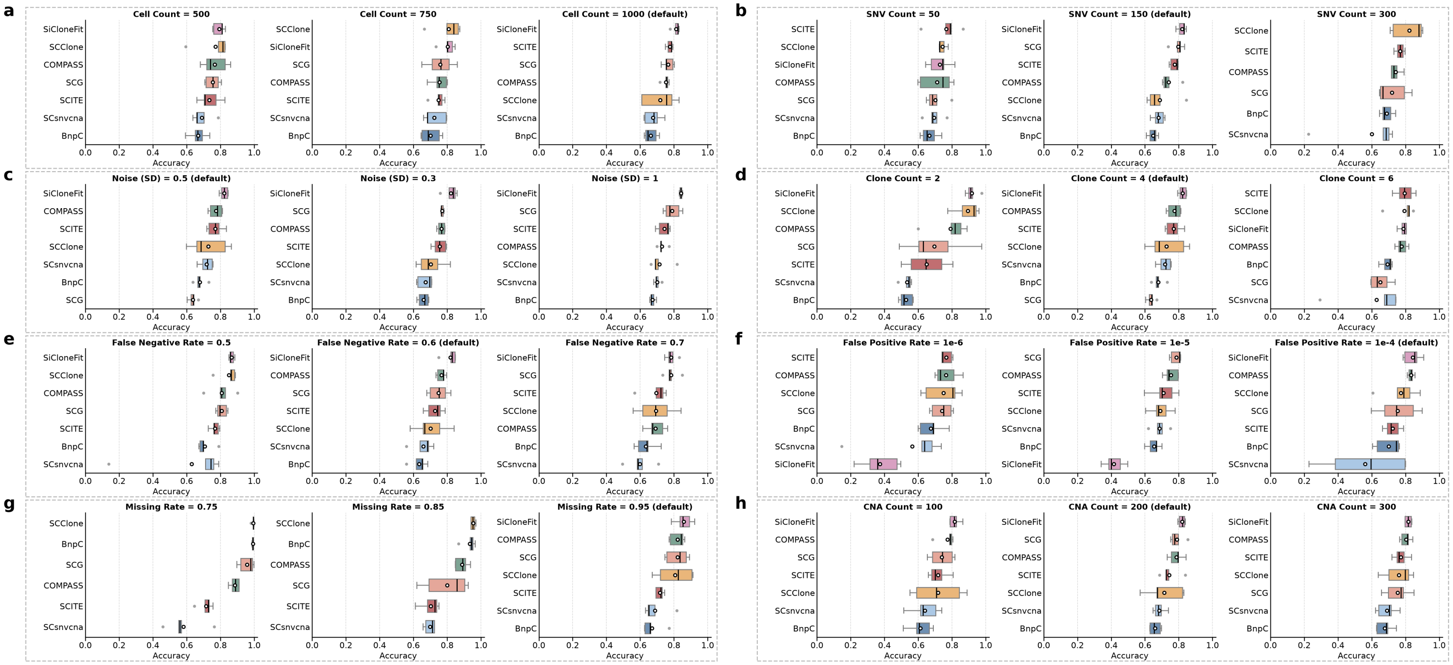


Figure S6: **CNA-focused simulation benchmark: Accuracy.** Panels a–h show cell count, SNV count, noise standard deviation, clone count, false-negative rate, false-positive rate, missing rate, and CNA count, respectively. Settings are indicated above each subplot.

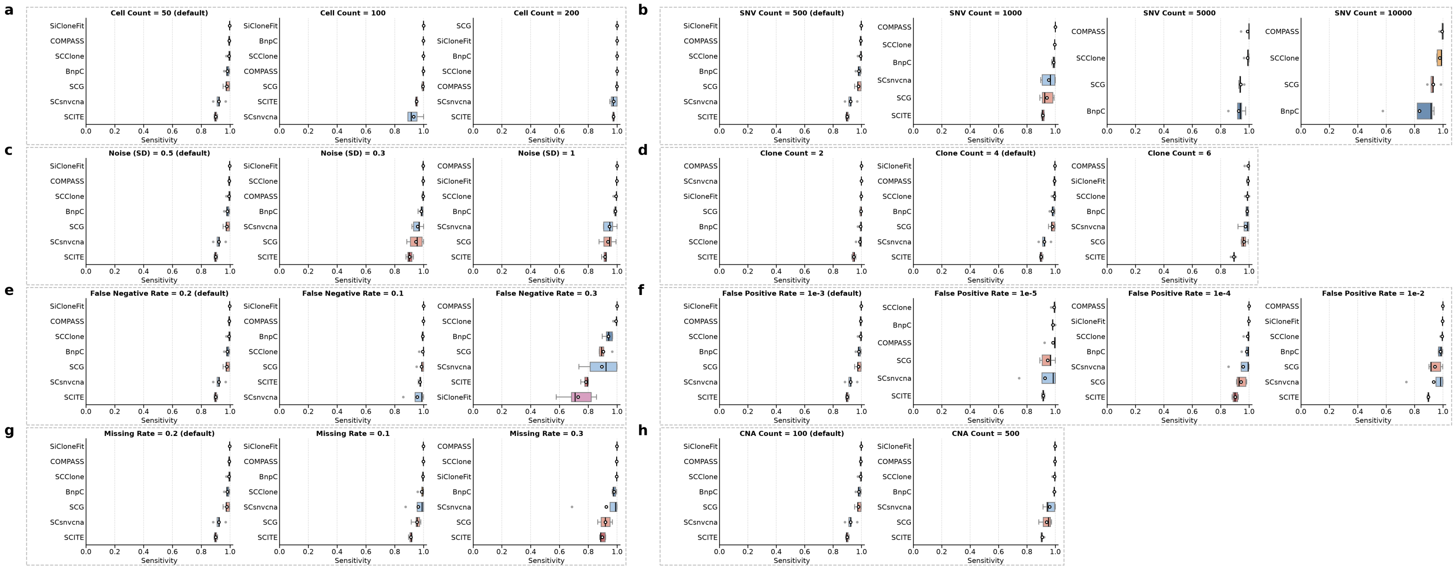


Figure S7: **SNV-focused simulation benchmark: Sensitivity.** Panels a–h show cell count, SNV count, noise standard deviation, clone count, false-negative rate, false-positive rate, missing rate, and CNA count, respectively. Settings are indicated above each subplot.

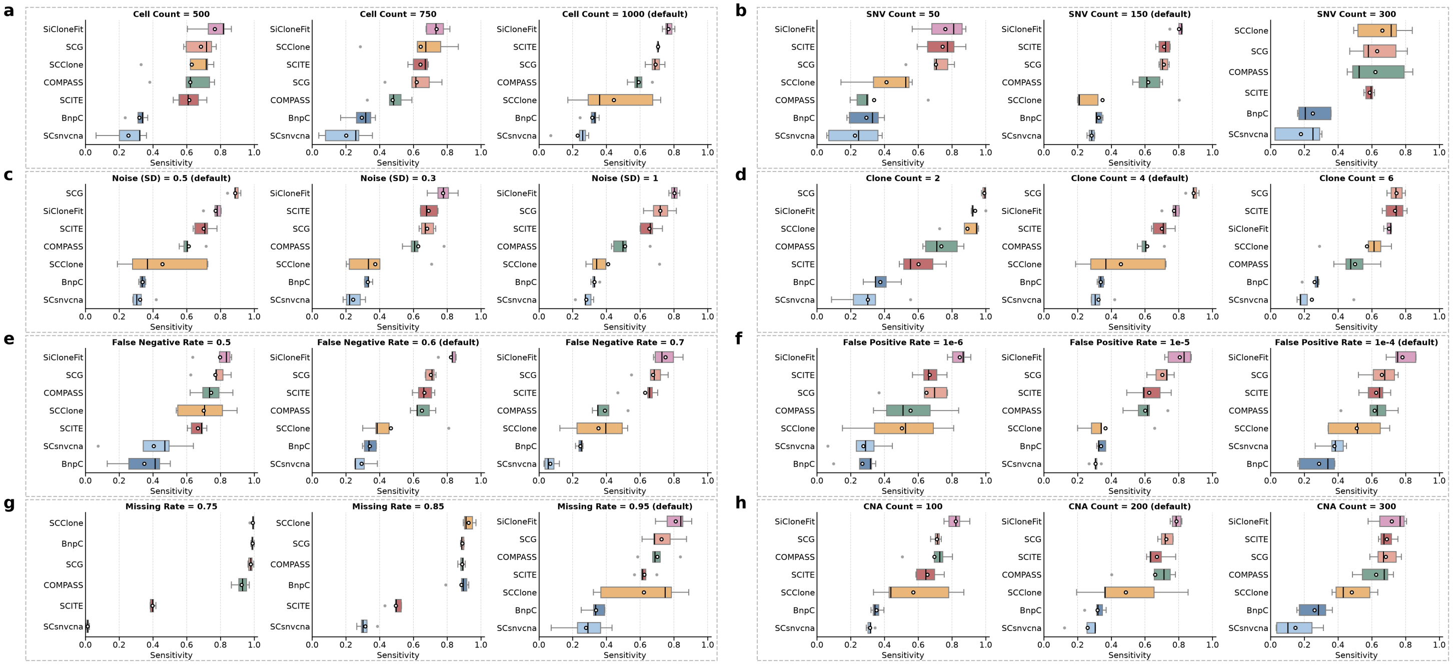


Figure S8: **CNA-focused simulation benchmark: Sensitivity.** Panels a–h show cell count, SNV count, noise standard deviation, clone count, false-negative rate, false-positive rate, missing rate and CNA count, respectively. Settings are indicated above each subplot.

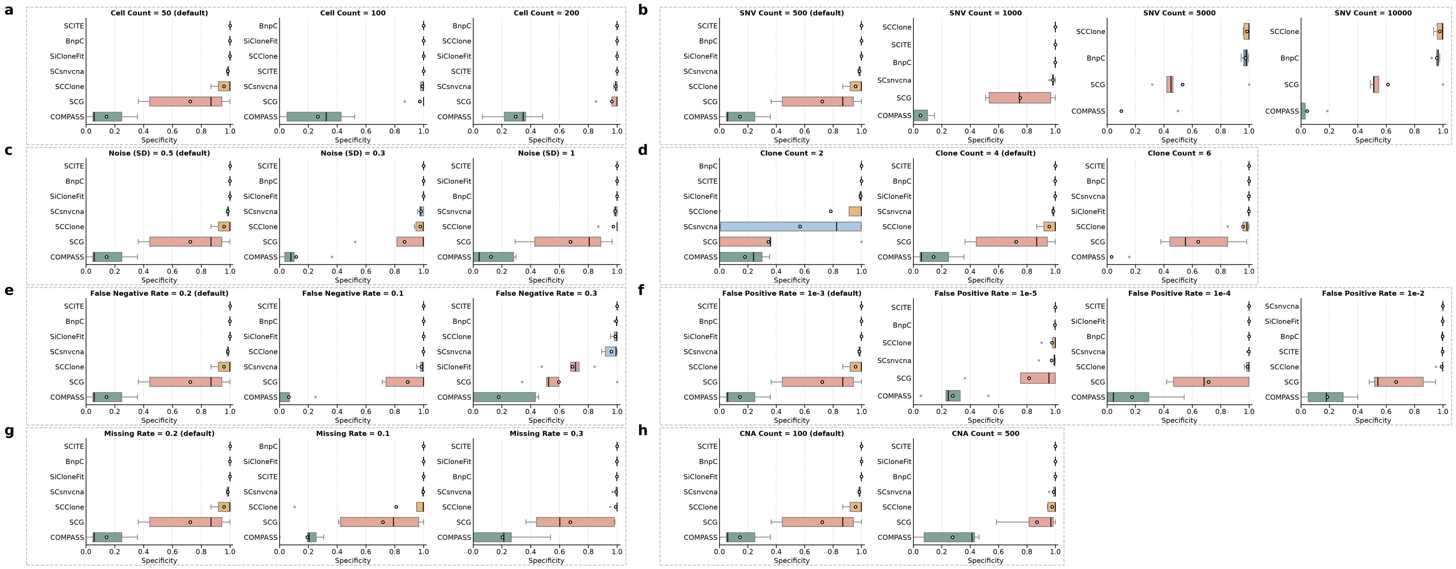


Figure S9: **SNV-focused simulation benchmark: Specificity.** Panels a–h show cell count, SNV count, noise standard deviation, clone count, false-negative rate, false-positive rate, missing rate and CNA count, respectively. Settings are indicated above each subplot.

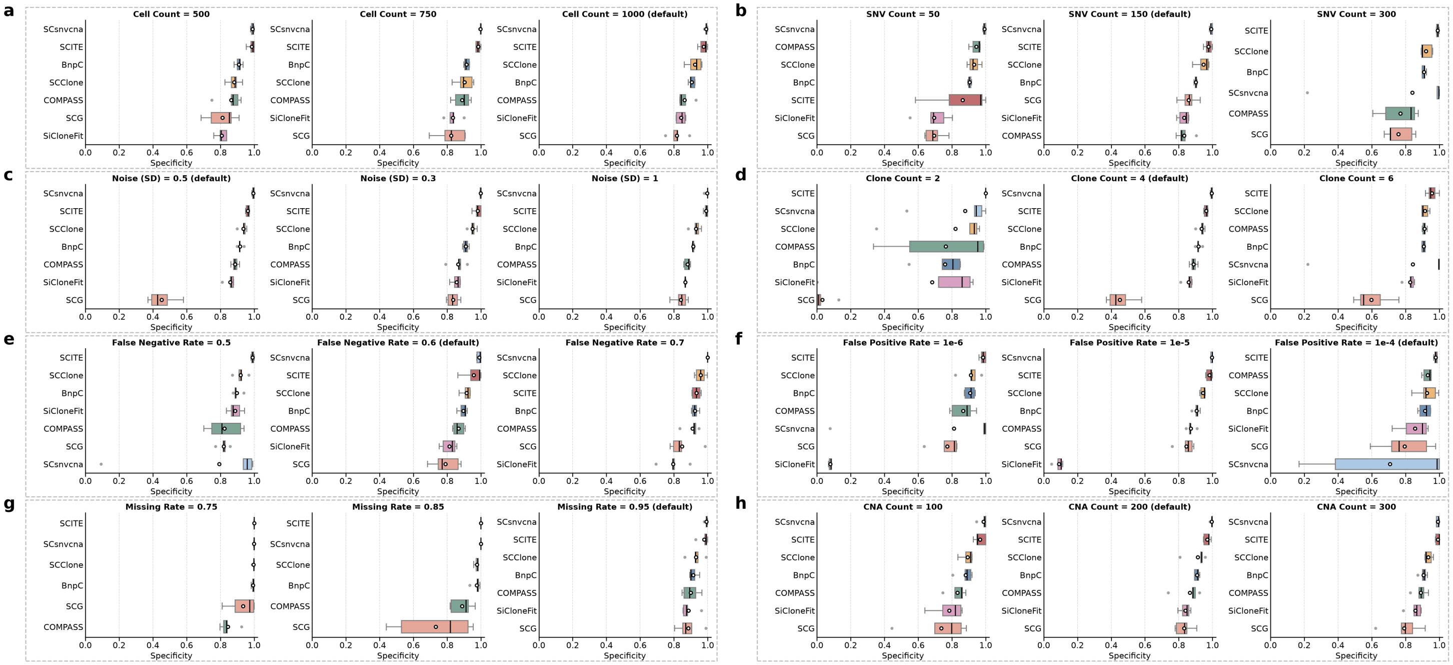



Figure S10: **CNA-focused simulation benchmark: Specificity.** Panels a–h show cell count, SNV count, noise standard deviation, clone count, false-negative rate, false-positive rate, missing rate, and CNA count, respectively. Settings are indicated above each subplot.

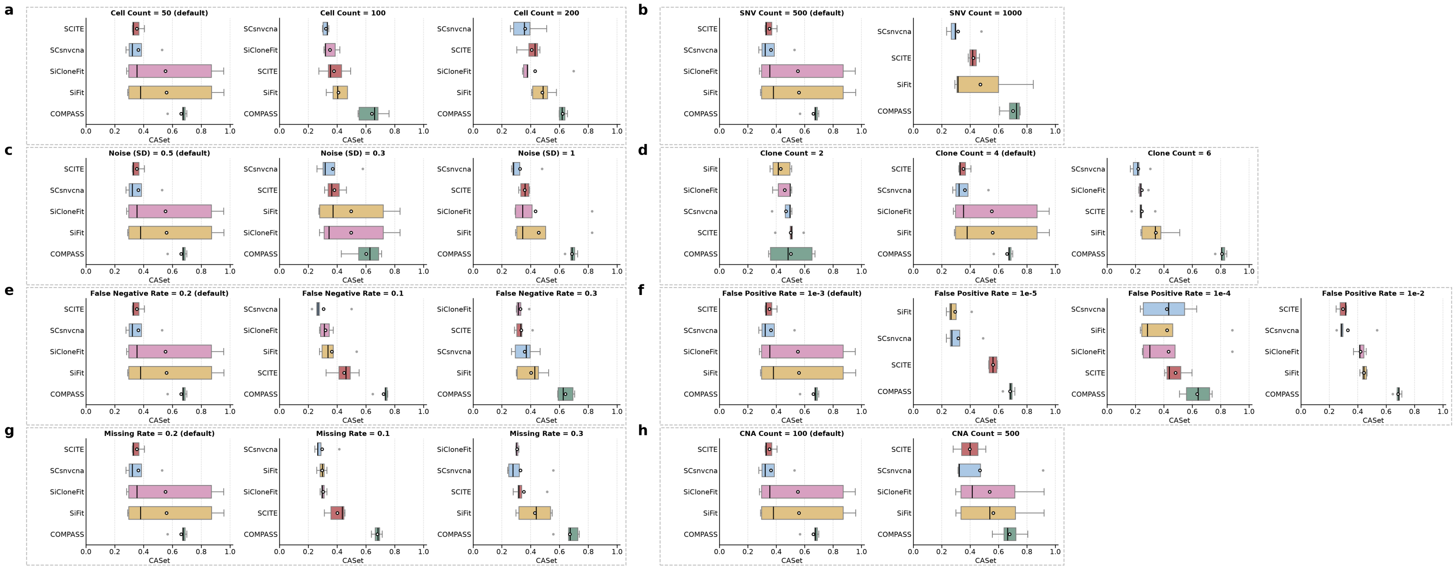


Figure S11: **SNV-focused simulation benchmark: CASet.** Panels a–h show cell count, SNV count, noise standard deviation, clone count, false-negative rate, false-positive rate, missing rate, and CNA count, respectively. CASet/DISC are Jaccard distances in $[0, 1]$ (lower = closer to ground truth).

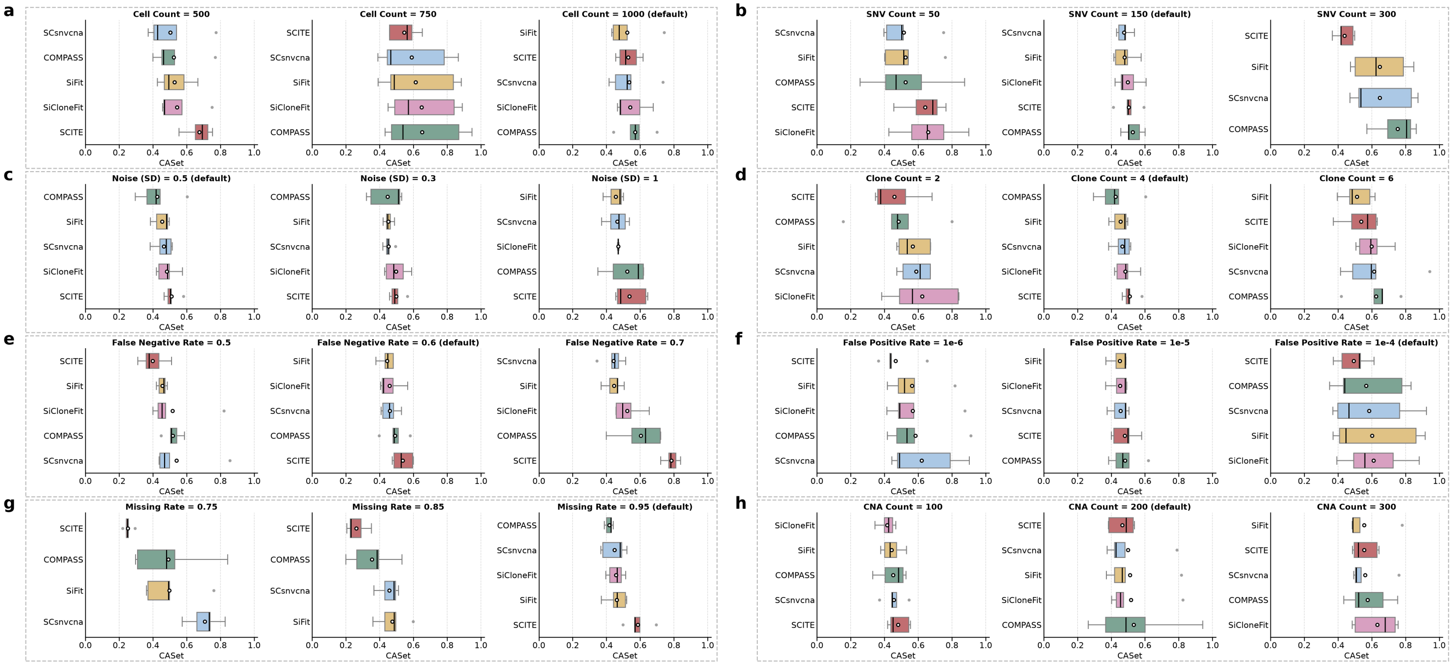


Figure S12: **CNA-focused simulation benchmark: CASet.** Panels a–h show cell count, SNV count, noise standard deviation, clone count, false-negative rate, false-positive rate, missing rate, and CNA count, respectively. CASet/DISC are Jaccard distances in $[0, 1]$ (lower = closer to ground truth).

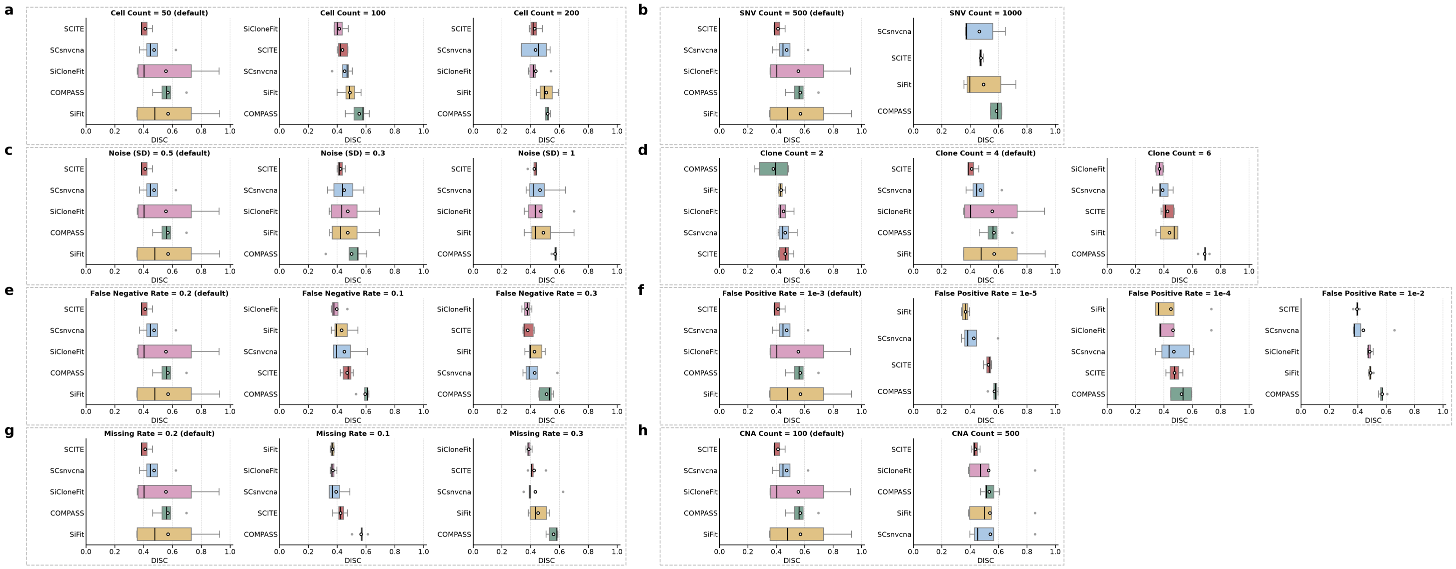


Figure S13: **SNV-focused simulation benchmark: DISC.** Panels a–h show cell count, SNV count, noise standard deviation, clone count, false-negative rate, false-positive rate, missing rate, and CNA count, respectively. CASet/DISC are Jaccard distances in $[0, 1]$ (lower = closer to ground truth).

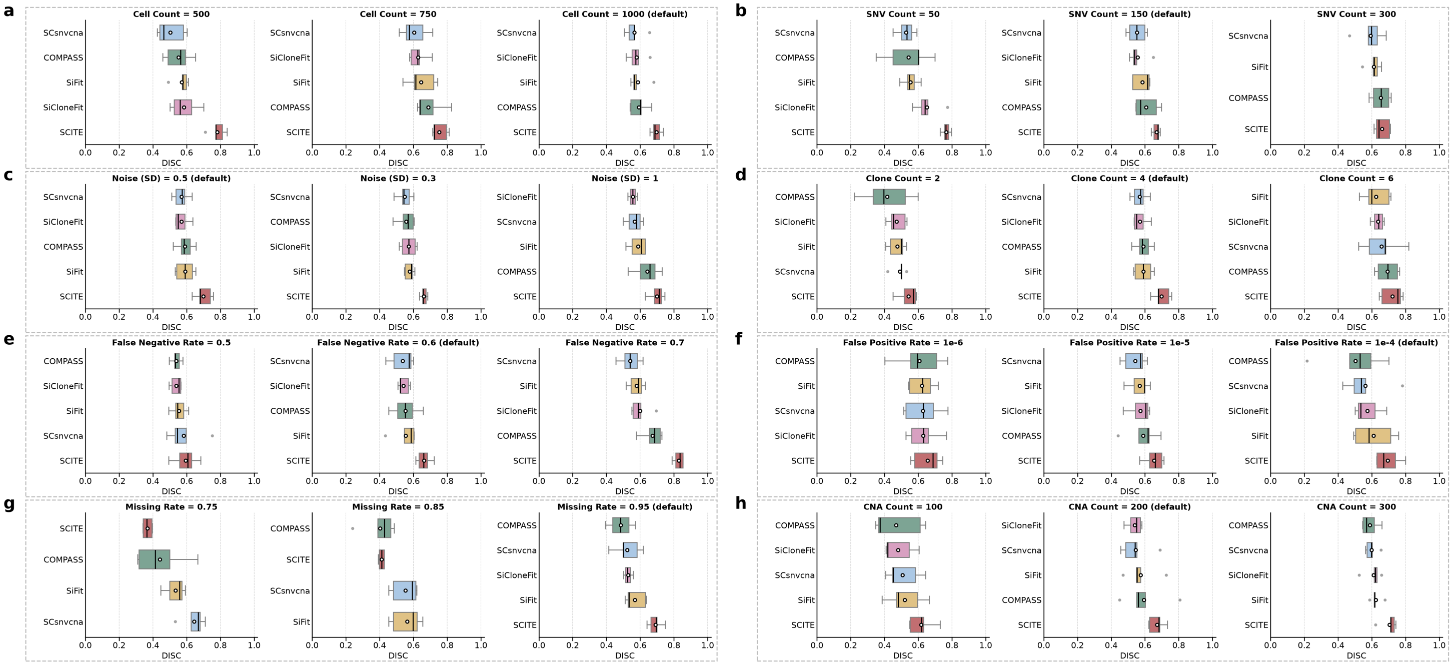


Figure S14: **CNA-focused simulation benchmark: DISC.** Panels a–h show cell count, SNV count, noise standard deviation, clone count, false-negative rate, false-positive rate, missing rate and CNA count, respectively. CASet/DISC are Jaccard distances in $[0, 1]$ (lower = closer to ground truth).

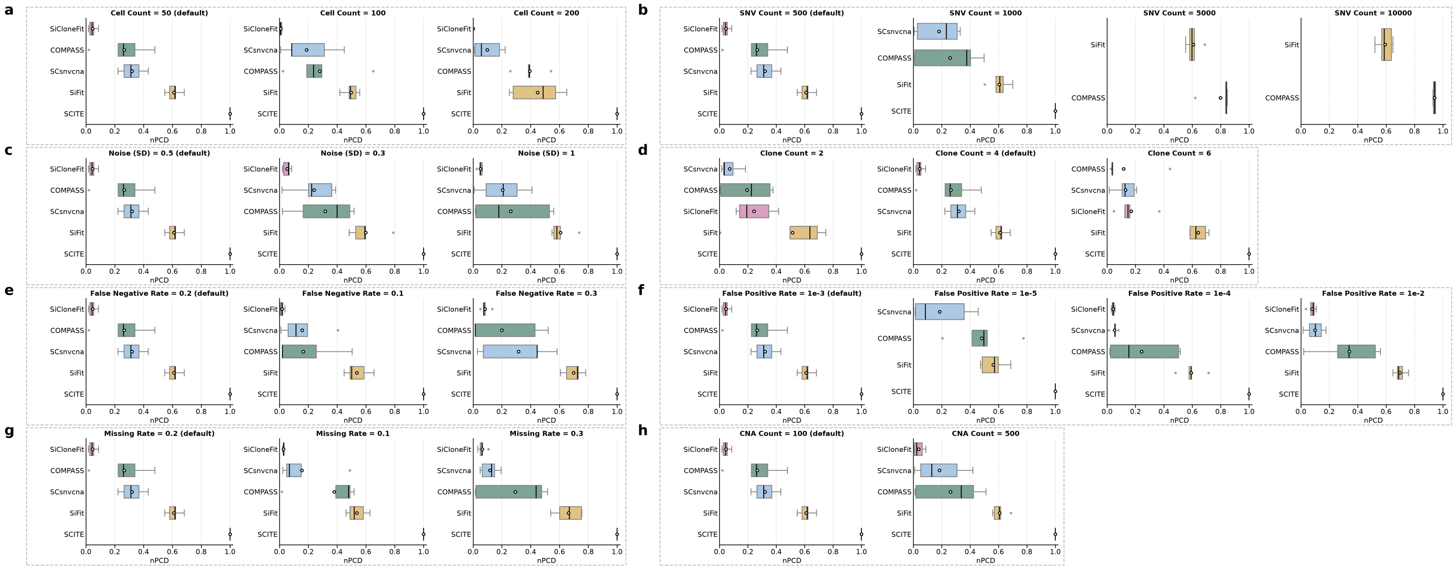


Figure S15: **SNV-focused simulation benchmark: nPCD.** Panels a–h show cell count, SNV count, noise standard deviation, clone count, false-negative rate, false-positive rate, missing rate, and CNA count, with settings indicated above each subplot.

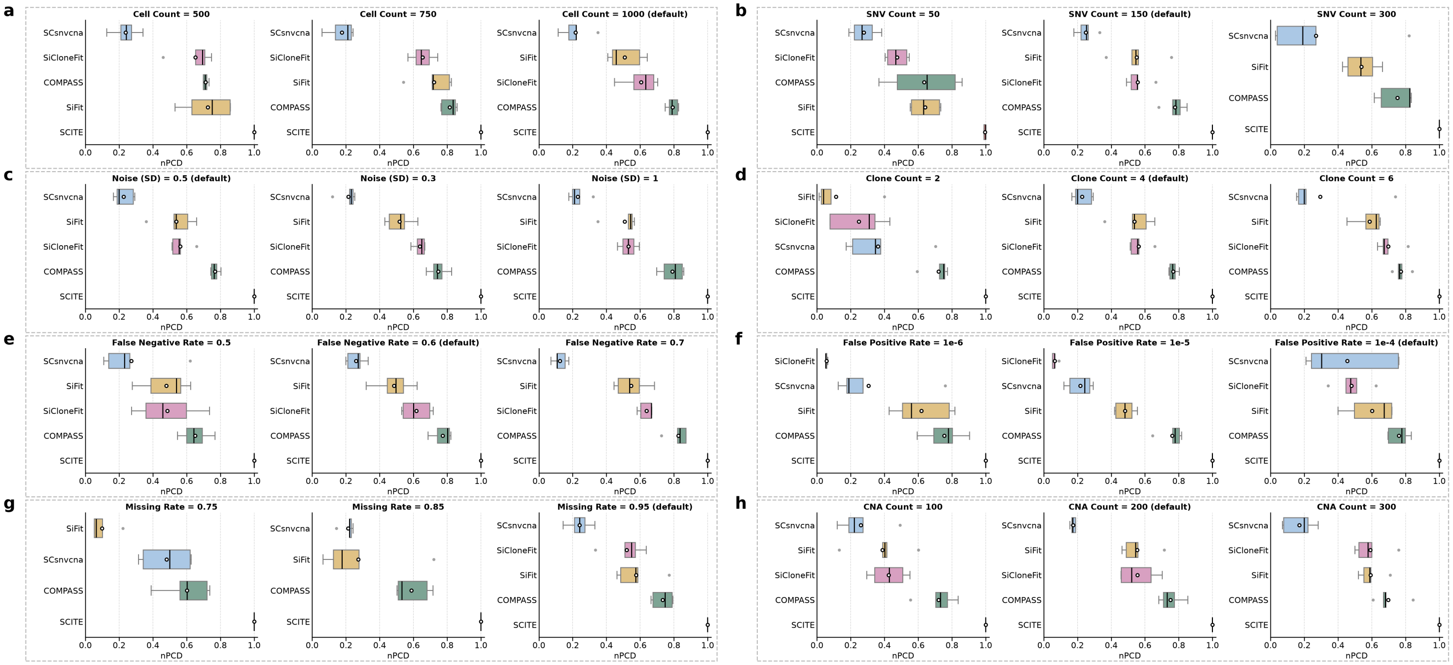


Figure S16: **CNA-focused simulation benchmark: nPCD.** Panels a–h show cell count, SNV count, noise standard deviation, clone count, false-negative rate, false-positive rate, missing rate, and CNA count, with settings indicated above each subplot.

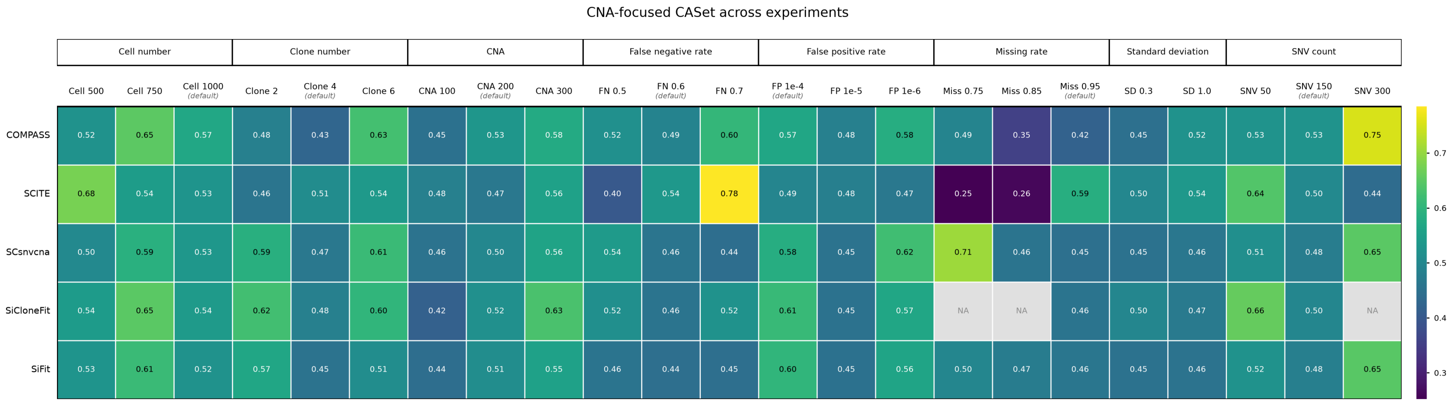

CNA-focused CASet across experiments

| | Cell number | | | Clone number | | | CNA | | | False negative rate | | | False positive rate | | | Missing rate | | | Standard deviation | | SNV count | | |
|---|---|---|---|---|---|---|---|---|---|---|---|---|---|---|---|---|---|---|---|---|---|---|---|
| | Cell 500 | Cell 750 | Cell 1000 *(default)* | Clone 2 | Clone 4 *(default)* | Clone 6 | CNA 100 | CNA 200 *(default)* | CNA 300 | FN 0.5 | FN 0.6 *(default)* | FN 0.7 | FP 1e-4 *(default)* | FP 1e-5 | FP 1e-6 | Miss 0.75 | Miss 0.85 | Miss 0.95 *(default)* | SD 0.3 | SD 1.0 | SNV 50 | SNV 150 *(default)* | SNV 300 |
| COMPASS | 0.52 | 0.65 | 0.57 | 0.48 | 0.43 | 0.63 | 0.45 | 0.53 | 0.58 | 0.52 | 0.49 | 0.60 | 0.57 | 0.48 | 0.58 | 0.49 | 0.35 | 0.42 | 0.45 | 0.52 | 0.53 | 0.53 | 0.75 |
| SCITE | 0.68 | 0.54 | 0.53 | 0.46 | 0.51 | 0.54 | 0.48 | 0.47 | 0.56 | 0.40 | 0.54 | 0.78 | 0.49 | 0.48 | 0.47 | 0.25 | 0.26 | 0.59 | 0.50 | 0.54 | 0.64 | 0.50 | 0.44 |
| SCsnvcna | 0.50 | 0.59 | 0.53 | 0.59 | 0.47 | 0.61 | 0.46 | 0.50 | 0.56 | 0.54 | 0.46 | 0.44 | 0.58 | 0.45 | 0.62 | 0.71 | 0.46 | 0.45 | 0.45 | 0.46 | 0.51 | 0.48 | 0.65 |
| SiCloneFit | 0.54 | 0.65 | 0.54 | 0.62 | 0.48 | 0.60 | 0.42 | 0.52 | 0.63 | 0.52 | 0.46 | 0.52 | 0.61 | 0.45 | 0.57 | NA | NA | 0.46 | 0.50 | 0.47 | 0.66 | 0.50 | NA |
| SiFit | 0.53 | 0.61 | 0.52 | 0.57 | 0.45 | 0.51 | 0.44 | 0.51 | 0.55 | 0.46 | 0.44 | 0.45 | 0.60 | 0.45 | 0.56 | 0.50 | 0.47 | 0.46 | 0.45 | 0.46 | 0.52 | 0.48 | 0.65 |



Figure S17: **CNA-focused tree-comparison summary (CASet).** Each cell shows the mean CASet value over replicates for one methods and one simulation setting, grouped by the parameter varied. Values are Jaccard distances in $[0, 1]$; darker = closer to ground truth. Grey “NA” cells mark method–setting pairs with no reported value.

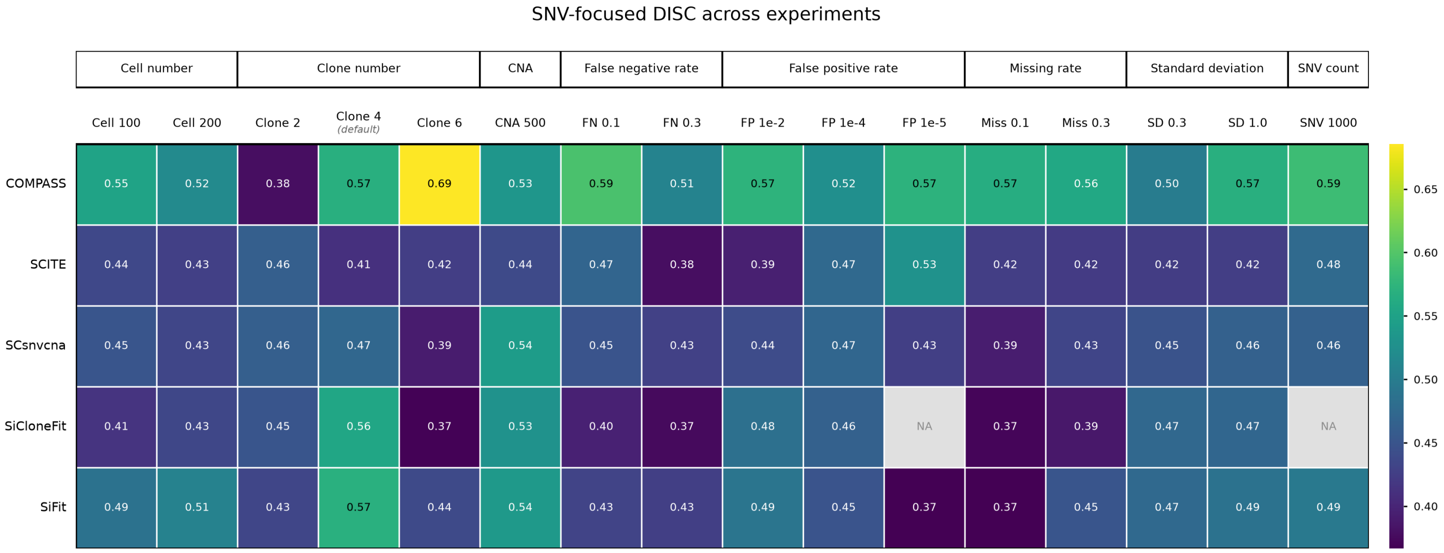


Figure S18: **SNV-focused tree-comparison summary (DISC).** Each cell shows the mean DISC value over replicates for one method and simulation setting, grouped by the parameter varied. Values are Jaccard distances in $[0, 1]$; darker = closer to ground truth. Grey “NA” cells mark method–setting pairs with no reported value. SNV 5000/10000 are omitted because CASet and DISC could not be computed at these SNV counts.

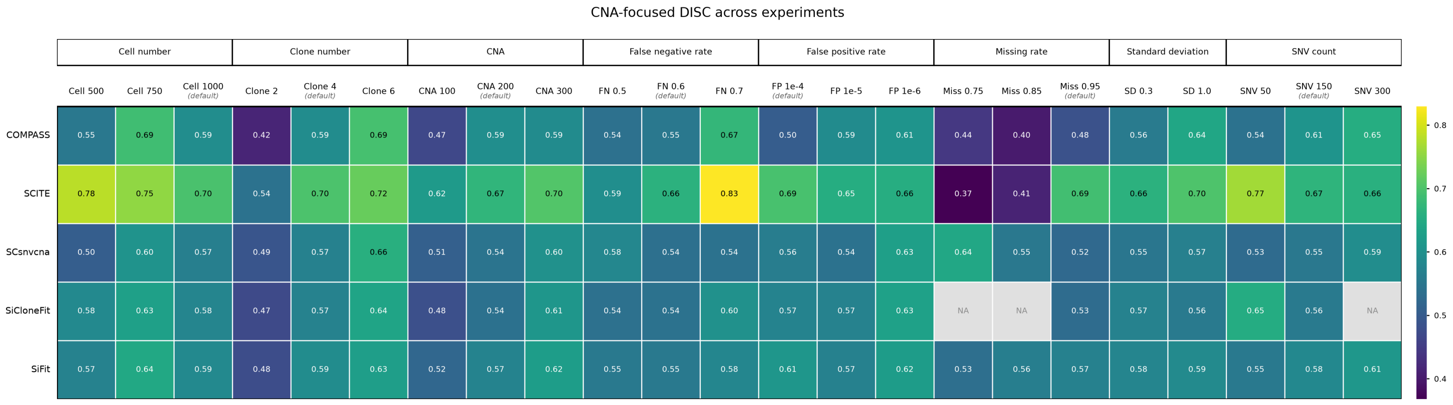


Figure S19: **CNA-focused tree-comparison summary (DISC).** Each cell shows the mean DISC value over replicates for one of four methods and one simulation setting, grouped by the parameter varied. Values are Jaccard distances in $[0, 1]$; darker = closer to ground truth. Grey “NA” cells mark method–setting pairs with no reported value.

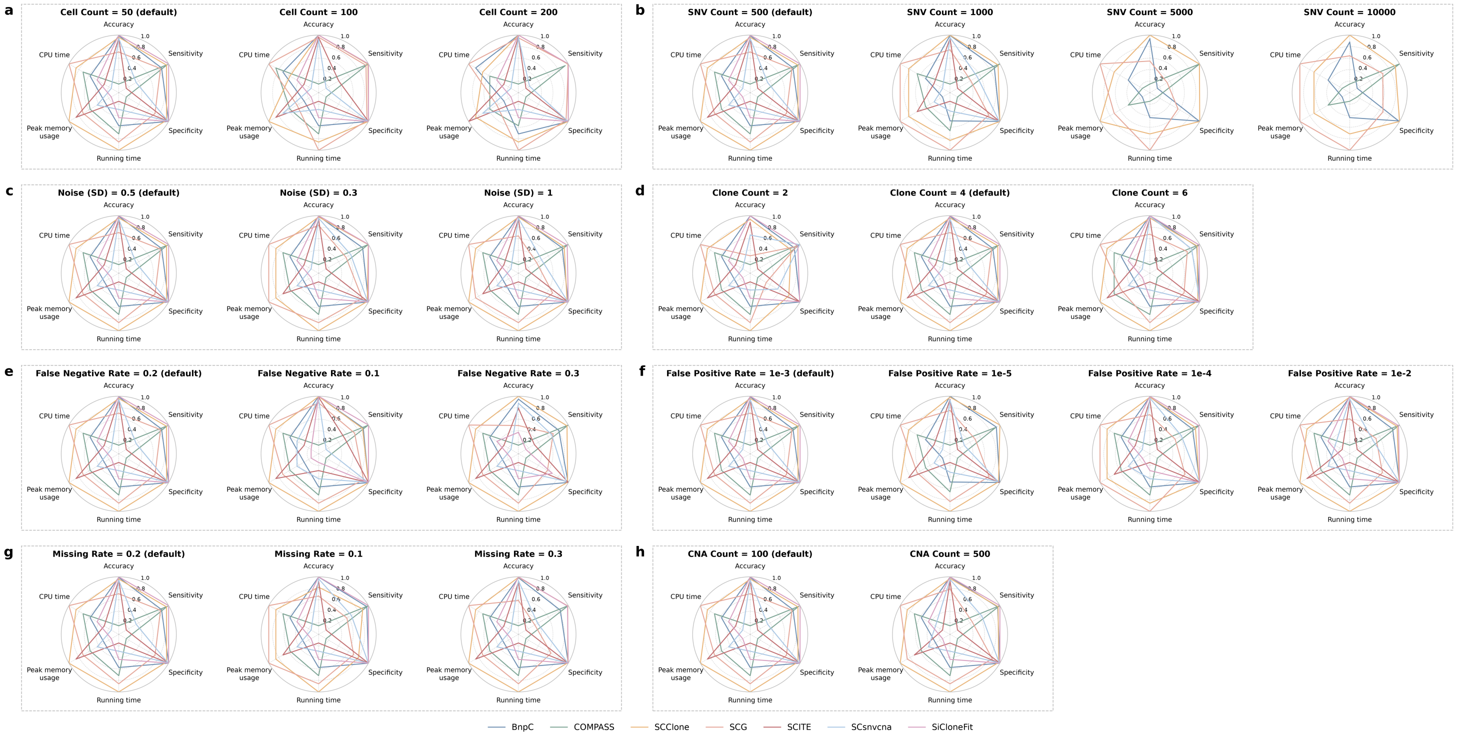


Figure S20: **Imputation and computational resource profiles in SNV-focused simulations.** Panels a–h follow the parameter settings labelled in the figure. Resource axes are plotted on unitless scales; each axis is normalized per panel so that farther from the center indicates better relative performance (Supplementary Methods Section 1.4).

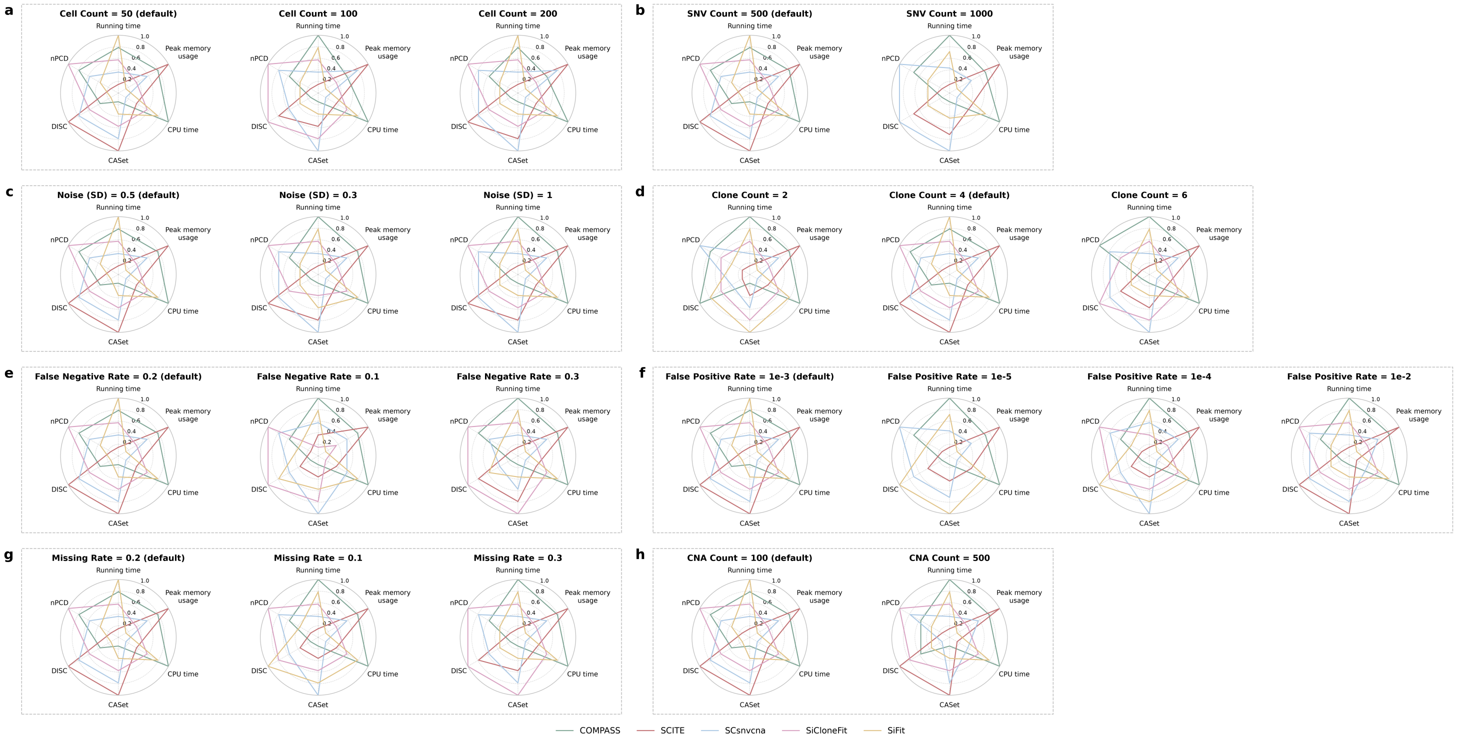


Figure S21: **Tree reconstruction and computational resource profiles in SNV-focused simulations.** Panels a–h follow the parameter settings labelled in the supplied figure. Tree-distance (CASet, DISC, nPCD) and resource axes are plotted on unitless scales; each axis is normalized per panel so that farther from the center indicates better relative performance(Supplementary Methods Section 1.4).

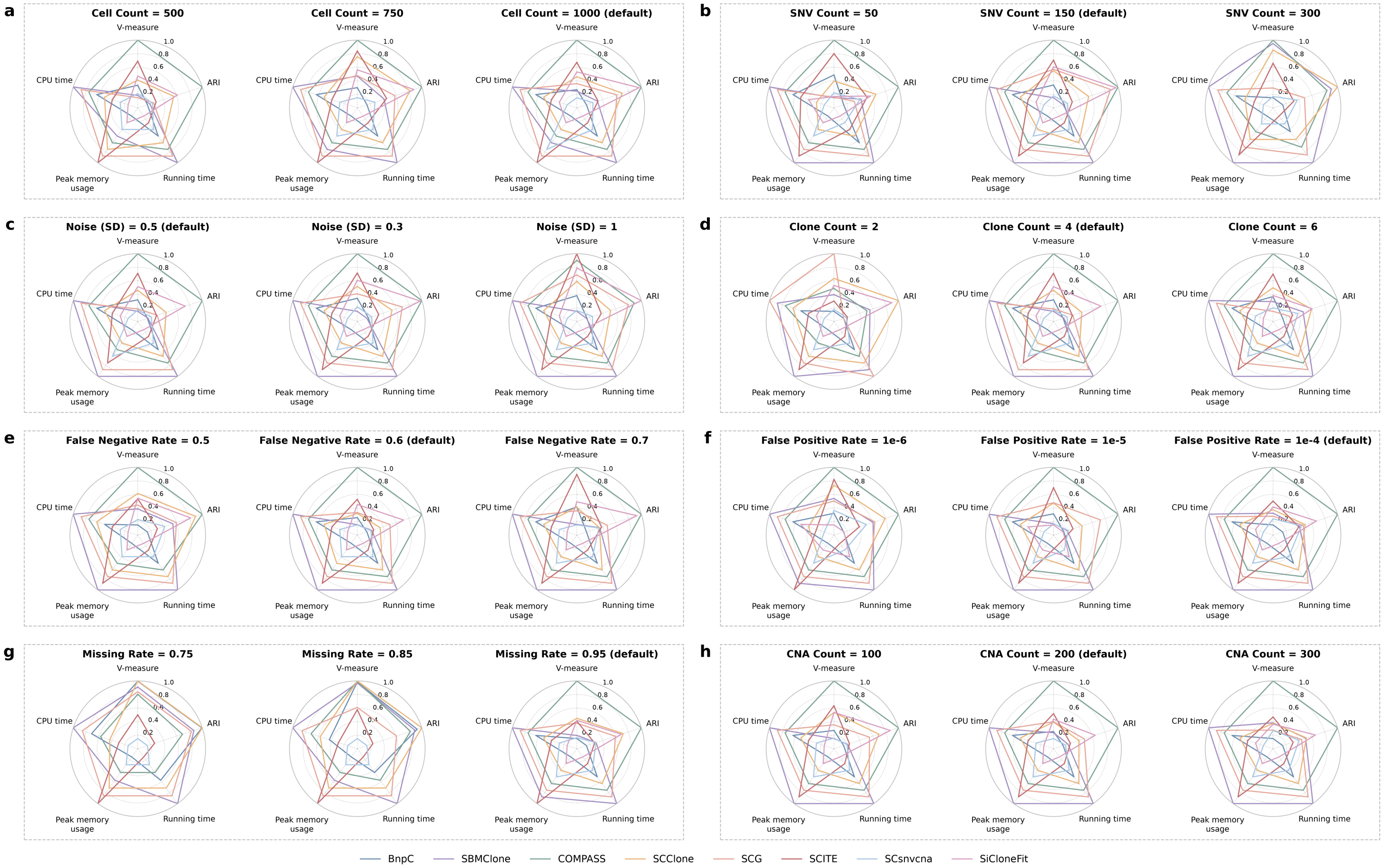



Figure S22: **Clustering and computational resource profiles in CNA-focused simulations.** Panels a–h follow the parameter settings labelled in the supplied figure. Resource axes are plotted on unitless scales, each axis was normalized independently within each simulation condition, with values farther from the center indicating better relative performance (Supplementary Methods Section 1.4).

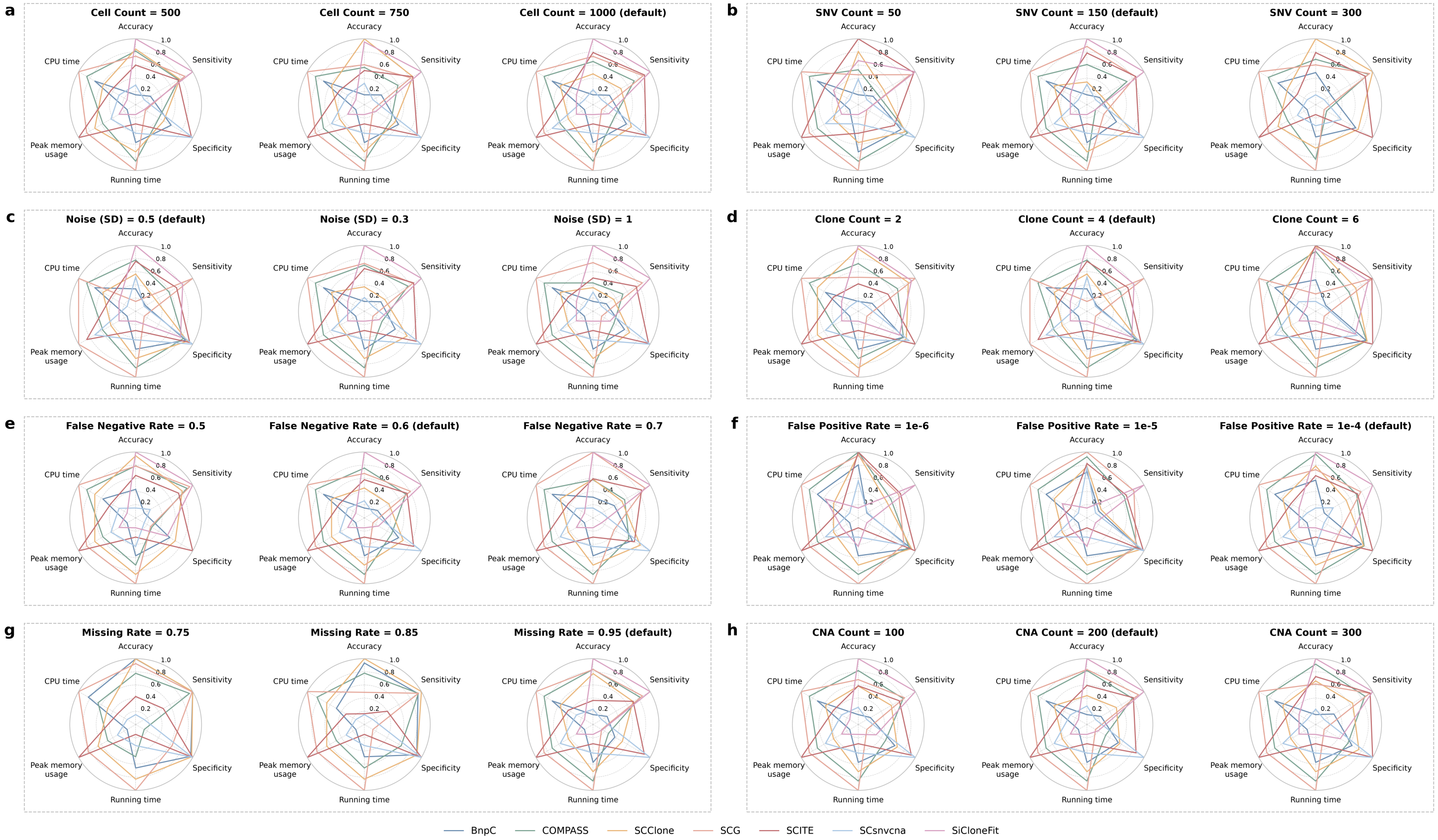


Figure S23: **Imputation and computational resource profiles in CNA-focused simulations.** Panels a–h follow the parameter settings labelled in the supplied figure. Resource axes are plotted on unitless scales, each axis was normalized independently within each simulation condition, with values farther from the center indicating better relative performance (Supplementary Methods Section 1.4).

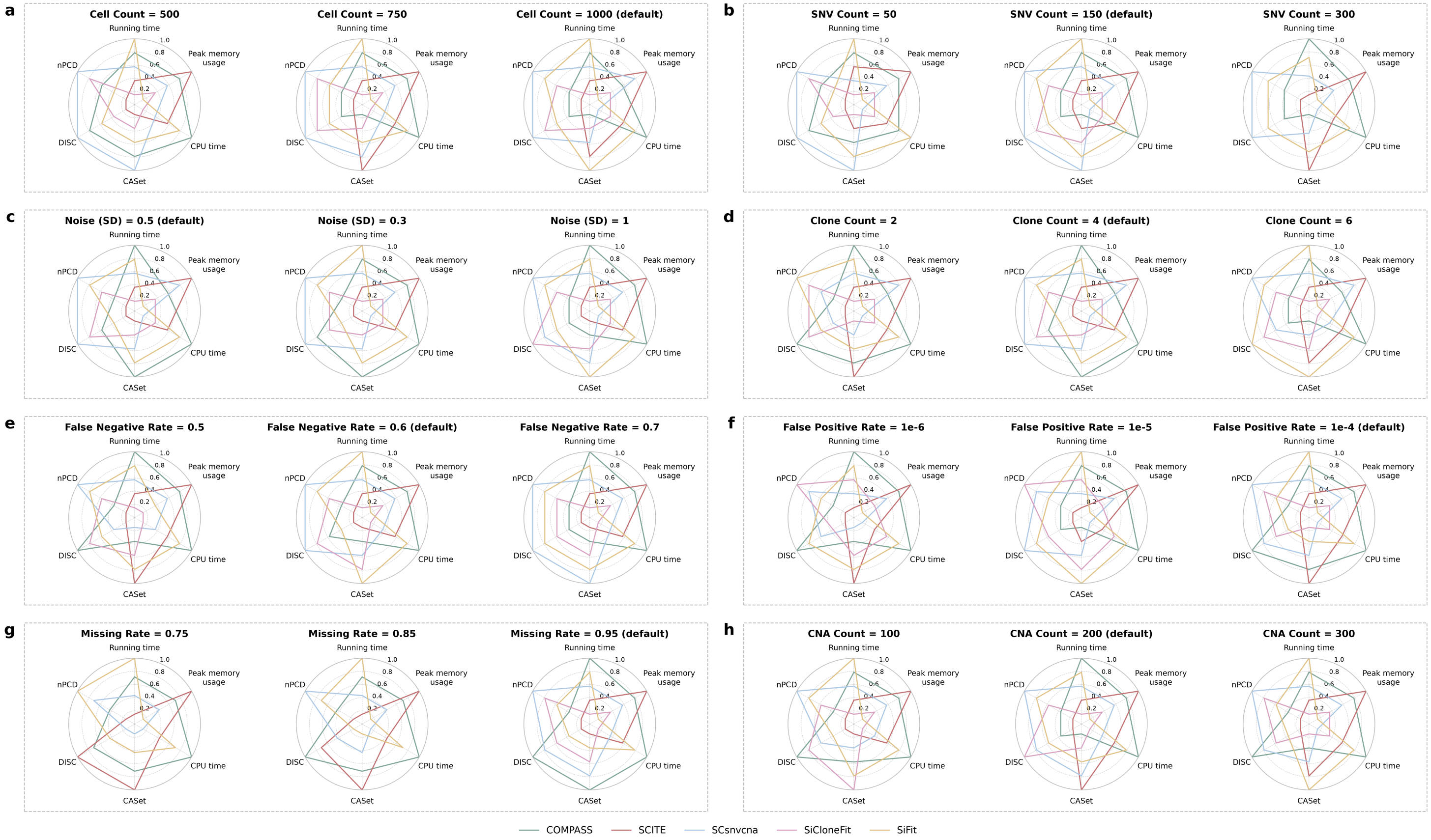


Figure S24: **Tree reconstruction and computational resource profiles in CNA-focused simulations.** Panels a–h follow the parameter settings labelled in the supplied figure. Tree-distance (CASet, DISC, nPCD) and resource axes are plotted on unitless scales; each axis is normalized per panel so that farther from the center indicates better relative performance (Supplementary Methods Section 1.4).

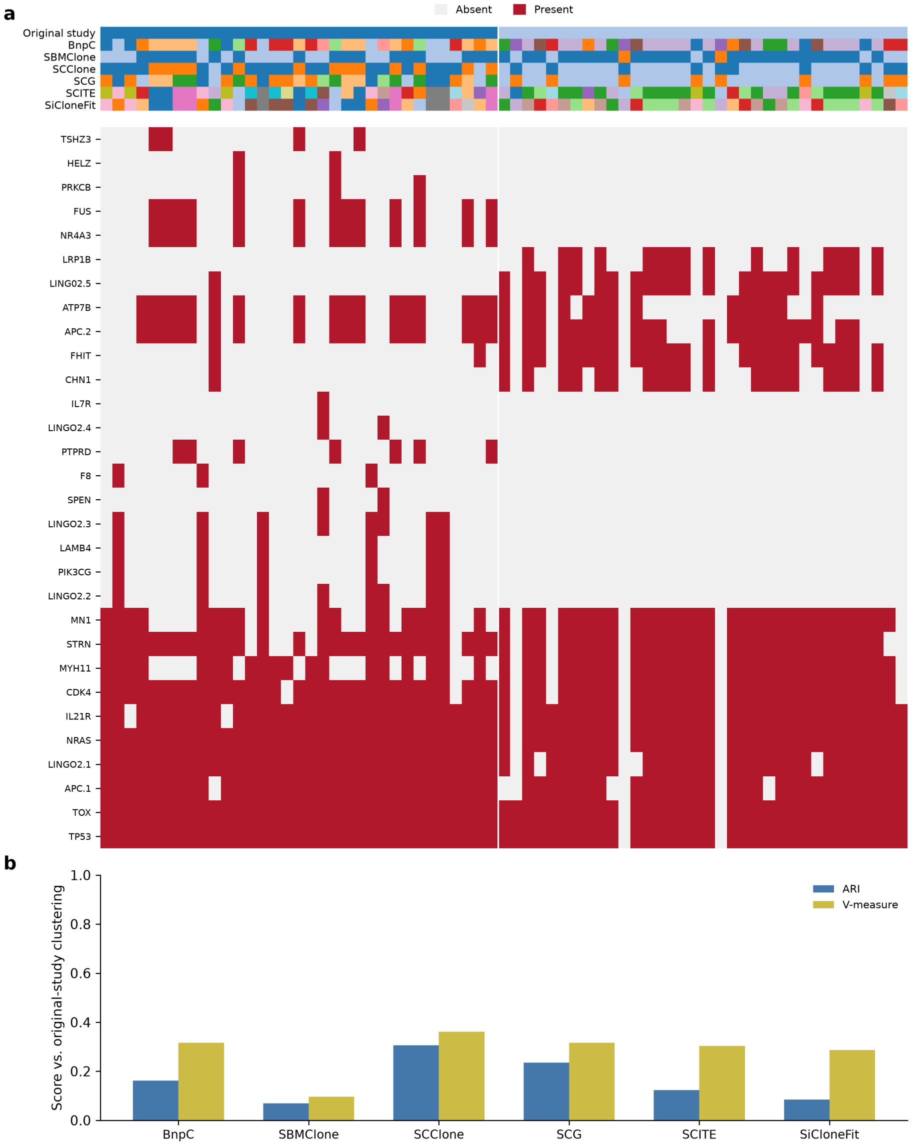


Figure S25: **CRC2 genotype matrix and inferred clustering.** (a) Binarized mutation status (absent/present) for 30 SNVs (rows) across 67 cells (columns, grouped by the original-study clustering [2]), with color tracks showing each method's inferred clustering; track colors are assigned independently and are not matched across tracks. (b) ARI and V-measure of each method's clustering against the original-study clustering.

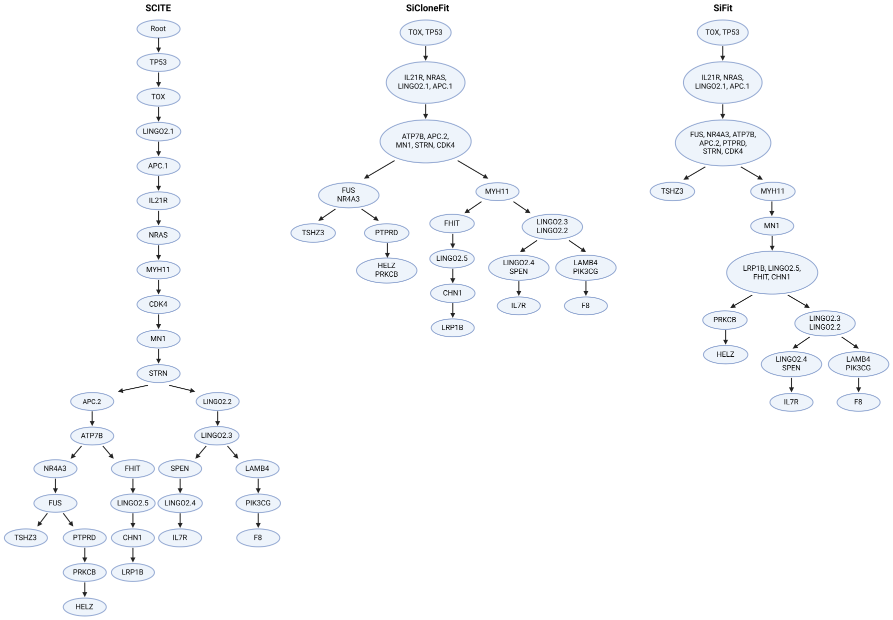



Figure S26: **CRC2 inferred mutation-acquisition trees.** Mutation trees inferred by SCITE, SiCloneFit, and SiFit. SCITE infers a mutation tree directly; SiCloneFit and SiFit infer a cell tree, from which each mutation is placed at the most recent common ancestor of its carrier cells, with mutations tied to the same node shown grouped in a single box rather than arbitrarily ordered.

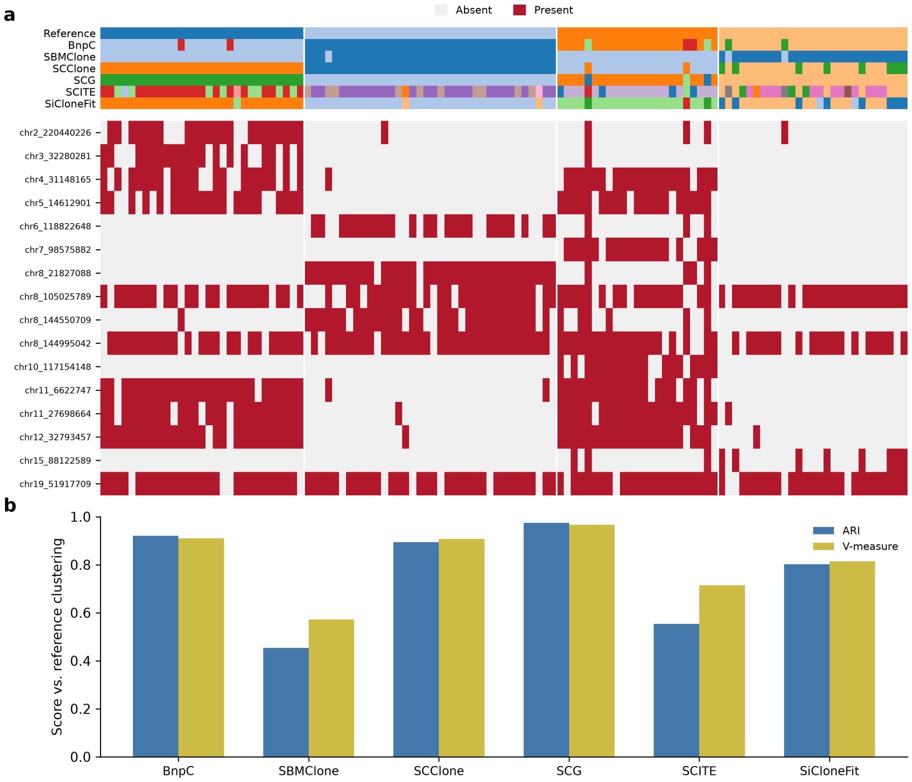


Figure S27: **Pat2 genotype matrix and inferred clustering.** (a) Binarized mutation status (absent/present) for 16 SNVs (rows, identified by genomic locus; no gene annotation available [3]) across 115 cells (columns). Color tracks show each method's inferred clustering, with colors assigned independently per track. No published clustering exists for this patient, so ”Reference” is a binary finite-mixture model (flexmix, EM; $k = 4$ by BIC/AIC) fit on this matrix, not an independent ground truth. (b) ARI and V-measure of each method's clustering against this reference.

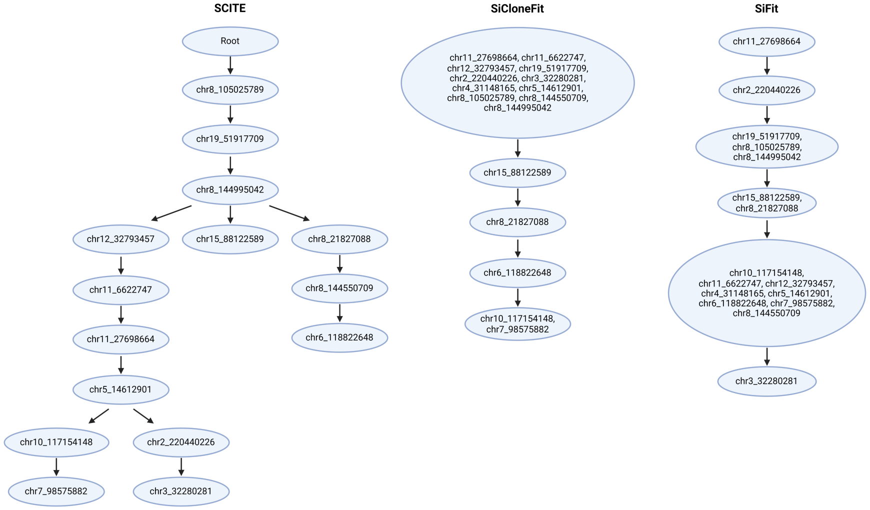


Figure S28: **Pat2 inferred mutation-acquisition trees.** Mutation trees inferred by SCITE, SiCloneFit, and SiFit (loci identified by genomic locus). SCITE infers a mutation tree directly; SiCloneFit and SiFit infer a cell tree, from which each mutation is placed at the most recent common ancestor of its carrier cells, with mutations tied to the same node shown grouped in a single box rather than arbitrarily ordered.

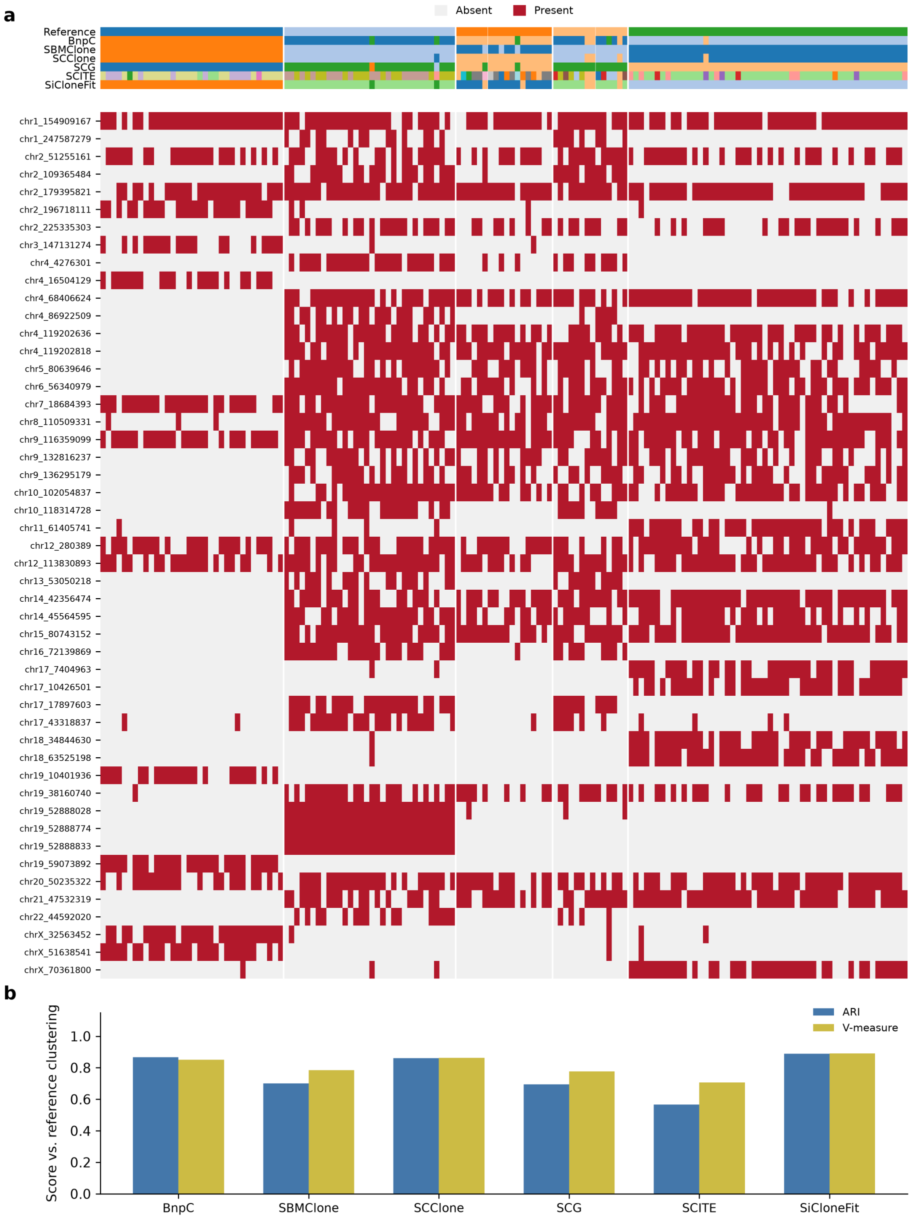


Figure S29: **Pat3 genotype matrix and inferred clustering.** (a) Binarized mutation status (absent/present) for 49 SNVs (rows, identified by genomic locus; no gene annotation available [3]) across 150 cells (columns). Color tracks show each method's inferred clustering, with colors assigned independently per track. No published clustering exists for this patient, so "Reference" is a binary finite-mixture model (flexmix, EM; $k = 5$ by BIC/AIC) fit on this matrix, not an independent ground truth. (b) ARI and V-measure of each method's clustering against this reference.

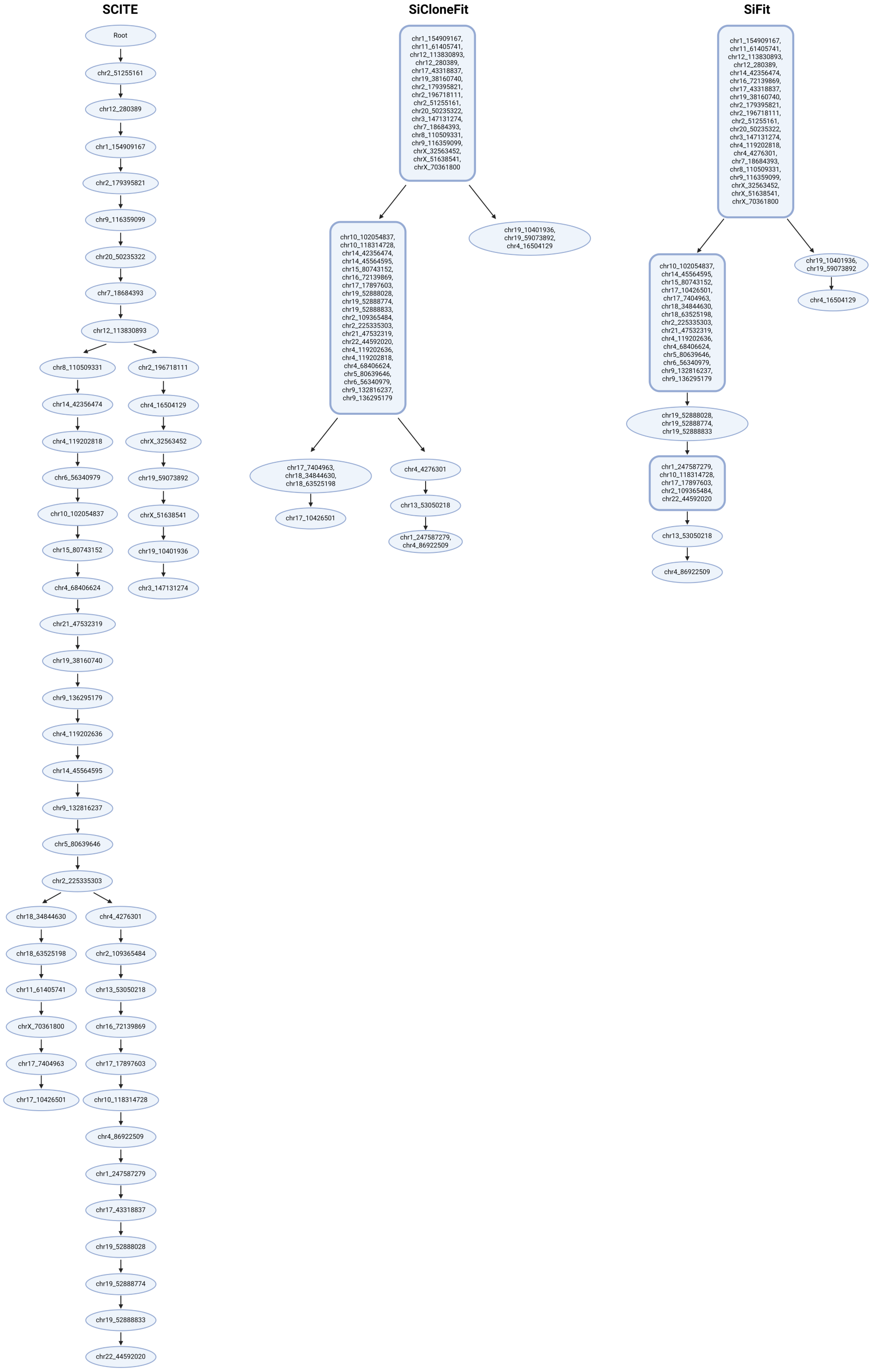


Figure S30: **Pat3 inferred mutation-acquisition trees.** Mutation trees inferred by SCITE, SiCloneFit, and SiFit (loci identified by genomic locus). SCITE infers a mutation tree directly; SiCloneFit and SiFit infer a cell tree, from which each mutation is placed at the most recent common ancestor of its carrier cells, with mutations tied to the same node shown grouped in a single box rather than arbitrarily ordered.

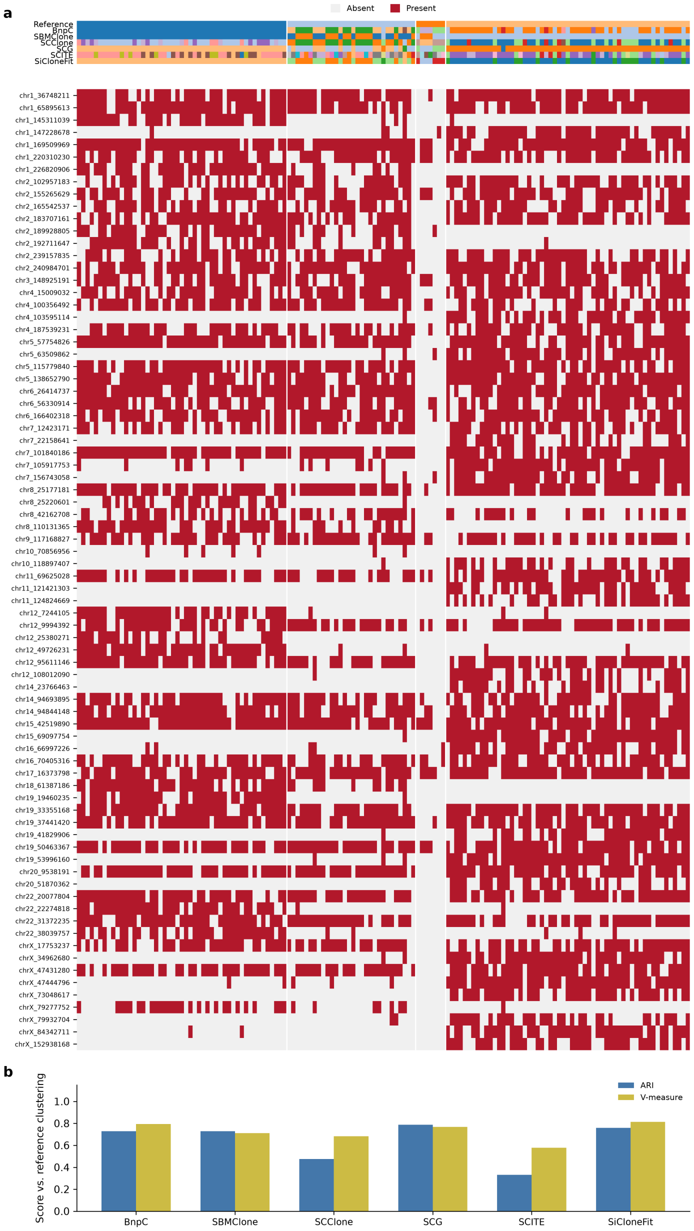


Figure S31: **Pat4 genotype matrix and inferred clustering.** (a) Binarized mutation status (absent/present) for 78 SNVs (rows, identified by genomic locus; no gene annotation available [3]) across 143 cells (columns). Color tracks show each method's inferred clustering, with colors assigned independently per track. No published clustering exists for this patient, so ”Reference” is a binary finite-mixture model (flexmix, EM; $k = 4$ by BIC/AIC) fit on this matrix, not an independent ground truth. (b) ARI and V-measure of each method's clustering against this reference.

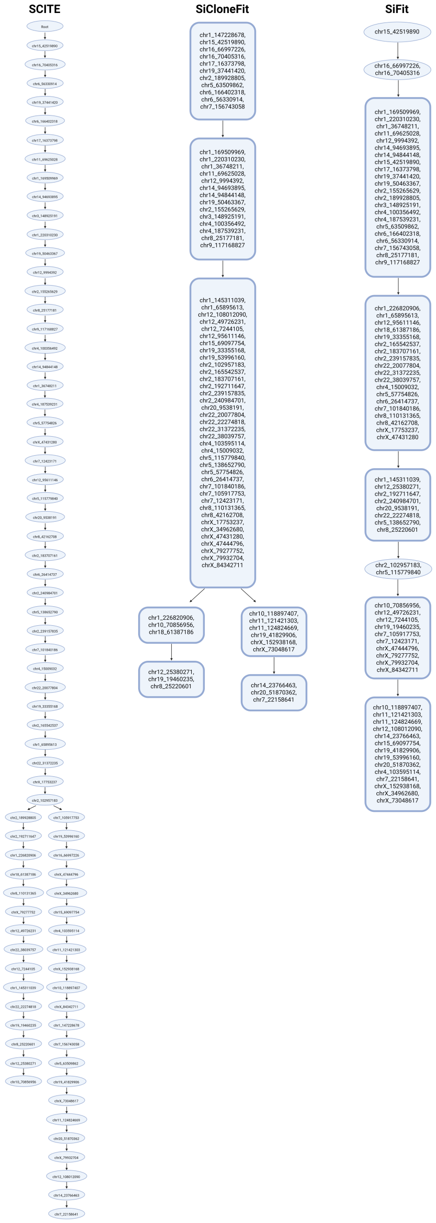


Figure S32: **Pat4 inferred mutation-acquisition trees.** Mutation trees inferred by SCITE, SiCloneFit, and SiFit (loci identified by genomic locus). SCITE infers a mutation tree directly; SiCloneFit and SiFit infer a cell tree, from which each mutation is placed at the most recent common ancestor of its carrier cells, with mutations tied to the same node shown grouped in a single box rather than arbitrarily ordered.

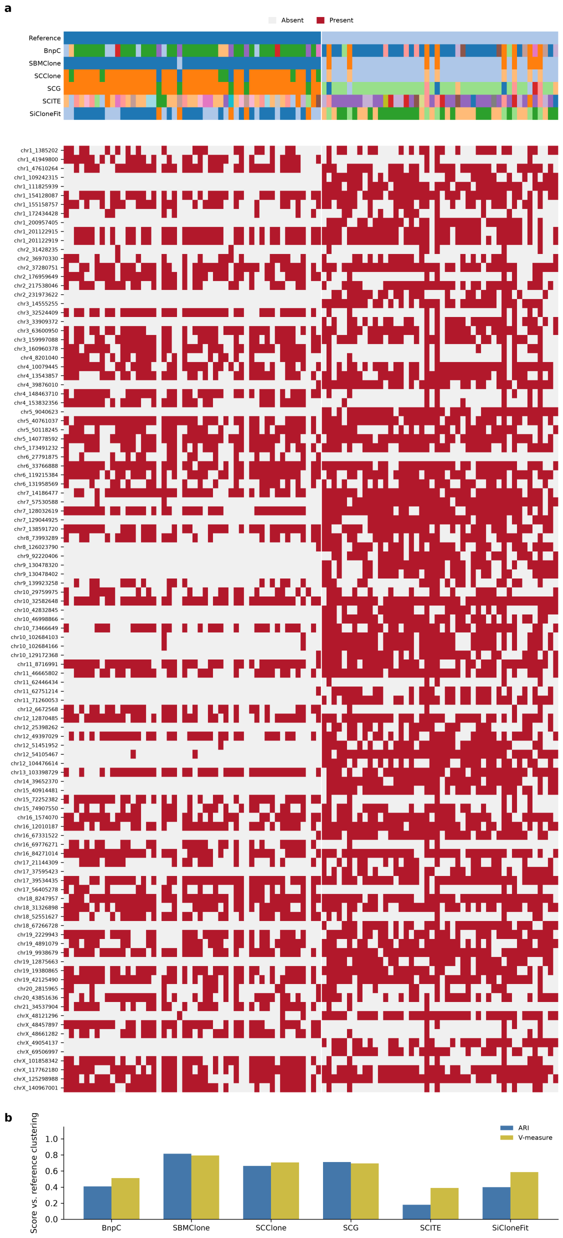


Figure S33: **Pat5 genotype matrix and inferred clustering.** (a) Binarized mutation status (absent/present) for 105 SNVs (rows, identified by genomic locus; no gene annotation available [3]) across 96 cells (columns). Color tracks show each method's inferred clustering, with colors assigned independently per track. No published clustering exists for this patient, so ”Reference” is a binary finite-mixture model (flexmix, EM; $k = 4$ by BIC/AIC) fit on this matrix, not an independent ground truth. (b) ARI and V-measure of each method's clustering against this reference.

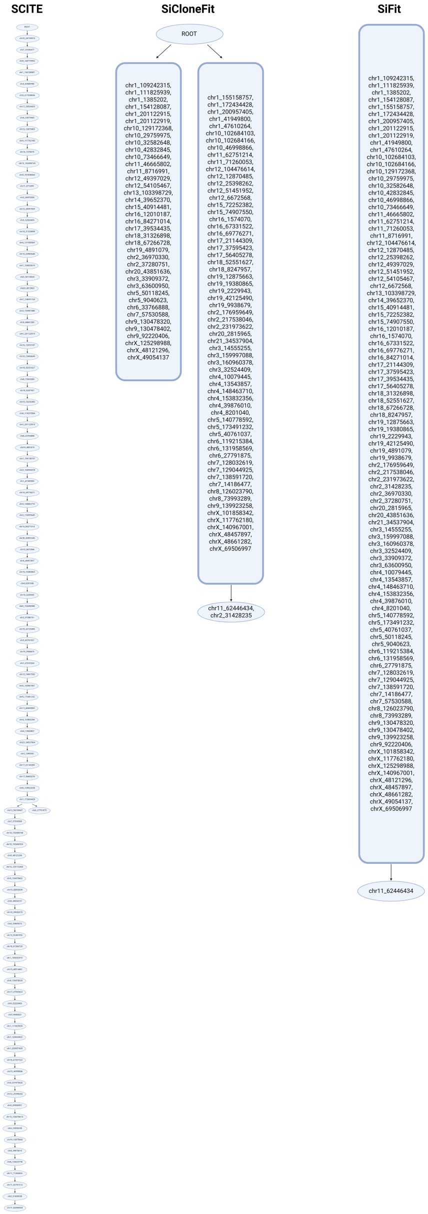


Figure S34: **Pat5 inferred mutation-acquisition trees.** Mutation trees inferred by SCITE, SiCloneFit, and SiFit (loci identified by genomic locus). SCITE infers a mutation tree directly; SiCloneFit and SiFit infer a cell tree, from which each mutation is placed at the most recent common ancestor of its carrier cells, with mutations tied to the same node shown grouped in a single box rather than arbitrarily ordered.

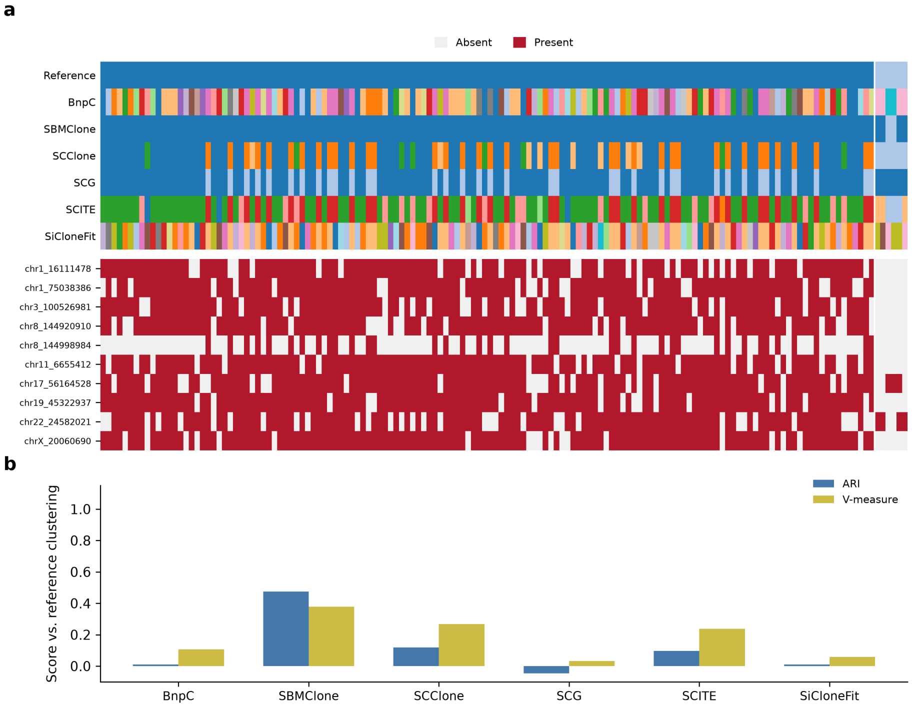


Figure S35: **Pat6 genotype matrix and inferred clustering.** (a) Binarized mutation status (absent/present) for 10 SNVs (rows, identified by genomic locus; no gene annotation available [3]) across 146 cells (columns). Color tracks show each method's inferred clustering, with colors assigned independently per track. No published clustering exists for this patient, so ”Reference” is a binary finite-mixture model (flexmix, EM; $k = 2$ selected by BIC) fit on this matrix, not an independent ground truth. (b) ARI and V-measure of each method's clustering against this reference.

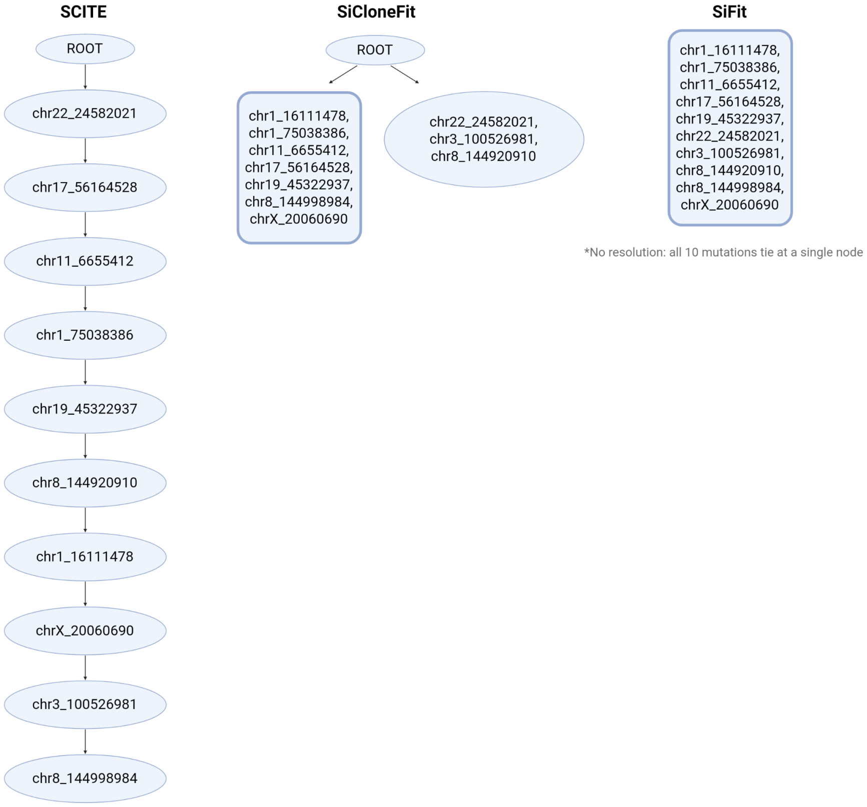



Figure S36: **Pat6 inferred mutation-acquisition trees.** Mutation trees inferred by SCITE, SiCloneFit, and SiFit (loci identified by genomic locus). SCITE infers a mutation tree directly; SiCloneFit and SiFit infer a cell tree, from which each mutation is placed at the most recent common ancestor of its carrier cells, with mutations tied to the same node shown grouped in a single box rather than arbitrarily ordered. For SiFit, all 10 mutations tie at one node, i.e., the cell tree gives no resolving power.

### 3 Supplementary Tables

| Method | Required genomic input | Additional information or model | Evaluated outputs |
| --- | --- | --- | --- |
| BnpC | SNV genotypes | — | C, G |
| SBMClone | SNV observations | — | C |
| SCClone | SNV genotypes | — | C, G |
| SCG | SNV genotypes | — | C, G |
| SCITE | SNV genotypes | Error model | C, G, T |
| SiFit | SNV genotypes | Error and evolutionary model | T |
| SiCloneFit | SNV genotypes | Error and evolutionary model | C, G, T |
| COMPASS | SNV allelic counts and regional read depth | Amplicon and region information | C, G, T |
| SCsnvcna | SNV genotypes and CNA information | CNA tree and cellular prevalence | C, G, T |

Table S1: **Input requirements and evaluated outputs of the benchmarked methods.** C, G, and T denote cell clustering, genotype recovery, and phylogenetic reconstruction, respectively. Evaluated outputs include both directly reported results and those obtained through method-specific post-processing.

| Parameter | Value | BnpC | SBMClone | SCClone | SCG | SCITE | SCsnvcna | SiCloneFit | SiFit | COMPASS |
|---|---|---|---|---|---|---|---|---|---|---|
| Cell | 100 | 384.04±59.22 [418.35] | 588.89±524.57 [312.65] | **1.40±0.15 [1.38]** | 255.49±2.97 [256.75] | 3.17±0.39 [3.32] | 154.37±5.62 [155.19] | 1403.99±11.70 [1401.44] | 1780.57±79.53 [1793.97] | 178.60±26.51 [188.70] |
| | 200 | 464.90±38.09 [460.29] | 1176.92±13.96 [1176.12] | 44.47±5.54 [43.88] | 254.40±2.72 [255.01] | **3.62±0.37 [3.51]** | 130.88±73.10 [162.69] | 1408.10±18.76 [1413.58] | 1503.25±326.77 [1377.55] | 219.07±8.49 [221.26] |
| Clone | 2 | 303.08±131.73 [226.34] | 482.47±377.95 [313.41] | **1.34±0.26 [1.30]** | 5.17±9.51 [0.88] | 4.05±1.04 [3.96] | 160.27±10.85 [163.34] | 1394.04±14.72 [1404.42] | 1453.65±127.20 [1376.60] | 108.68±51.27 [127.59] |
| | 4 | 297.23±21.93 [303.17] | 291.01±432.22 [148.84] | **1.10±0.68 [1.12]** | 4.26±5.04 [1.41] | 2.40±0.47 [2.28] | 181.96±26.36 [166.48] | 1393.81±13.51 [1391.43] | 1434.26±57.68 [1433.58] | 147.08±23.27 [138.30] |
| | 6 | 291.41±94.50 [236.32] | 47.38±3.58 [48.20] | **1.25±0.51 [0.98]** | 51.89±114.32 [0.78] | 3.32±1.48 [3.00] | 175.58±21.56 [171.99] | 1389.69±11.99 [1395.71] | 1401.72±65.44 [1397.29] | 50.99±68.89 [21.27] |
| CNA | 500 | 227.81±31.73 [223.42] | 79.04±9.24 [81.67] | **1.93±1.19 [1.36]** | 2.47±3.58 [1.03] | 4.18±1.43 [3.56] | 145.30±2.85 [143.59] | 1392.62±5.10 [1392.94] | 1421.89±48.63 [1402.15] | 77.00±67.20 [81.23] |
| FN | 0.1 | 211.54±23.02 [198.54] | 66.87±15.05 [71.08] | **2.11±2.08 [1.29]** | 9.21±11.42 [1.29] | 3.52±0.76 [3.42] | 142.49±4.73 [141.56] | 1353.69±40.50 [1371.17] | 1373.91±39.84 [1379.93] | 41.53±48.20 [19.94] |
| | 0.3 | 291.02±46.10 [307.54] | 47.54±32.44 [65.51] | **2.40±1.99 [1.50]** | 52.18±114.35 [1.12] | 2.62±0.53 [2.79] | 143.45±2.90 [144.47] | 1390.75±8.43 [1390.45] | 1410.55±22.60 [1413.07] | 89.74±64.62 [131.02] |
| FP | 1e-2 | 245.63±28.59 [230.30] | 13.25±1.64 [12.46] | **1.50±0.52 [1.27]** | 6.20±6.90 [1.51] | 1.91±0.03 [1.90] | 142.25±4.18 [143.05] | 1366.45±26.19 [1372.35] | 1383.85±50.83 [1364.02] | 18.73±0.54 [18.79] |
| | 1e-4 | 256.89±85.88 [228.11] | 14.78±3.38 [14.79] | 1.32±0.15 [1.29] | **1.00±0.31 [1.07]** | 2.48±1.66 [2.75] | 157.85±29.08 [145.41] | 1390.06±13.49 [1395.18] | 1407.13±13.10 [1410.63] | 19.68±0.90 [20.03] |
| | 1e-5 | 229.45±25.42 [223.83] | 14.53±3.40 [13.69] | **1.38±0.53 [1.41]** | 8.34±10.45 [1.21] | 2.76±0.90 [2.92] | 210.52±0.30 [210.54] | NA | 1405.86±27.87 [1400.38] | 19.51±1.70 [19.55] |
| Miss | 0.1 | 269.02±69.14 [224.06] | 13.52±2.01 [13.61] | 1.53±0.31 [1.48] | **1.24±0.24 [1.17]** | 3.63±0.85 [3.65] | 197.57±26.44 [208.36] | 1386.06±9.20 [1383.76] | 1412.15±23.69 [1413.69] | 19.45±1.24 [19.42] |
| | 0.3 | 270.68±56.89 [253.83] | 12.73±3.15 [14.52] | **1.37±0.40 [1.48]** | 8.26±10.44 [0.91] | 2.89±1.00 [2.50] | 209.74±1.00 [209.99] | 1383.08±9.60 [1380.54] | 1396.44±32.07 [1387.58] | 19.03±1.13 [18.73] |
| SD | 0.3 | 277.08±87.40 [249.65] | 15.00±4.57 [16.69] | 2.33±2.13 [1.53] | **1.19±0.27 [1.20]** | 2.97±0.18 [2.96] | 168.32±25.23 [170.39] | 1095.51±611.68 [1367.33] | 1551.72±111.30 [1591.07] | 19.25±1.46 [18.52] |
| | 1 | 217.77±4.70 [217.95] | 12.56±2.25 [13.73] | **1.46±0.11 [1.44]** | 3.17±5.10 [0.97] | 3.38±1.81 [2.69] | 169.14±31.75 [153.99] | 1399.00±7.05 [1395.22] | 1482.90±101.84 [1525.38] | 31.46±28.09 [19.23] |
| SNV | 1000 | 397.42±95.08 [389.32] | 14.35±1.93 [13.57] | 1.42±0.26 [1.39] | **0.94±0.21 [1.05]** | 9.55±1.76 [9.14] | 190.81±31.91 [174.56] | NA | 1911.08±98.08 [1938.02] | 49.91±32.28 [31.45] |
| | 5000 | 2899.00±1197.87 [2548.75] | 770.62±351.33 [888.96] | **27.46±35.43 [1.74]** | 52.50±114.52 [1.27] | NA | NA | NA | 2298.20±92.29 [2316.37] | 128.76±3.56 [126.69] |
| | 10000 | 10304.92±4614.41 [9852.61] | 918.09±6.07 [921.74] | 55.01±73.91 [1.54] | **8.46±9.83 [2.02]** | NA | NA | NA | 1848.18±1035.40 [2259.22] | 228.34±13.82 [230.67] |

Table S2: Peak memory usage (MB) per tool across experiments. Each cell reports mean±std [median] over 5 replicates.

| Parameter | Value | BnpC | SBMClone | SCClone | SCG | SCITE | SCsnvcna | SiCloneFit | SiFit | COMPASS |
|---|---|---|---|---|---|---|---|---|---|---|
| Cell | 100 | 0.0651±0.0057 [0.0636] | **0.0026±0.0004 [0.0024]** | 0.0660±0.0133 [0.0615] | 0.0028±0.0001 [0.0027] | 31.9149±0.7308 [31.8772] | 50.8117±14.1985 [43.4967] | 9.6622±0.9167 [9.4814] | 0.1516±0.0060 [0.1506] | 0.0514±0.0254 [0.0487] |
| | 200 | 0.0916±0.0274 [0.1005] | **0.0031±0.0003 [0.0029]** | 0.2330±0.0419 [0.2234] | 0.0036±0.0008 [0.0031] | 57.2763±1.9308 [57.6036] | 149.5907±11.2226 [150.8378] | 32.7445±2.6522 [34.3536] | 0.2488±0.0402 [0.2356] | 0.2385±0.0714 [0.2672] |
| Clone | 2 | 0.0525±0.0464 [0.0301] | 0.0024±0.0007 [0.0022] | 0.0081±0.0027 [0.0072] | **0.0022±0.0001 [0.0021]** | 24.5844±2.0433 [24.6014] | 36.0419±6.3559 [33.9994] | 1.9158±0.6431 [2.0650] | 0.0527±0.0106 [0.0514] | 0.0203±0.0047 [0.0234] |
| | 4 | 0.0326±0.0086 [0.0266] | 0.0032±0.0029 [0.0020] | 0.0077±0.0015 [0.0079] | **0.0027±0.0006 [0.0024]** | 19.0291±1.5871 [19.4783] | 48.8084±5.5056 [47.9561] | 2.9380±0.2949 [2.9094] | 0.0376±0.0042 [0.0361] | 0.0209±0.0087 [0.0150] |
| | 6 | 0.0431±0.0100 [0.0470] | **0.0021±0.0001 [0.0021]** | 0.0082±0.0021 [0.0075] | 0.0024±0.0002 [0.0023] | 15.7843±1.8560 [14.9125] | 33.3526±9.0400 [29.3128] | 2.5997±0.3826 [2.6508] | 0.0749±0.0034 [0.0737] | 0.0154±0.0011 [0.0153] |
| CNA | 500 | 0.0319±0.0094 [0.0262] | **0.0021±0.0002 [0.0021]** | 0.0084±0.0015 [0.0085] | 0.0026±0.0006 [0.0024] | 16.1106±0.8380 [16.4706] | 11.6879±16.0172 [0.0002] | 2.8776±0.3287 [2.8842] | 0.0568±0.0145 [0.0620] | 0.0238±0.0085 [0.0227] |
| FN | 0.1 | 0.0356±0.0101 [0.0371] | **0.0017±0.0001 [0.0017]** | 0.0113±0.0038 [0.0107] | 0.0024±0.0001 [0.0024] | 16.4975±0.6948 [16.6914] | 16.3536±15.1094 [24.5583] | 35.7548±73.7677 [2.8244] | 0.0743±0.0036 [0.0725] | 0.0174±0.0045 [0.0149] |
| | 0.3 | 0.0532±0.0195 [0.0472] | **0.0020±0.0004 [0.0017]** | 0.0077±0.0019 [0.0073] | 0.0023±0.0002 [0.0023] | 16.1558±0.3805 [16.1086] | 21.0798±11.8396 [25.4503] | 2.5380±0.3219 [2.3656] | 0.0614±0.0088 [0.0636] | 0.0187±0.0063 [0.0150] |
| FP | 1e-2 | 0.0447±0.0041 [0.0430] | 0.0026±0.0001 [0.0025] | 0.0108±0.0023 [0.0114] | **0.0025±0.0002 [0.0025]** | 15.4816±0.4826 [15.5758] | 4.8684±10.8854 [0.0003] | 0.3336±0.0854 [0.3530] | 0.0736±0.0027 [0.0732] | 0.0220±0.0030 [0.0224] |
| | 1e-4 | 0.0300±0.0070 [0.0280] | 0.0025±0.0000 [0.0025] | 0.0122±0.0032 [0.0135] | **0.0023±0.0002 [0.0023]** | 16.3362±0.9725 [16.5222] | 20.9228±11.8815 [24.7089] | 10.2366±0.4521 [10.2189] | 0.0623±0.0069 [0.0624] | 0.0194±0.0059 [0.0186] |
| | 1e-5 | 0.0411±0.0086 [0.0412] | **0.0025±0.0001 [0.0025]** | 0.0107±0.0031 [0.0117] | **0.0025±0.0002 [0.0025]** | 18.4988±2.1936 [17.4158] | 46.8406±5.1464 [48.5175] | NA | 0.0738±0.0038 [0.0717] | 0.0283±0.0142 [0.0247] |
| Miss | 0.1 | 0.0312±0.0107 [0.0241] | 0.0026±0.0001 [0.0025] | 0.0078±0.0022 [0.0076] | **0.0023±0.0001 [0.0023]** | 16.2944±0.6602 [16.4269] | 48.9842±2.8004 [49.1497] | 3.0331±0.2336 [3.0339] | 0.0555±0.0080 [0.0537] | 0.0231±0.0056 [0.0234] |
| | 0.3 | 0.0391±0.0098 [0.0423] | 0.0027±0.0003 [0.0025] | 0.0105±0.0048 [0.0114] | **0.0024±0.0001 [0.0024]** | 16.7265±1.6979 [15.9606] | 27.0488±16.5569 [29.9536] | 2.3401±0.2471 [2.4297] | 0.0739±0.0028 [0.0729] | 0.0216±0.0060 [0.0244] |
| SD | 0.3 | 0.0330±0.0100 [0.0260] | 0.0030±0.0000 [0.0030] | 0.0121±0.0042 [0.0148] | **0.0023±0.0001 [0.0024]** | 15.6319±1.0320 [15.7017] | 29.2146±2.7422 [29.4453] | 2.8307±0.3306 [2.8192] | 0.0618±0.0032 [0.0628] | 0.0198±0.0042 [0.0188] |
| | 1 | 0.0353±0.0079 [0.0409] | 0.0030±0.0001 [0.0030] | 0.0079±0.0024 [0.0065] | **0.0024±0.0001 [0.0024]** | 18.2509±3.3257 [16.3508] | 24.0468±14.5401 [24.9797] | 2.8272±0.2508 [2.7961] | 0.0721±0.0011 [0.0726] | 0.0197±0.0056 [0.0174] |
| SNV | 1000 | 0.0757±0.0123 [0.0729] | 0.0032±0.0001 [0.0031] | 0.0181±0.0049 [0.0205] | **0.0026±0.0001 [0.0026]** | 52.3988±2.4351 [53.3981] | 65.8697±12.1981 [63.8317] | NA | 0.1428±0.0039 [0.1415] | 0.0389±0.0111 [0.0399] |
| | 5000 | 0.3781±0.1053 [0.4178] | 0.0146±0.0206 [0.0056] | 0.0753±0.0188 [0.0802] | 0.0051±0.0002 [0.0051] | NA | NA | NA | **0.0000±0.0000 [0.0000]** | 0.7057±0.0704 [0.7359] |
| | 10000 | 0.1944±0.4347 [0.0000] | 0.0077±0.0009 [0.0079] | 0.0875±0.0288 [0.0767] | 0.0079±0.0002 [0.0079] | NA | NA | NA | **0.0000±0.0000 [0.0000]** | 1.9527±0.2198 [1.9703] |

Table S3: CPU time (hours) per tool across experiments. Each cell reports mean±std [median] over 5 replicates.

| Parameter | Value | BnpC | SBMClone | SCClone | SCG | SCITE | SCsnvcna | SiCloneFit | SiFit | COMPASS |
|---|---|---|---|---|---|---|---|---|---|---|
| Cell | 100 | 0.0668±0.0055 [0.0650] | 0.0088±0.0005 [0.0086] | 0.0072±0.0012 [0.0072] | **0.0059±0.0001 [0.0058]** | 32.1634±0.7672 [32.1064] | 10.7701±3.0083 [9.1764] | 9.6831±0.9195 [9.5028] | 0.0829±0.0048 [0.0822] | 0.0638±0.0240 [0.0575] |
| | 200 | 0.0942±0.0278 [0.1042] | 0.0088±0.0002 [0.0089] | 0.0245±0.0040 [0.0242] | **0.0070±0.0011 [0.0064]** | 57.7067±1.9479 [58.0347] | 32.8648±4.9822 [32.0483] | 32.8219±2.6587 [34.4339] | 0.1490±0.0315 [0.1539] | 0.2559±0.0768 [0.2981] |
| Clone | 2 | 0.0522±0.0466 [0.0292] | 0.0084±0.0005 [0.0083] | **0.0012±0.0003 [0.0011]** | 0.0019±0.0008 [0.0017] | 24.7462±2.0640 [24.7789] | 7.3896±1.3407 [7.0036] | 1.9184±0.6447 [2.0669] | 0.0303±0.0056 [0.0306] | 0.0251±0.0051 [0.0283] |
| | 4 | 0.0333±0.0087 [0.0272] | 0.0091±0.0022 [0.0081] | **0.0012±0.0003 [0.0014]** | 0.0022±0.0007 [0.0025] | 19.1447±1.5970 [19.5992] | 10.9769±2.1279 [10.6397] | 2.9411±0.2951 [2.9131] | 0.0232±0.0037 [0.0228] | 0.0316±0.0112 [0.0278] |
| | 6 | 0.0425±0.0099 [0.0461] | 0.0081±0.0000 [0.0081] | **0.0012±0.0005 [0.0008]** | 0.0027±0.0022 [0.0017] | 15.8719±1.8768 [14.9842] | 7.0496±1.7456 [6.5758] | 2.6011±0.3831 [2.6506] | 0.0417±0.0030 [0.0417] | 0.0178±0.0040 [0.0161] |
| CNA | 500 | 0.0312±0.0096 [0.0253] | 0.0081±0.0002 [0.0081] | **0.0013±0.0003 [0.0014]** | 0.0017±0.0006 [0.0014] | 16.1955±0.8491 [16.5567] | 5.2288±1.5223 [4.2867] | 2.8814±0.3291 [2.8894] | 0.0319±0.0075 [0.0331] | 0.0279±0.0083 [0.0250] |
| FN | 0.1 | 0.0351±0.0100 [0.0369] | 0.0079±0.0002 [0.0078] | **0.0016±0.0005 [0.0017]** | 0.0023±0.0010 [0.0019] | 16.6014±0.6995 [16.7942] | 5.4783±1.0490 [5.1950] | 35.8152±73.8961 [2.8267] | 0.0410±0.0030 [0.0400] | 0.0229±0.0049 [0.0253] |
| | 0.3 | 0.0527±0.0198 [0.0469] | 0.0080±0.0001 [0.0081] | **0.0012±0.0004 [0.0011]** | 0.0019±0.0011 [0.0014] | 16.2581±0.3806 [16.2069] | 5.4408±0.9806 [5.2228] | 2.5396±0.3227 [2.3661] | 0.0342±0.0033 [0.0336] | 0.0257±0.0076 [0.0244] |
| FP | 1e-2 | 0.0442±0.0041 [0.0428] | 0.0080±0.0001 [0.0081] | **0.0014±0.0003 [0.0014]** | 0.0018±0.0002 [0.0017] | 15.5811±0.4866 [15.6764] | 4.7308±0.4086 [4.8586] | 0.3307±0.0852 [0.3492] | 0.0401±0.0021 [0.0392] | 0.0240±0.0034 [0.0236] |
| | 1e-4 | 0.0301±0.0083 [0.0275] | 0.0079±0.0002 [0.0081] | 0.0017±0.0004 [0.0017] | **0.0016±0.0002 [0.0017]** | 16.4317±0.9790 [16.6311] | 5.6036±0.8037 [5.5494] | 10.2572±0.4524 [10.2367] | 0.0354±0.0054 [0.0333] | 0.0217±0.0064 [0.0217] |
| | 1e-5 | 0.0406±0.0083 [0.0406] | 0.0080±0.0001 [0.0081] | **0.0015±0.0004 [0.0017]** | 0.0019±0.0002 [0.0019] | 18.6114±2.2307 [17.4989] | 10.2800±1.7409 [10.0006] | NA | 0.0404±0.0034 [0.0383] | 0.0312±0.0136 [0.0275] |
| Miss | 0.1 | 0.0319±0.0098 [0.0264] | 0.0081±0.0000 [0.0081] | **0.0012±0.0004 [0.0011]** | 0.0016±0.0002 [0.0017] | 16.3761±0.6637 [16.5108] | 10.6272±1.3439 [10.1769] | 3.0366±0.2346 [3.0367] | 0.0322±0.0032 [0.0333] | 0.0263±0.0063 [0.0281] |
| | 0.3 | 0.0386±0.0095 [0.0419] | 0.0080±0.0001 [0.0081] | **0.0014±0.0006 [0.0017]** | 0.0019±0.0002 [0.0019] | 16.8071±1.7008 [16.0439] | 6.4632±1.6729 [6.2872] | 2.3418±0.2473 [2.4308] | 0.0402±0.0015 [0.0397] | 0.0244±0.0069 [0.0278] |
| SD | 0.3 | 0.0328±0.0096 [0.0281] | 0.0079±0.0002 [0.0081] | **0.0016±0.0004 [0.0017]** | 0.0017±0.0001 [0.0017] | 15.7093±1.0387 [15.7817] | 6.2481±0.8078 [6.3189] | 2.8368±0.3318 [2.8244] | 0.0353±0.0023 [0.0356] | 0.0231±0.0045 [0.0217] |
| | 1 | 0.0349±0.0079 [0.0406] | 0.0081±0.0000 [0.0081] | **0.0011±0.0005 [0.0008]** | 0.0018±0.0002 [0.0019] | 18.3733±3.3965 [16.4322] | 6.8159±1.6119 [6.0561] | 2.8303±0.2512 [2.7992] | 0.0412±0.0014 [0.0406] | 0.0221±0.0055 [0.0211] |
| SNV | 1000 | 0.0763±0.0122 [0.0750] | 0.0081±0.0000 [0.0081] | 0.0023±0.0006 [0.0025] | **0.0021±0.0002 [0.0019]** | 52.6396±2.4348 [53.6628] | 13.6148±2.4172 [13.2375] | NA | 0.0805±0.0040 [0.0792] | 0.0421±0.0121 [0.0469] |
| | 5000 | 0.3763±0.1059 [0.4156] | 0.0099±0.0009 [0.0103] | 0.0081±0.0019 [0.0086] | **0.0051±0.0014 [0.0047]** | NA | NA | NA | 0.4937±0.0228 [0.4876] | 0.7118±0.0700 [0.7414] |
| | 10000 | 1.1146±0.1243 [1.0628] | 0.0126±0.0009 [0.0128] | 0.0097±0.0031 [0.0081] | **0.0071±0.0002 [0.0069]** | NA | NA | NA | 1.1467±0.0698 [1.1183] | 1.9640±0.2207 [1.9828] |

Table S4: Running time (hours) per tool across experiments. Each cell reports mean±std [median] over 5 replicates.

| Parameter | Value | BnpC | SBMClone | SCClone | SCG | SCsnvcna | SiFit | COMPASS |
|---|---|---|---|---|---|---|---|---|
| Cell | 500 | 2493.50±237.04 [2647.13] | 243.72±0.17 [243.73] | 141.50±39.45 [152.91] | **83.09±0.73 [82.95]** | 245.98±40.07 [267.30] | 1989.73±44.52 [1974.21] | 198.09±10.70 [200.35] |
| | 750 | 3528.52±189.78 [3553.59] | 111.80±154.18 [0.85] | 317.13±37.19 [327.04] | **17.01±35.88 [0.95]** | 268.76±24.78 [272.73] | 1649.49±281.13 [1570.36] | 264.86±29.73 [278.42] |
| | 1000 | 4691.50±218.45 [4649.57] | 259.01±34.55 [243.62] | 371.63±193.64 [416.40] | **167.97±30.61 [154.96]** | 256.11±42.36 [249.98] | 1734.47±169.67 [1685.29] | 288.47±6.31 [286.60] |
| Clone | 2 | 4754.24±25.53 [4763.46] | **0.85±0.18 [0.91]** | 55.91±11.84 [57.98] | 16.88±24.76 [0.89] | 227.93±10.38 [228.82] | 1616.18±58.13 [1635.20] | 311.35±26.96 [320.82] |
| | 4 | 4679.68±98.77 [4714.38] | **0.78±0.18 [0.73]** | 344.05±250.43 [433.12] | 0.86±0.25 [0.94] | 225.52±7.33 [225.37] | 1624.95±48.80 [1624.12] | 238.04±25.72 [234.50] |
| | 6 | 4725.85±205.28 [4729.93] | **0.60±0.07 [0.59]** | 551.06±126.90 [594.93] | 14.47±30.37 [0.97] | 232.60±1.99 [233.02] | 1640.52±99.68 [1602.11] | 239.54±7.51 [241.70] |
| CNA | 100 | 4694.60±166.94 [4702.39] | **0.81±0.20 [0.80]** | 226.57±189.99 [199.44] | 77.34±47.58 [81.43] | 221.31±4.31 [220.78] | 1698.74±79.33 [1723.76] | 211.27±4.76 [208.44] |
| | 200 | 4832.50±67.09 [4841.43] | **0.72±0.15 [0.67]** | 331.24±255.60 [255.43] | 15.76±33.04 [1.02] | 265.40±42.99 [294.79] | 1595.96±54.49 [1576.48] | 215.61±3.09 [215.20] |
| | 300 | 4624.72±163.57 [4640.14] | **0.75±0.36 [0.76]** | 439.81±199.90 [562.20] | 58.25±32.12 [72.61] | 254.86±38.79 [229.27] | 1706.96±68.21 [1706.08] | 242.32±26.89 [254.90] |
| FN | 0.5 | 4541.65±186.66 [4575.87] | **0.71±0.18 [0.66]** | 101.81±35.56 [87.70] | 23.82±50.29 [1.09] | 259.75±40.01 [237.57] | 1234.01±691.64 [1504.18] | 232.50±16.03 [233.97] |
| | 0.6 | 4668.50±119.39 [4744.41] | **0.78±0.13 [0.79]** | 276.63±166.87 [238.82] | 29.71±39.28 [1.14] | 289.61±4.44 [288.29] | 1677.36±45.42 [1683.57] | 238.40±31.25 [259.13] |
| | 0.7 | 3813.53±2132.11 [4803.05] | **0.76±0.26 [0.62]** | 523.53±83.33 [563.68] | 66.96±39.80 [72.57] | 272.32±28.11 [287.46] | 1600.22±39.60 [1618.98] | 229.34±56.98 [204.19] |
| FP | 1e-4 | 4758.11±120.65 [4711.92] | **0.82±0.38 [0.84]** | 357.77±238.20 [335.89] | 137.95±22.37 [152.51] | 300.01±5.71 [298.53] | 1667.11±129.62 [1622.00] | 249.19±14.82 [254.26] |
| | 1e-5 | 4524.18±252.65 [4572.30] | **0.56±0.15 [0.55]** | 315.40±148.71 [334.74] | 150.43±57.03 [152.86] | 283.56±32.89 [296.05] | 1630.52±97.60 [1613.60] | 247.05±23.32 [257.06] |
| | 1e-6 | 4635.48±124.79 [4583.52] | **42.38±56.84 [0.95]** | 398.07±212.20 [499.89] | 62.13±62.04 [72.94] | 281.25±31.77 [297.62] | 1658.22±79.59 [1651.93] | 215.34±15.80 [205.74] |
| Miss | 0.75 | 632.92±113.66 [646.95] | 71.81±18.49 [63.41] | 60.59±15.70 [63.18] | **19.14±36.29 [4.21]** | 278.46±24.96 [270.36] | 1562.23±101.87 [1525.13] | 258.41±34.03 [275.32] |
| | 0.85 | 1333.26±344.47 [1411.36] | 75.56±135.37 [1.22] | 63.24±13.86 [61.71] | **33.09±42.65 [3.94]** | 246.06±27.43 [234.48] | 1708.57±54.02 [1735.38] | 234.04±21.07 [228.89] |
| | 0.95 | 4640.35±168.53 [4698.21] | **63.41±139.78 [0.91]** | 338.70±244.29 [249.90] | 84.65±69.13 [75.41] | 292.54±11.68 [297.67] | 1621.16±78.12 [1585.60] | 203.40±1.25 [203.64] |
| SD | 0.3 | 4650.16±138.45 [4655.01] | **1.07±0.35 [1.11]** | 323.21±186.78 [261.55] | 90.53±58.00 [113.11] | 301.60±3.90 [299.45] | 1655.15±42.14 [1643.64] | 215.58±25.97 [204.55] |
| | 1.0 | 4704.96±169.71 [4711.98] | **0.89±0.22 [0.88]** | 399.99±180.43 [352.35] | 80.88±18.39 [72.67] | 296.54±3.05 [298.21] | 1602.90±50.11 [1617.65] | 205.68±1.80 [204.81] |
| SNV | 50 | 1662.46±182.54 [1657.52] | **0.85±0.62 [0.79]** | 440.92±115.68 [511.27] | 33.23±43.94 [1.38] | 281.49±8.68 [282.03] | 1757.16±47.57 [1738.15] | 172.54±31.44 [190.21] |
| | 150 | 4458.11±201.30 [4532.01] | **0.79±0.28 [0.71]** | 340.62±213.26 [343.89] | 84.88±27.24 [72.80] | 286.07±37.51 [300.62] | 1676.38±107.03 [1745.16] | 238.16±46.57 [208.44] |
| | 300 | 7276.04±4064.61 [9089.07] | **0.87±0.20 [0.84]** | 187.60±257.60 [73.11] | 81.74±83.69 [72.86] | 324.89±11.45 [329.27] | 2197.71±12.63 [2194.38] | 219.55±3.04 [219.66] |

Table S5: Peak memory usage (MB) per tool across experiments. Each cell reports mean±std [median] over 5 replicates.

| Parameter | Value | BnpC | SBMClone | SCClone | SCG | SCsnvcna | SiFit | COMPASS |
|---|---|---|---|---|---|---|---|---|
| Cell | 500 | 1.6836±0.0769 [1.6517] | **0.0046±0.0012 [0.0047]** | 0.3819±0.1459 [0.4278] | 0.0059±0.0002 [0.0058] | 22.2755±5.9498 [21.2167] | 0.1360±0.0022 [0.1367] | 0.2209±0.0533 [0.2133] |
| | 750 | 2.7398±0.0486 [2.7336] | **0.0022±0.0013 [0.0017]** | 1.4487±0.3509 [1.5572] | 0.0056±0.0013 [0.0064] | 41.9529±5.6129 [38.7214] | 0.2461±0.0231 [0.2394] | 0.3218±0.0671 [0.3025] |
| | 1000 | 4.0506±0.0286 [4.0392] | **0.0047±0.0005 [0.0044]** | 1.8835±1.5274 [1.6356] | 0.0112±0.0012 [0.0108] | 59.0520±5.3060 [58.5986] | 0.3113±0.0262 [0.3192] | 0.5554±0.1192 [0.5542] |
| Clone | 2 | 4.0566±0.0621 [4.0419] | **0.0016±0.0001 [0.0017]** | 0.0575±0.0037 [0.0583] | **0.0016±0.0006 [0.0011]** | 66.1945±21.5596 [60.7039] | 0.3986±0.0066 [0.4008] | 0.3523±0.0851 [0.3817] |
| | 4 | 4.0552±0.0553 [4.0297] | **0.0014±0.0001 [0.0014]** | 2.5162±1.3284 [2.7289] | 0.0021±0.0010 [0.0014] | 56.1930±4.7062 [58.2894] | 0.4003±0.0571 [0.3950] | 0.3033±0.0706 [0.3019] |
| | 6 | 4.0055±0.0410 [3.9858] | **0.0013±0.0002 [0.0014]** | 3.2676±1.1196 [3.6544] | 0.0036±0.0032 [0.0017] | 42.4499±6.2349 [44.8919] | 0.3939±0.0129 [0.3931] | 0.3987±0.1207 [0.4350] |
| CNA | 100 | 4.0897±0.0902 [4.0672] | **0.0014±0.0001 [0.0014]** | 0.9421±1.5352 [0.3744] | 0.0097±0.0039 [0.0111] | 51.4313±6.6657 [54.6894] | 0.3144±0.0236 [0.3239] | 0.3579±0.0376 [0.3564] |
| | 200 | 4.0651±0.0426 [4.0594] | **0.0014±0.0000 [0.0014]** | 1.7429±1.8321 [0.7475] | 0.0082±0.0008 [0.0086] | 55.1966±7.3363 [57.0611] | 0.3836±0.0391 [0.3933] | 0.3359±0.0456 [0.3450] |
| | 300 | 4.0499±0.0957 [4.0217] | **0.0016±0.0002 [0.0014]** | 2.4314±1.7413 [3.6925] | 0.0117±0.0029 [0.0122] | 71.5423±10.1545 [66.8406] | 0.3371±0.0466 [0.3175] | 0.4761±0.1264 [0.5239] |
| FN | 0.5 | 4.0816±0.0598 [4.0986] | **0.0014±0.0000 [0.0014]** | 0.1488±0.0719 [0.1117] | 0.0086±0.0012 [0.0086] | 58.4183±22.5150 [52.5131] | 0.3153±0.0028 [0.3167] | 0.3098±0.0941 [0.3072] |
| | 0.6 | 4.0568±0.1289 [3.9936] | **0.0015±0.0002 [0.0014]** | 1.1587±1.4637 [0.5850] | 0.0093±0.0044 [0.0089] | 54.2945±10.1047 [54.4903] | 0.3256±0.0076 [0.3236] | 0.5168±0.2387 [0.6219] |
| | 0.7 | 4.0677±0.0738 [4.0667] | **0.0014±0.0002 [0.0014]** | 3.0341±1.0501 [3.6614] | 0.0089±0.0011 [0.0094] | 62.8138±12.9437 [64.3239] | 0.3357±0.0332 [0.3228] | 0.3243±0.0763 [0.3200] |
| FP | 1e-4 | 4.0487±0.0854 [4.0647] | **0.0014±0.0000 [0.0014]** | 1.8767±1.6992 [1.3714] | 0.0116±0.0014 [0.0122] | 66.8600±6.1230 [66.2733] | 0.3225±0.0336 [0.3167] | 0.4729±0.1634 [0.5525] |
| | 1e-5 | 4.1175±0.1192 [4.0903] | **0.0014±0.0001 [0.0014]** | 1.3634±0.8493 [1.6989] | 0.0120±0.0023 [0.0136] | 62.9398±7.9302 [57.7706] | 0.3598±0.0576 [0.3239] | 0.3628±0.1408 [0.3483] |
| | 1e-6 | 4.0912±0.1020 [4.1036] | **0.0026±0.0014 [0.0017]** | 2.3142±1.7535 [3.4119] | 0.0097±0.0035 [0.0097] | 63.9364±20.8021 [58.7581] | 0.3404±0.0348 [0.3244] | 0.2734±0.0550 [0.2742] |
| Miss | 0.75 | 0.3288±0.0266 [0.3358] | **0.0047±0.0001 [0.0047]** | 0.1087±0.0424 [0.0964] | 0.0068±0.0008 [0.0072] | 67.2907±16.2409 [67.4947] | 0.4233±0.0346 [0.4261] | 0.6370±0.1945 [0.6458] |
| | 0.85 | 1.0596±0.2242 [1.0569] | **0.0029±0.0017 [0.0017]** | 0.0692±0.0117 [0.0719] | 0.0071±0.0019 [0.0067] | 46.6017±14.6579 [42.1703] | 0.3224±0.0094 [0.3222] | 0.5923±0.1386 [0.6136] |
| | 0.95 | 3.9972±0.0310 [3.9983] | **0.0015±0.0013 [0.0008]** | 1.7575±1.8052 [0.7194] | 0.0107±0.0021 [0.0106] | 61.2806±7.5542 [61.5414] | 0.3683±0.0472 [0.4011] | 0.3404±0.0724 [0.3253] |
| SD | 0.3 | 4.0516±0.0660 [4.0294] | **0.0010±0.0002 [0.0011]** | 1.5634±1.4555 [0.7172] | 0.0108±0.0009 [0.0111] | 58.0658±6.8091 [60.3842] | 0.3393±0.0508 [0.3186] | 0.3401±0.0704 [0.3575] |
| | 1.0 | 4.0698±0.0996 [4.0197] | **0.0009±0.0001 [0.0008]** | 1.9714±1.6348 [1.3425] | 0.0121±0.0031 [0.0117] | 57.8372±8.3619 [61.3206] | 0.3971±0.0073 [0.3989] | 0.2723±0.0450 [0.2708] |
| SNV | 50 | 2.6634±0.0213 [2.6631] | **0.0010±0.0002 [0.0011]** | 15.2441±31.7324 [1.2819] | 0.0057±0.0032 [0.0058] | 34.0229±6.5129 [31.3217] | 0.0948±0.0016 [0.0956] | 0.1843±0.0423 [0.1839] |
| | 150 | 3.9951±0.0289 [4.0106] | **0.0009±0.0001 [0.0008]** | 1.6183±1.3622 [1.6308] | 0.0112±0.0012 [0.0119] | 58.7918±5.2898 [59.9361] | 0.3176±0.0089 [0.3153] | 0.3565±0.1193 [0.3728] |
| | 300 | 7.8122±0.0581 [7.7975] | **0.0011±0.0002 [0.0011]** | 1.5700±3.2231 [0.1375] | 0.0102±0.0044 [0.0119] | 115.0686±29.3334 [101.3067] | 0.8889±0.1072 [0.9339] | 0.6857±0.1552 [0.7231] |

Table S6: Running time (hours) per tool across experiments. Each cell reports mean±std [median] over 5 replicates.

| Method | Planned | Attempted | Completed | Evaluable | Timeout | Other failures |
|---|---:|---:|---:|---:|---:|---:|
| **SNV-focused simulations** | | | | | | |
| SCG | 90 | 90 | 90 | 90 | 0 | 0 |
| BnpC | 90 | 90 | 89 | 89 | 0 | 1 |
| SCClone | 90 | 90 | 90 | 90 | 0 | 0 |
| SBMClone | 90 | 90 | 89 | 89 | 0 | 1 |
| SCITE | 90 | 90 | 80 | 80 | 10 | 0 |
| SiFit | 90 | 90 | 90 | 90 | 0 | 0 |
| SiCloneFit | 90 | 180 | 70 | 70 | 0 | 20 |
| COMPASS | 90 | 90 | 90 | 90 | 0 | 0 |
| SCsnvcna | 90 | 90 | 80 | 80 | 10 | 0 |
| **CNA-focused simulations** | | | | | | |
| SCG | 115 | 115 | 115 | 115 | 0 | 0 |
| BnpC | 115 | 115 | 115 | 115 | 0 | 0 |
| SCClone | 115 | 115 | 114 | 114 | 0 | 1 |
| SBMClone | 115 | 115 | 115 | 115 | 0 | 0 |
| SCITE | 115 | 115 | 115 | 115 | 0 | 0 |
| SiFit | 115 | 115 | 115 | 115 | 0 | 0 |
| SiCloneFit | 115 | 230 | 96 | 96 | 19 | 0 |
| COMPASS | 115 | 115 | 115 | 115 | 0 | 0 |
| SCsnvcna | 115 | 115 | 115 | 115 | 0 | 0 |

Table S7: **Run completion and output availability across simulation settings.** Planned and attempted indicate the numbers of scheduled and attempted runs, respectively. Completed indicates runs that terminated successfully, whereas evaluable indicates completed runs that produced valid results for all evaluation tasks associated with the method. Timeout indicates runs terminated upon reaching the runtime limit. Other failures include software errors, memory limitations, and other execution failures. Counts are aggregated across parameter settings and independent replicates within each simulation track.

#### References


[1] Rituparna Khan and Xian Mallory. “Assessing the performance of methods for cell clustering from single-cell DNA sequencing data”. In: *PLOS Computational Biology* 19.10 (2023), e1010480. DOI: 10.1371/journal.pcbi.1010480.

[2] Marco L Leung et al. “Single-cell DNA sequencing reveals a late-dissemination model in metastatic colorectal cancer”. In: *Genome Research* 27.8 (2017), pp. 1287–1299. DOI: 10.1101/gr.209973.116.

[3] Charles Gawad, Winston Koh, and Stephen R. Quake. “Dissecting the clonal origins of childhood acute lymphoblastic leukemia by single-cell genomics”. In: *Proceedings of the National Academy of Sciences* 111.50 (2014), pp. 17947–17952. DOI: 10.1073/pnas.1420822111.
